# Accessible and inaccessible routes to tipping evasion on dispersal networks

**DOI:** 10.64898/2026.12.10.772876

**Authors:** Zifeng Hu, Wei Gou, Junfeng Li, Wei Lin, Jiliang Hu

**Affiliations:** Tsinghua University, Beijing, 100084, China; Institute of Systems and Physical Biology, Shenzhen Bay Laboratory, Shenzhen, 518132, China; Shenzhen X-Institute, Tsinghua Shenzhen International Graduate School, Shenzhen, Guangdong, China; Complex Systems Research Center, Shanxi University, Taiyuan, 030006, China; Key Laboratory of Complex Systems and Data Science of Ministry of Education, Shanxi University, Taiyuan, 030006, China; Research Institute of Intelligent Complex Systems, Fudan University, Shanghai, 200433, China; School of Mathematical Sciences and Shanghai Center for Mathematical Sciences, Shanghai, 200433, China; Shanghai Artificial Intelligence Laboratory, Shanghai, 200232, China

## Abstract

Self-organized spatial patterns can sustain populations beyond the homogeneous collapse threshold, a phenomenon known as tipping evasion. Although tipping evasion has been studied in continuous space, how it operates on the heterogeneous dispersal networks of fragmented ecosystems and other complex systems remains unclear. Here we connect pattern formation, localized persistence and branch reorganization in reaction–diffusion networks of identical patches with a local tipping point. Approaching this tipping point triggers a pre-collapse Turing instability that organizes the network into patterned states. Beyond homogeneous collapse, diffusive exchange breaks spatial equivalence, giving identical patches distinct survival capacities and shifting the last surviving patch from hubs toward less-connected patches as dispersal increases. As dispersal varies, network topology reshapes intermediate equilibrium branches through branch reconnection. Under rising mortality, this reorganization can divert the system onto a less tolerant branch, leaving a more persistent patterned state stable yet inaccessible. Our dispersal–mortality phase diagram shows that the dispersal limit for Turing pattern onset can lie above or below that for persistence beyond the homogeneous tipping point, depending on network topology. Together, our results show how network topology and dispersal shape which patterned states allow the system to evade tipping and whether the most persistent patterned state is accessible, offering a framework for assessing resilience in networked reaction–diffusion systems.

---

Gradual environmental deterioration can drive ecosystems across tipping points into abrupt collapse^1,2^, yet spatial self-organization can sustain patterned activity beyond the homogeneous collapse threshold, a phenomenon known as tipping evasion^3^. In dryland vegetation and mussel beds, local facilitation coupled to longer-range resource depletion maintains self-organized patchiness^4–6^, and field observations link spatial organization to preserved multifunctionality along aridity gradients^7^. Many natural and experimental living systems, however, do not occupy continuous space; instead, discrete populations exchange individuals and resources across heterogeneous dispersal networks, from fragmented habitats to coupled microbial communities. Understanding collective survival on such networks requires resolving both where populations can persist past local collapse and whether spatial reorganization guides them there.

Even in continuous media, linear instability marks only pattern onset, whereas nonlinear stability governs which states persist as conditions worsen^8,9^. Coexisting patterned attractors make trajectories history-dependent^10^, allowing ecosystems to adjust through successive patch rearrangements^11^, while deeper into stress localized peaks occupy folded branches beyond linear onset^12,13^. Yet patterning does not invariably prevent collapse: branch instabilities and front motion can instead precipitate decline^14,15^. In homogeneous space, however, all locations are equivalent, so single-peak localized states share the same persistence limit regardless of where they form.

Discrete dispersal networks break this spatial equivalence and turn connectivity into a structural control on survival. Ecological theory links network connectivity to regional persistence^16–18^ and motivates scaling tipping-point theory to coupled networks^19–21^, where topology reshapes stability, collective resilience and dispersal-induced instabilities^22–24^. In parallel, network analogues of Turing pattern formation^25–27^ have revealed degree-localized instabilities, strong nonlinear restructuring, multistability and localized folded branches shaped by graph geometry and spectral gaps^28–32^. Unlike classical network Turing studies of systems around a persistent active state, however, tipping evasion operates with every patch near a local tipping point. Identical patches in unequal neighborhoods therefore experience different net diffusive fluxes near collapse and acquire distinct survival capacities.

Yet having distinct survival capacities does not determine which localized state a population reaches as conditions worsen, or whether patterning sustains it past local collapse at all. Here we trace tipping evasion on dispersal networks with symmetric per-link exchange from pattern onset to collapse. Using spectral analysis and a single-source transport theory, we predict when pre-collapse patterns emerge and how far each patch can persist, showing why stronger dispersal shifts survival advantage from hubs toward less-connected patches. Through nonlinear branch continuation, we find that network topology and dispersal rate reshape intermediate equilibrium branches via branch reconnection, diverting trajectories onto less tolerant routes while leaving more tolerant localized states stable yet inaccessible. Finally, at stronger dispersal, finite network connectivity separates the boundaries of pattern onset and postfold persistence, decoupling pattern formation from tipping evasion.

## Cooperative populations on dispersal networks

We consider a connected undirected network of *M* identical patches in which local cooperative growth couples a population *N*_*i*_ to a consumable resource *R*_*i*_. Across links of equal conductance (representing habitat corridors, transfer channels or shared interfaces), symmetric diffusive exchange is governed by the combinatorial Laplacian *L* = diag (*k*_*i*_) − *A*, where *A* is the adjacency matrix and *k*_*i*_ = ∑_*j*_*A*_*ij*_ is the degree of patch *i*. The coupled reaction–diffusion dynamics obey

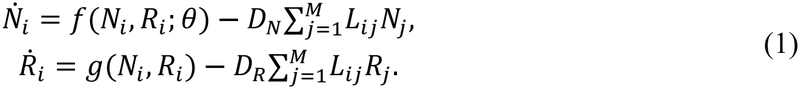

Here *f* (*N, R*; *θ*) = *P* (*N, R*) − *θN* and *g* (*N, R*) = *h* (*R*) − *P* (*N, R*) combine cooperative production *P*, net resource replenishment *h* and mortality *θ*, with *∂*_R_ *P* > 0 (resource-dependent growth) and *h*′ < 0 (resource self-damping) on living states, while *D*_*N*_ and *D*_R_ denote per-link dispersal rates. Under this per-link convention, total emigration from a patch scales with its degree, in contrast to degree-normalized dispersal where per-patch emigration is fixed (Methods and Discussion). Local facilitation produces self-activation and resource depletion provides inhibitory feedback, terminating the stable homogeneous branch at a simple saddle-node fold *θ*_*H*_ (Supplementary Information S1; representative ecological, chemical, epidemic and excitable kinetics are verified in Supplementary Table S1 and Supplementary Fig. S1). Because *L***1** = 0, diffusive coupling leaves the homogeneous tipping point *θ*_*H*_ unchanged across all network topologies.

For numerical investigations, we adopt the quadratic vegetation–water kinetics *P* (*N, R*) = *RN*^2^ and *h*(*R*) = *I* − *R* with resource supply *I* = 2 (Fig. 1a), a diffusive Klausmeier–Gray–Scott realization^4,33^ also shared by autocatalytic chemical reactions^34^. Density-enhanced per-capita growth captures ecological facilitation, as observed in cooperative yeast populations that collapse abruptly under stress^35^. Fixing *D*_R_ = 1 measures population dispersal relative to resource diffusion and places the homogeneous fold at *θ*_*H*_ = 1 (*N* = *R* = 1), whereas all analytical derivations retain general *P, h, D*_*N*_ and *D*_R_.

**Figure 1.**
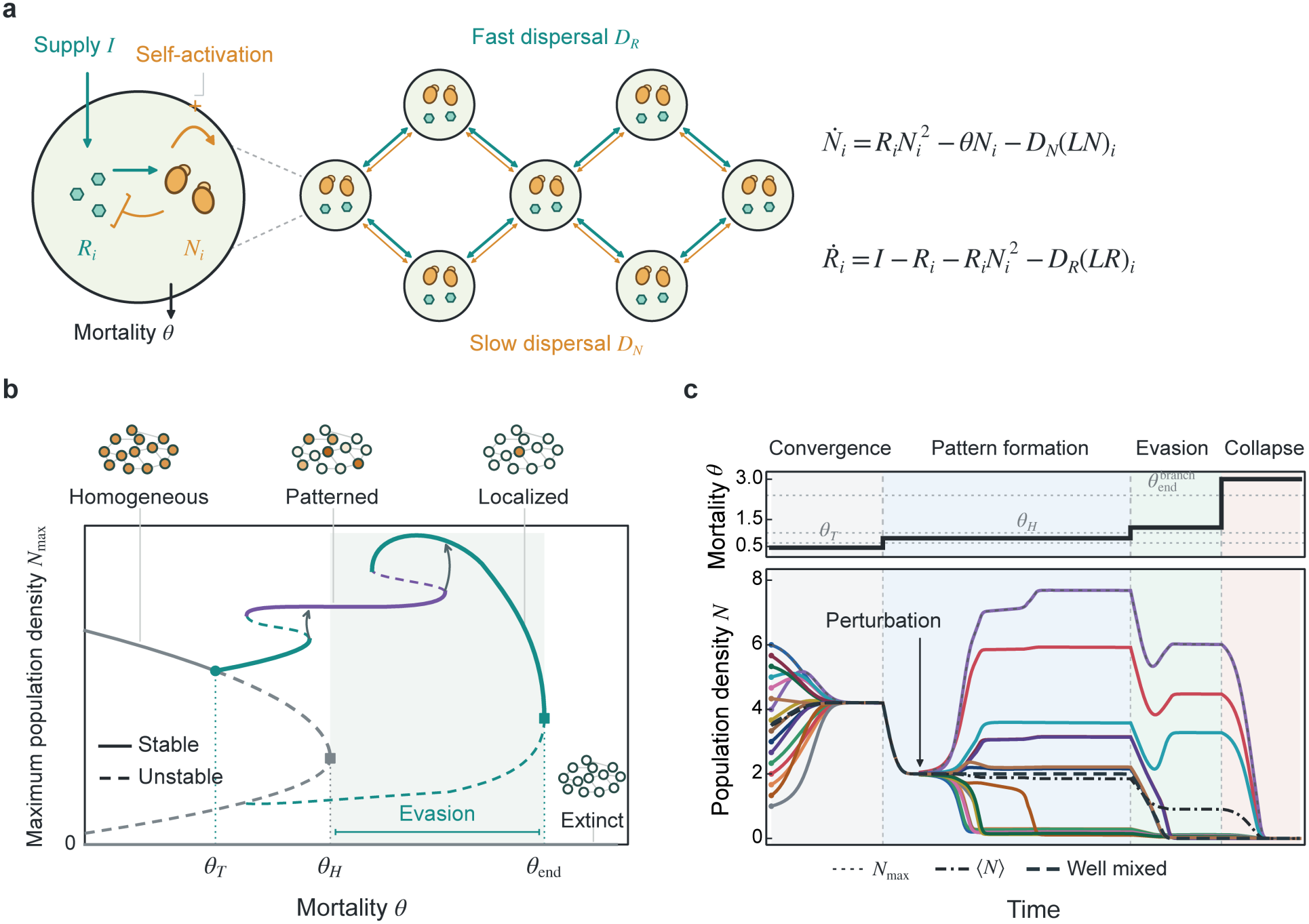
Spatial organization sustains populations beyond local collapse. **a**, Cooperative production couples population *N*_*i*_ to consumed resource *R*_*i*_, which disperses faster than the population. **b**, Schematic equilibrium branches of maximum population density; the patterned branch extends beyond the homogeneous fold *θ*_*H*_ (solid, stable; dashed, unstable; arrows, dynamical jumps). **c**, Driven trajectory across convergence, pattern formation, evasion and collapse on a 16-patch BA network (*D*_*N*_ = 0.01). Upper trace shows prescribed mortality; lower curves show patch populations alongside maximum density, mean density and the well-mixed reference. A single perturbation pulse on the second plateau triggers patterning. Time uses a piecewise logarithmic mapping; *θ*_*T*_ marks spatial onset, 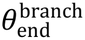 marks the continued patterned fold and *θ*_end_ marks the persistence limit in **b** (Supplementary Information S8).

Figure 1b,c illustrates the resulting tipping-evasion pathway as mortality rises. Before the homogeneous state reaches *θ*_*H*_, a spatial instability at *θ*_*T*_ < *θ*_*H*_ drives the network onto patterned equilibrium branches. High-density patches then sustain cooperative growth by drawing resources from sparsely populated surroundings, allowing the population to endure well beyond *θ*_*H*_. During gradual deterioration, the system tracks stable patterned segments and undergoes dynamical jumps at intermediate instabilities until its selected branch terminates at a fold 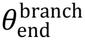, with *θ*_end_ marking the resulting persistence limit.

## Pre-collapse Turing instability on networks

Whereas classical network Turing instabilities require tuning the inhibitor-to-activator diffusion ratio in a locally monostable system^28^, spatial differentiation here is driven by environmental deterioration itself. Within the dispersal window of equation (2), as rising mortality pushes the homogeneous population toward its local fold, cooperative self-activation strengthens until a spatial eigenmode destabilizes prior to collapse. Forward trajectories across diverse topologies illustrate the resulting tipping-evasion window between pre-collapse onset (*θ*_*T*_, diamonds) and the persistence limit (*θ*_end_, open circles): this window varies widely across networks at weak dispersal (*D*_*N*_ = 0.01; Fig. 2a) but compresses sharply across all topologies at moderate dispersal (*D*_*N*_ = 0.1; Fig. 2b).

**Figure 2.**
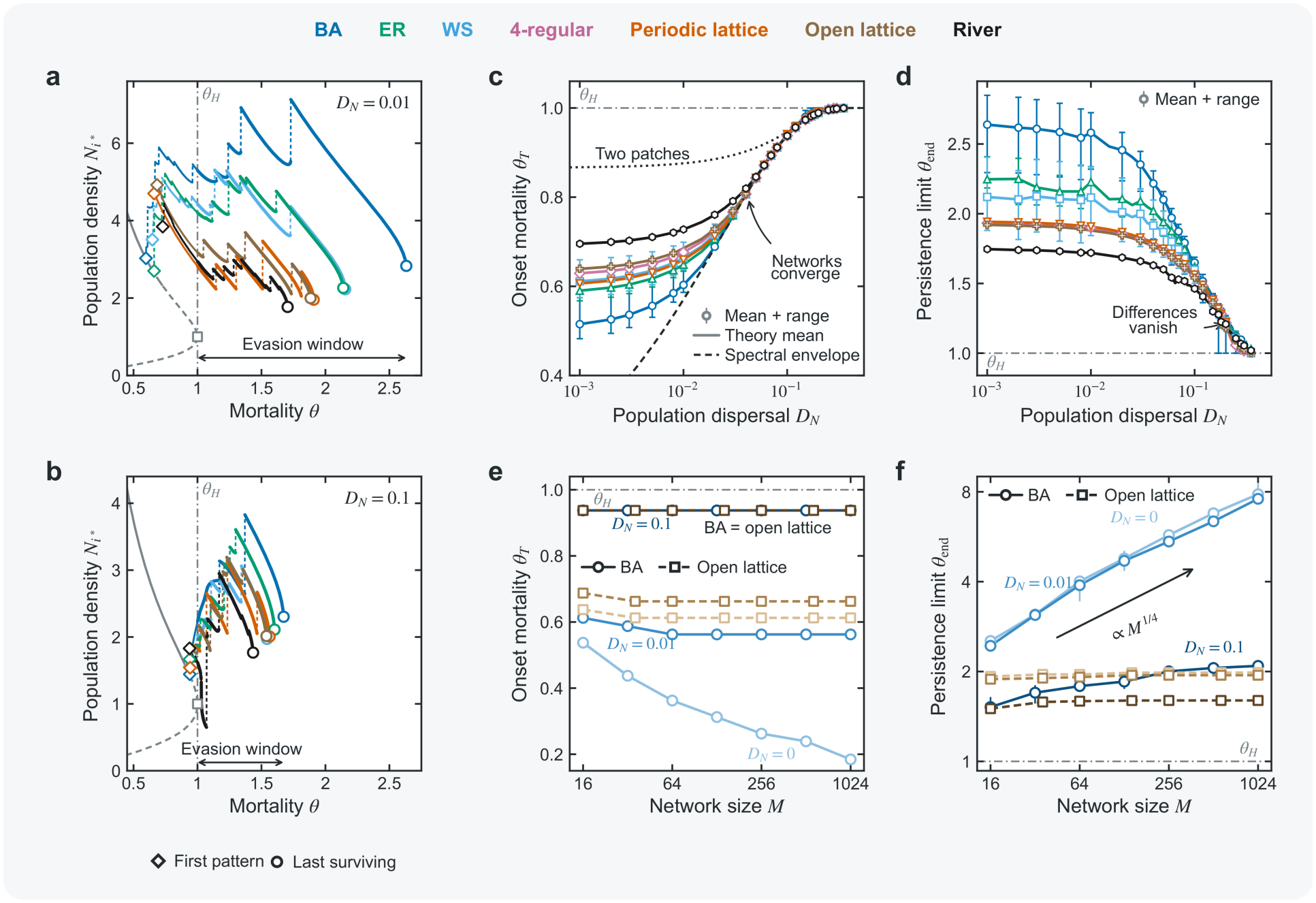
Graph spectra and dispersal organize the tipping-evasion window. **a**,**b**, Forward trajectories at *D*_*N*_ = 0.01 (**a**) and *D*_*N*_ = 0.1 (**b**). Each curve follows the patch *i*^∗^ with largest production at that history’s final stable pattern; diamonds mark first patterns, open circles mark last surviving states, dashed segments connect spatial jumps and gray curves show homogeneous equilibria (open square, fold *θ*_*H*_ = 1). **c**, First-pattern mortality versus dispersal across the 97-network ensemble (2,004 paired settings across 25 dispersal rates): symbols and bars show family means and graph ranges; solid colored curves show family-mean theory, while dashed and dotted black curves mark the spectral envelope and two-patch onset. **d**, Persistence limit at the same settings (each graph contributes its highest observed endpoint). **e**,**f**, Onset mortality (**e**) and persistence limit (**f**) versus network size *M* for growing BA scale-free and open-lattice graphs at *D*_*N*_ = 0,0.01,0.1 (light to dark); arrow in **f** marks quarter-power scaling. Abbreviations: BA, Barabási–Albert; ER, Erdős–Rényi; WS, Watts–Strogatz (Methods; Supplementary Information S8).

Expanding small perturbations around the homogeneous upper branch in orthonormal Laplacian eigenvectors, *Lϕ*^(*α*)^ = *λ*_*α*_*ϕ*^(*α*)^ ( 0 = *λ*_1_ < *λ*_2_ ≤ ⋯ ≤ *λ*_*M*_ ≡ *λ*_max_), decouples the linearized dynamics into independent modal Jacobians *J*_*λ*_ = *J*_0_ − *λ* diag(*D*_*N*_, *D*_R_) (Methods). Because diffusion keeps the modal trace negative, stationary differentiation begins when the modal determinant *Q*(*θ, λ*) = det *J*_*λ*_ first crosses zero for a discrete graph eigenvalue *λ*_*α*_ (defining its modal onset mortality *θ*_*T*_ (*λ*_*α*_; *D*_*N*_)), setting global pattern onset at *θ*_*T*_(*D*_*N*_) = min_*α*≥2_*θ*_*T*_(*λ* _*α*_; *D*_*N*_). At the local fold *θ*_*H*_ (denoted by subscript *H*), where det *J*_0_ = 0 with local self-activation (*∂*_*N*_*f*)_*H*_ > 0 and resource damping (*∂*_R_*g*)_*H*_ < 0, requiring *Q*(*θ*_*H*_, *λ*_2_) < 0 (Methods) renders the smallest nonzero mode *λ*_2_ strictly unstable whenever

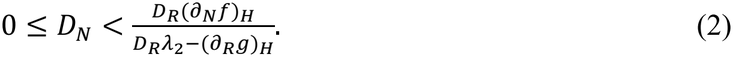

Within this dispersal window, gradual deterioration from a stable homogeneous state cannot reach local collapse uniformly (Supplementary Information S2). As *D*_*N*_ rises from zero, dispersal sweeps the first unstable mode continuously across the Laplacian spectrum, from *λ*_max_ at weak dispersal, through intermediate eigenvalues, down to *λ*_2_ at closure (Fig. 2c). At weak dispersal, *λ*_max_ (concentrated on hubs) governs onset, so topologies with different maximum eigenvalues separate widely across our 97-network ensemble (96 synthetic graphs across six families plus an empirical 52-reach dendritic river topology; Fig. 2c). Because *∂Q/ ∂D*_*N*_ = *λ*(*D*_R_*λ* − *∂*_R_*g*) > 0 raises *Q* toward stability at a rate scaling with *λ*^2^, stronger dispersal suppresses large-eigenvalue hub modes much faster than small-eigenvalue modes, so intermediate dispersal instead selects interior modes closest to the most unstable dispersion minimum, causing all network families to converge closely onto a common spectral envelope (Fig. 2c). Meanwhile, discrete asymmetric eigenmodes on heterogeneous networks make these pre-collapse pattern bifurcations distinct from the symmetric periodic onsets of continuous media or regular rings (Supplementary Information S2). Finally, the smallest nonzero eigenvalue *λ*_2_ sets the upper dispersal cutoff (*D*_*T*_ = 1*/*(2 + *λ*_2_) in the quadratic model for *D*_R_ = 1), so networks with stronger bottlenecks (smaller *λ*_2_) retain pre-collapse patterning to higher *D*_*N*_, while the finite spectral gap keeps the Turing–fold meeting nondegenerate, unlike continuous media^13^.

This spectral selection directly explains how network size *M* shifts pattern onset (Fig. 2e). At weak dispersal, onset tracks *λ*_max_ (bounded by *k*_max_ + 1 ≤ *λ*_max_ ≤ 2*k*_max_): because zero-dispersal onset scales as 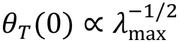 (Methods; Supplementary Information S2), on growing Barabási–Albert (BA) scale-free networks, expanding hubs (*k*_max_ ∝ *M*^½^) drive onset progressively earlier as *θ*_*T*_(0) ∝ *M*^−1*/*4^, whereas bounded-degree open lattices keep *λ*_max_ bounded and show minimal size dependence. At moderate dispersal (*D*_*N*_ = 0.1), once onset moves away from *λ*_max_ into the interior spectrum, this hub-driven size dependence disappears (Fig. 2e).

Once differentiated, populations across all network families survive well past *θ*_*H*_ = 1, mirroring the onset pattern at weak dispersal: hub-rich networks survive longest (Fig. 2d) and growing BA graphs achieve a quarter-power survival gain *θ*_end_ ∝ *M*^1*/*4^ at *D*_*N*_ = 0 (Fig. 2f). Yet moderate dispersal (*D*_*N*_ = 0.1) nearly erases both the separation across network families (Fig. 2d) and the size advantage of BA networks (Fig. 2f). Linear spectral modes explain when patterns start, but not why dispersal wipes out these hub and size gains at collapse; that depends on the nonlinear balance of localized surviving states.

### Localized folds and survival capacity

Predicting these persistence limits directly from the onset dynamics is difficult, because rising mortality drives cascades of bifurcations, abrupt jumps and multistable patterns across coupled patches. Yet each patch obeys local tipping kinetics with an alternative collapsed low state. As mortality rises past *θ*_*H*_, active patches typically drop sequentially into this low state until activity concentrates on a single surviving patch before final collapse (Supplementary Figs. S9 and S10). A network’s upper persistence limit is therefore largely determined by whichever patch can endure the highest mortality as a lone surviving source. To predict this limit directly from local kinetics and graph topology, we formulate an idealized single-source approximation in which production *q*_*i*_ = *P*(*N*_*i*_, *R*_*i*_) is confined to a single focal patch *c* (Methods; Supplementary Information S3–S4).

Around a lone surviving patch *c*, neighboring patches on the collapsed low state harbor emigrants below replacement, acting as demographic sinks^36^ while supplying unconsumed resources (Fig. 3a). From the perspective of patch *c*, diffusive exchange with this background is equivalent to net resource import paired with population export, effectively shifting its local tipping point relative to an isolated patch (Fig. 3a). Because the steady resource profile depends only on focal consumption and not on population dispersal, the critical per-capita production rate required at the fold of the focal balance stays fixed at its zero-dispersal value 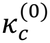 (Methods). Finite dispersal simply spreads the normalized population profile *z* across the network against diffusive loss *D*_*N*_*L*, turning the collapse threshold into an eigenproblem for a rank-one perturbation of the Laplacian (with unit vector *e*_*c*_ at patch *c*):

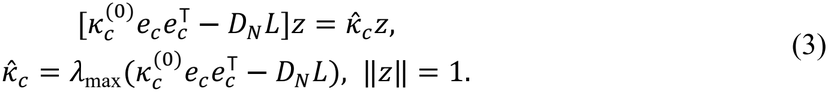

**Figure 3.**
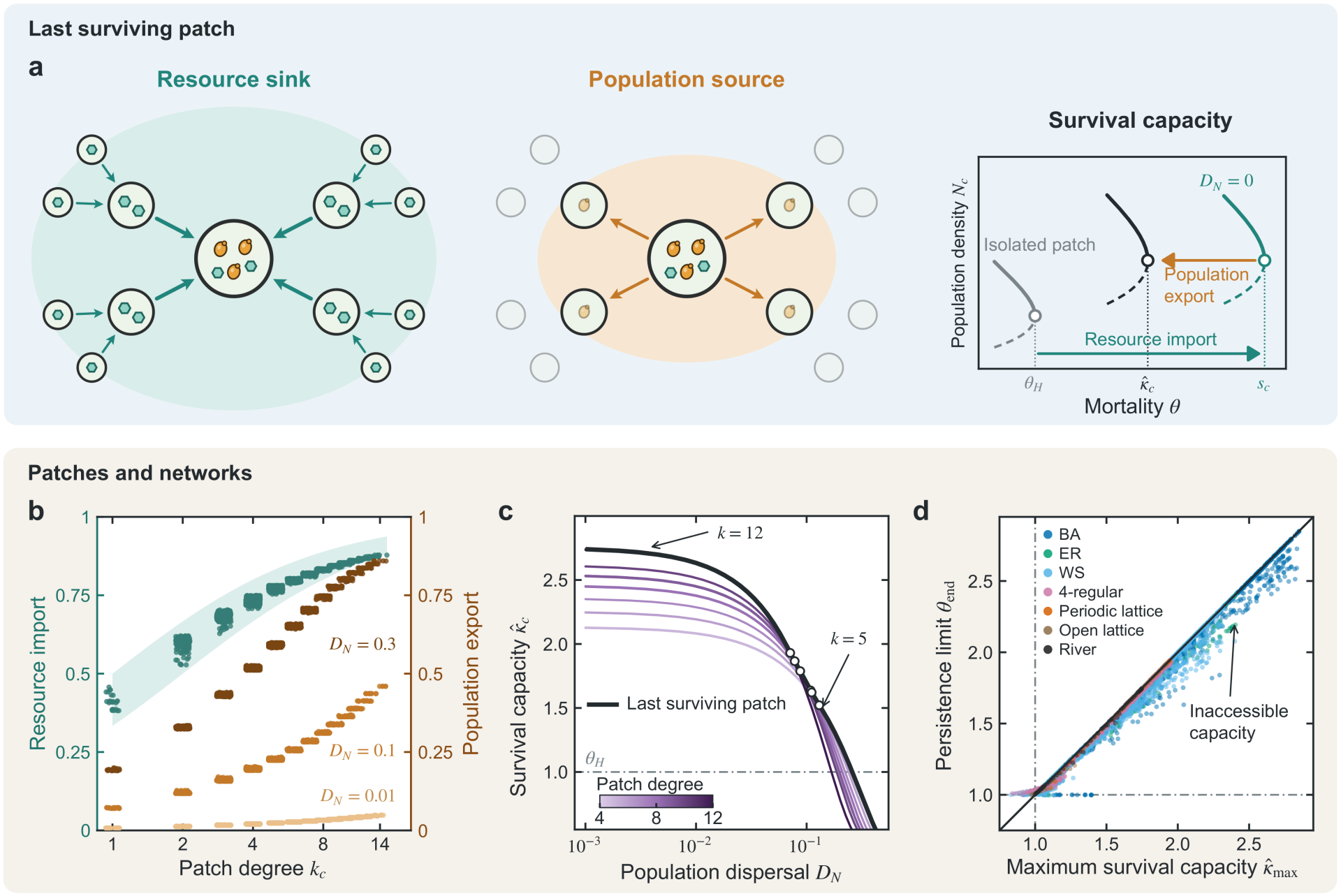
Survival capacity balances resource import and population export. **a**, The focal patch acts as a resource sink and a population source; resource import extends survival to the zero-dispersal fold and population export pulls it back, setting 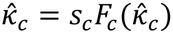. **b**, Resource import fraction *η*_R,*c*_ = 1 − *G*_*cc*_ and population export fraction *η*_*N,c*_ = 1 − *F*_*c*_ (evaluated at each patch’s predicted fold) versus degree across all patches of the 97-network ensemble; shading marks analytical degree bounds for resource import. **c**, Predicted survival capacities on the 16-patch, 65-link BA graph of Fig. 2a,b colored by degree; the thick black curve tracks 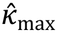, circles mark transitions in the highest-capacity patch and the dash-dot line marks *θ*_*H*_ = 1. **d**, Highest observed persistence limit versus 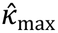 across all 4,075 paired settings (diagonal line denotes equality, 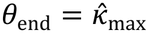; colors follow Fig. 2). Points well below equality mark inaccessible capacity (diverted trajectories or collapses at *θ*_*H*_).

Local kinetics enter solely through the zero-dispersal limit 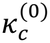, while graph transport governs how finite dispersal lowers the predicted survival capacity 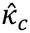 and broadens the surviving footprint *z* (Supplementary eq. S16).

In the quadratic model (*D*_R_ = 1), this effective fold shift separates cleanly into two dimensionless transport fractions: resource import *η*_R,*c*_ and population export *η*_*N,c*_ (Fig. 3a,b; Methods). Resource import lifts the zero-dispersal fold above the isolated-patch threshold to 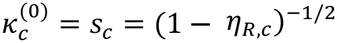, whereas population export pulls survival back down to 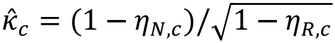. Figure 3b reveals this balance directly: both *η*_R,*c*_ and *η*_*N,c*_ increase systematically with patch degree *k*_*c*_, while population export climbs steeply with *D*_*N*_. Every additional link thus expands resource import while simultaneously increasing population export. Because both fractions are set by matrix-forest return kernels^37^ summing closed walks of all lengths, network position distinguishes even equal-degree patches on random regular graphs (Supplementary eq. S23).

Differentiating equation (3) gives 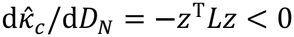, with an exact initial slope of −*k*_*c*_ at zero dispersal that matches the full nonlinear quadratic model. Hubs therefore hold the greatest zero-dispersal capacity (producing the *M*^1/4^ scaling in Fig. 2f), yet lose survival capacity fastest once individuals disperse. Finite dispersal consequently flattens differences between network families (Fig. 2d) and shifts the highest-capacity patch progressively toward lower degrees (Fig. 3c).

Across the 97-network ensemble, the maximum survival capacity 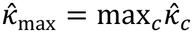 accurately captures the upper survival envelope along the identity line (Fig. 3d; Supplementary Fig. S8). The approximation is exact at *D*_*N*_ = 0 and remains well justified at small *D*_*N*_, where neglecting resource consumption by emigrants outside the focal patch introduces only a small second-order correction (Supplementary Fig. S2; Supplementary Information S4 and S9). Yet this single-source envelope does not guarantee that the patch persisting along an actual trajectory is the one predicted to endure longest in isolation: many histories fall well below 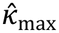 (inaccessible capacity in Fig. 3d), ending on less tolerant localized states or collapsing at *θ*_*H*_ when dispersal suppresses onset.

### Branch reconnection and inaccessible surviving states

To understand why populations under rising mortality frequently miss the maximum-capacity patch, we examine how network heterogeneity reshapes intermediate pattern transitions between onset and collapse. On a symmetric cycle, rising mortality drives stepwise symmetry-breaking transitions, yet all single-patch states are equivalent and share one persistence limit, so route choice does not alter single-patch persistence (Fig. 4a). On a heterogeneous star, by contrast, hub- and leaf-localized states have unequal persistence limits and intermediate patterns span markedly different stability intervals, so the realized tipping point depends on which pathway intermediate transitions select (Fig. 4b).

**Figure 4.**
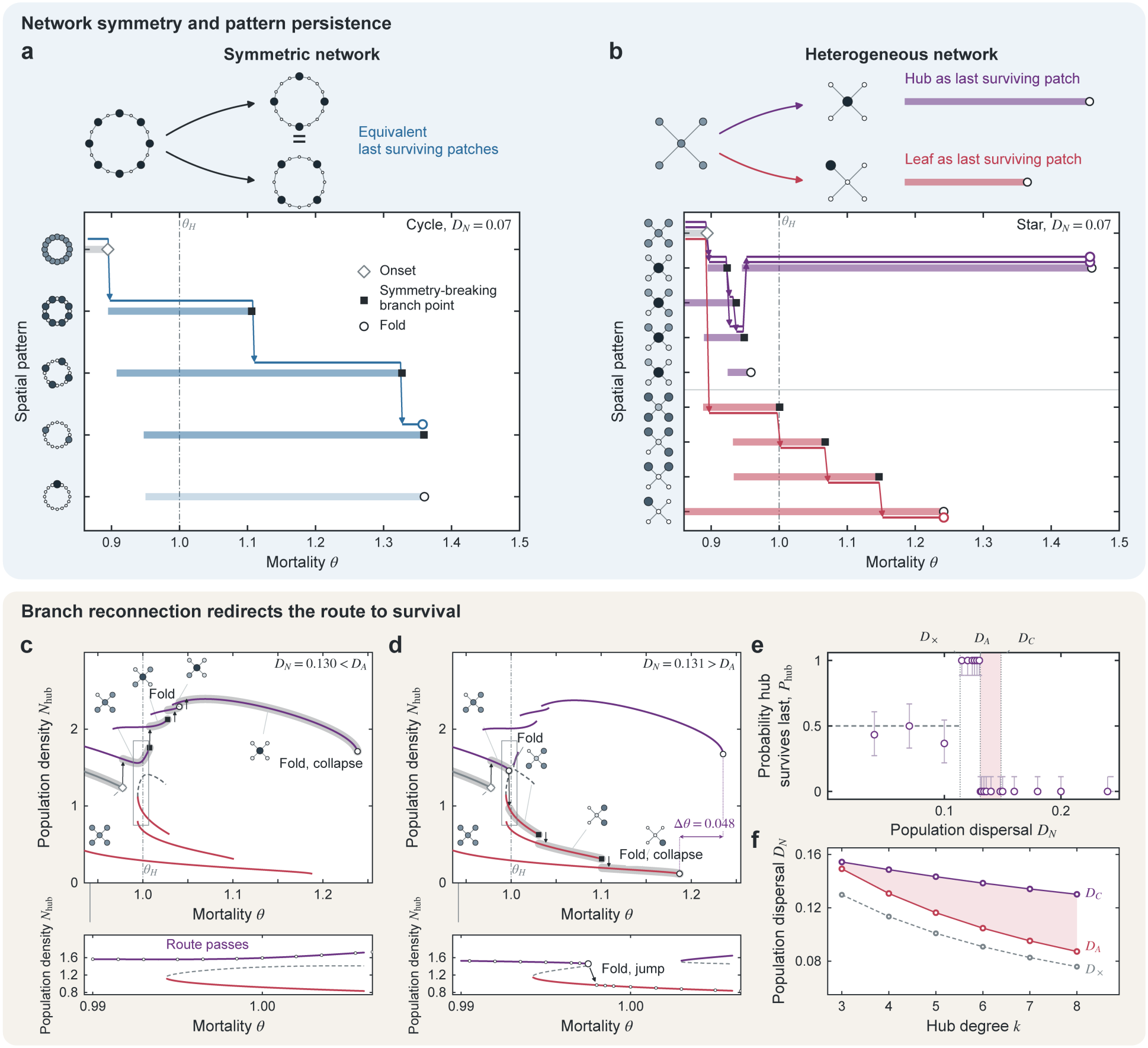
Intermediate branch reconnection redirects tipping-evasion paths. **a**,**b**, Equivalent surviving patches on a 16-patch cycle (**a**) versus distinct hub and leaf surviving patches on a five-patch star (**b**) at *D*_*N*_ = 0.07. Lower panels show stable intervals (thick bars) and forward paths (thin lines) across pattern types (circles, folds; squares, symmetry-breaking branch points; diamonds, onset). **c**,**d**, Five-patch star branches and forward histories at *D*_*N*_ = 0.130 (**c**) and 0.131 (**d**), bracketing the Morse reconnection *D*_*A*_. Solid purple and red curves show hub- and leaf-leading stable branches, gray dashed curves show unstable branches and thick gray bands trace forward histories; magnified insets resolve the local saddle reconnection. Crossing *D*_*A*_ drops the trajectory onto a leaf while the hub remains stable, cutting the realized postfold survival margin by ~22% (Δ*θ* = 0.048; horizontal bracket in **d**). **e**, Hub selection probability *P*_hub_ from 30 paired-seed histories at each of 20 dispersal rates (bars, 95% Wilson intervals; dashed line, 0.5 benchmark; pink shading, inaccessible-hub interval). **f**, Onset-mode switch *D*_×_, reconnection *D*_*A*_ and the hub–leaf persistence crossing *D*_*C*_ across stars of hub degree *k*, showing widening threshold separation (Supplementary Information S5 and S8).

Continuation and paired forward ensembles on a five-patch star reveal sharp transitions in route selection as dispersal increases (Fig. 4c–e). At weak dispersal (*D*_*N*_ < *D*_×_ ≃ 0.114), the subcritical hub–leaf mode destabilizes first, splitting random histories roughly evenly between hub and leaf routes (*P*_hub_ ≃ 0.5; Fig. 4e). Between *D*_×_ and *D*_*A*_ ≃ 0.131, leaf-difference modes destabilize first onto an intermediate three-high-leaf branch that passes cleanly above an unstable saddle and ascends to the hub-localized state, raising hub selection to *P*_hub_ = 1 (30/30 histories; Fig. 4c,e and lower inset). Yet raising dispersal by just 0.8% (from *D*_*N*_ = 0.130 to 0.131 across *D*_*A*_) severs this pathway: the intermediate branch folds and drops every history onto a leaf-localized state (*P*_hub_ = 0; Fig. 4d,e and lower inset). This jump cuts the realized postfold survival margin by ~22%, leaving a survival gap of Δ*θ* = 0.048 below the still-stable hub-localized branch directly above it (Fig. 4d).

This abrupt rerouting is driven by a reversal of local transport bias between competing patches of unequal degree. When two adjacent patches of different degrees compete against a lower-density, resource-rich exterior, comparing their dynamics reveals a net transport forcing proportional to their degree difference in which resource import and population export act with opposite signs (Methods; Supplementary Information S5). Weak dispersal favors the higher-degree patch through greater resource import, whereas stronger dispersal penalizes its excess population export and flips the local advantage toward its lower-degree neighbor.

Local cooperative bistability turns this smooth transport reversal into a discontinuous switch. Because the local fold barrier separates high- and low-density states, the hub- and leaf-localized survivors occupy disconnected branches separated by an unstable saddle, so the incoming intermediate branch cannot deform continuously from one endpoint to the other. Instead, two patterned branches collide at *D*_*A*_ and exchange partners across a structurally stable saddle, a codimension-one Morse organizer^38^, on the equilibrium surface (Methods; Supplementary Information S5), described locally by

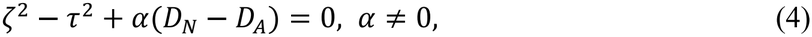

in rescaled state (*ζ*) and mortality (*τ*) coordinates, where the sign of *α* sets which side of *D*_*A*_ carries the fold gap. The hyperbolas in equation (4) directly capture the local geometry resolved in the lower insets of Fig. 4c,d: on the five-patch star (*k* = 4), where *α* > 0, crossing *D*_*A*_ opens a fold gap proportional to 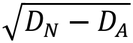, breaking the smooth route to the hub into a fold that drops trajectories onto a leaf while local bistability keeps the detached hub branch intact and stable above it. For higher star degrees *k* ≥ 7, diffusive resource buffering by *k* leaves reverses the quadratic hub curvature, flipping *α* < 0 and shifting the fold gap to *D*_*N*_ < *D*_*A*_, while crossing *D*_*A*_ still switches selection from hub to leaf (Supplementary Fig. S4a–c; Supplementary Information S5). On symmetric degree-regular graphs (Fig. 4a), this degree-driven bias vanishes and equivalent single-patch states share a single persistence limit (Supplementary Information S5). On heterogeneous stars, the same Morse organizer and abrupt *P*_hub_ drop persist across saturating ecological and two-field epidemic models, whereas controlled ablations removing emigration asymmetry, degree heterogeneity or the local fold barrier each eliminate stable hub-to-leaf rerouting (Supplementary Fig. S3).

This route switch occurs well before the single-patch endpoints exchange persistence limits. On the five-patch star, a lone leaf overtakes a lone hub in persistence limit only at *D*_*C*_ ≃ 0.149; across the pink-shaded inaccessible-hub interval *D*_*A*_ < *D*_*N*_ < *D*_*C*_ in Fig. 4e, every forward history terminates on a leaf even though the hub remains stable and more tolerant. The underlying asymmetry is physical: a lone surviving hub monopolizes resource import from all depleted leaves, whereas along the intermediate pattern active leaves simultaneously share that resource pool while competing directly with the hub, allowing the hub’s emigration penalty to tip the balance at lower dispersal.

Tracking the onset switch *D*_×_, reconnection *D*_*A*_ and the hub–leaf persistence crossing *D*_*C*_ across stars of hub degree *k* = 3 to 8 (and *k* = 15–100 in Supplementary Fig. S4d and Supplementary Information S5) indicates that this threshold separation is not fine-tuned on stars (Fig. 4f). On the intermediate pattern, hub–leaf transport coupling grows as *k* + 1, so *D*_×_(*k*) = *O*(*k*^−1^) and in numerical continuation the red reconnection curve *D*_*A*_(*k*) tracks it closely. By contrast, an isolated hub gains resource support only as 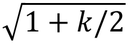 against linear emigration loss *kD*_*N*_, so the purple hub–leaf crossing *D*_*C*_(*k*) descends more slowly, approaching the large-degree asymptote *O*(*k*^−1/2^) (Supplementary Fig. S4d). The hierarchy *D*_×_ < *D*_*A*_ < *D*_*C*_ therefore widens steadily with hub degree: the pink-shaded inaccessible-hub wedge *D*_*C*_ − *D*_*A*_ grows from 0.005 at *k* = 3 to 0.043 at *k* = 8, and the bypassed fraction (*D*_*C*_ − *D*_*A*_)*/D*_*C*_ rises from 3% at *k* = 3 to 33% at *k* = 8 and ~50% at *k* = 15. Better-connected hubs thus gain a higher persistence limit that rising mortality increasingly fails to reach.

### Local competition and rerouting on a spatial network

Because stars possess exact leaf symmetry, we next tested whether degree-driven branch reconnection persists on an irregular spatial network: a 36-patch, 87-link random geometric graph (Fig. 5a). Mean population ⟨*N*⟩ and pattern amplitude *σ*_*N*_ track differentiation, pattern reorganization and postfold persistence, with higher dispersal steadily compressing the postfold survival window (Fig. 5b). Meanwhile, the last surviving patch still steps down monotonically from hubs (*k* = 10) to peripheral leaves (*k* = 1) as dispersal increases (Fig. 5c), showing that the transport-driven shift does not rely on star symmetry.

**Figure 5.**
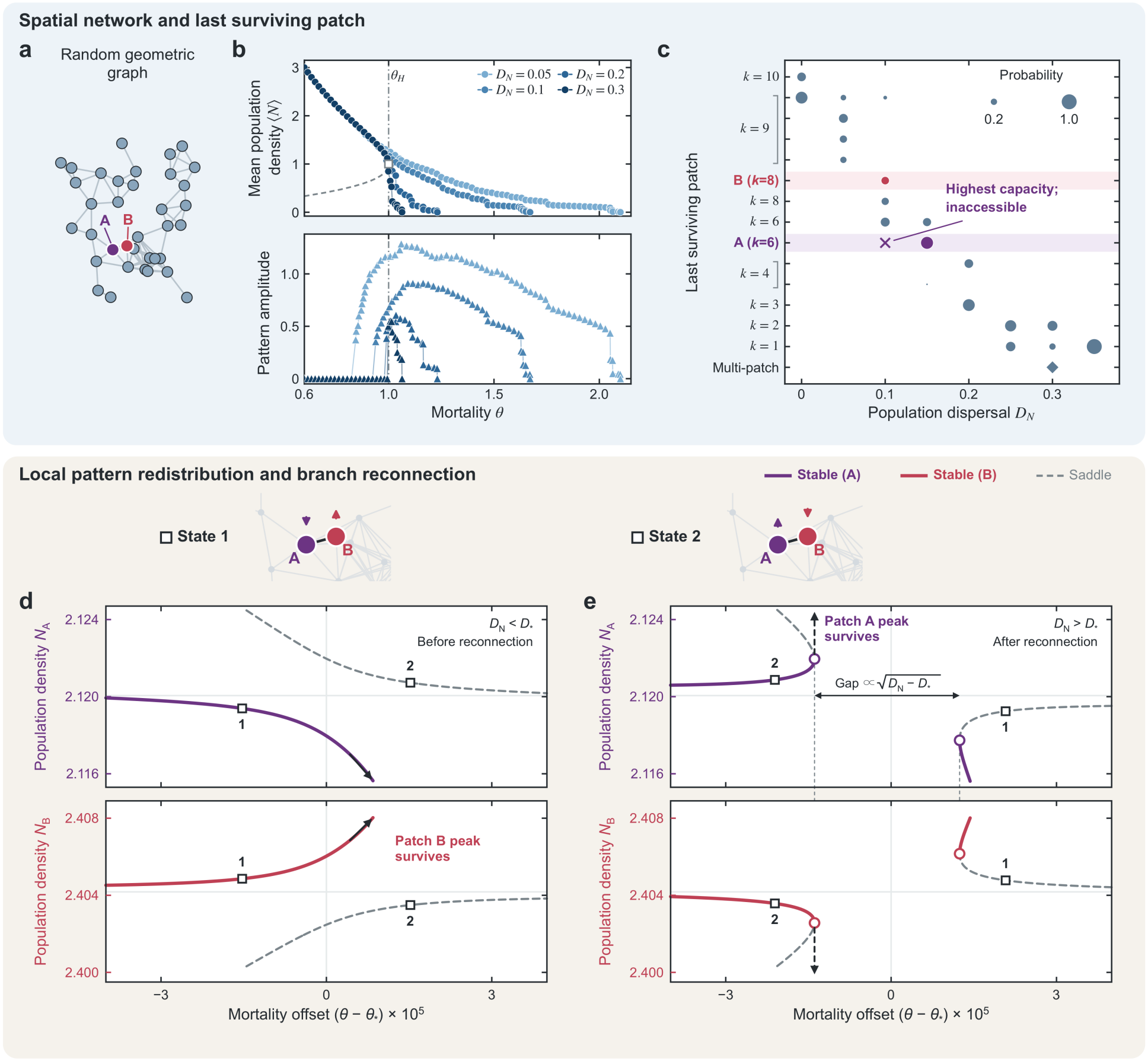
Pattern formation and local branch reconnection on a spatial network. **a**, The 36-patch, 87-link random geometric graph (patch A, purple, *k*_*A*_ = 6; patch B, red, *k*_*B*_ = 8). **b**, Ensemble mean population ⟨*N*⟩ and pattern amplitude (spatial standard deviation *σ*_*N*_) averaged over ten histories per dispersal rate (*ϵ* = 10^−5^; collapsed histories contribute zero); gray curves show homogeneous branches at *D*_*N*_ = 0.05 and square marks *θ*_*H*_ = 1. **c**, Terminal source patch ordered by degree *k* (50 pooled histories per *D*_*N*_ across five perturbation amplitudes; symbol area gives selection probability; diamonds mark multi-patch endpoints). Patch A holds the highest survival capacity at *D*_*N*_ = 0.10 yet is never selected (cross), before rising to 66% at *D*_*N*_ = 0.15. **d**,**e**, Full 72-variable equilibrium sections at *D*_*N*_ = *D*_∗_ − 10^−8^ (**d**) and *D*_∗_ + 10^−8^ (**e**) around the Morse organizer (Supplementary Information S6), plotting *N*_*A*_ (purple) and *N*_*B*_ (red) against mortality offset (solid, stable; gray dashed, saddles; circles, folds). Sketches for states 1 and 2 show population deviations highlighting patches A and B (95% of squared critical mode weight); arrows indicate post-transition directions and the horizontal arrow marks the 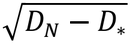 fold gap.

Even without global symmetry, the network’s most tolerant localized state can remain inaccessible under gradual deterioration, and here it is the lower-degree champion that is blocked. At *D*_*N*_ = 0.10, patch A (*k*_*A*_ = 6) holds both the highest survival capacity across all 36 patches and the largest persistence limit among continued single-patch branches, yet none of 50 forward histories reach it across four orders of magnitude in perturbation amplitude (purple cross in Fig. 5c; Supplementary Fig. S5a,b). Histories instead divert to competing neighbors such as its directly linked hub neighbor, patch B (*k*_*B*_ = 8), because the multi-patch branch carrying patch A folds before patch A’s single-patch state stabilizes. This bypass reflects active local competition rather than a fragile small-noise artifact: selectively removing population from a leading competitor before patch A is lost causally restores access to patch A and extends survival, whereas an equal-dose removal from a weakly competing control patch leaves the bypassed outcome unchanged (Supplementary Fig. S5c,d). Raising dispersal to *D*_*N*_ = 0.15 opens this route directly, and patch A captures 66% of histories (Fig. 5c).

Full 72-variable equilibrium continuation identifies the mechanism opening this pathway: even in a high-dimensional irregular network, global rerouting is governed by a strongly localized Morse reconnection near *D*_∗_ ≃ 0.111, whose critical mode concentrates 95% of its squared weight with opposite signs on the adjacent pair A and B (states 1 and 2 in Fig. 5d,e). Below *D*_∗_, the incoming branch continues smoothly to retain the higher-degree patch-B peak (Fig. 5d); above *D*_∗_, a 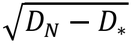 fold gap triggers a jump retaining the lower-degree patch-A peak instead (Fig. 5e). Just as on the star, raising dispersal across reconnection shifts the intermediate route from the higher-degree competitor to its lower-degree neighbor (from B to A). Taken together, the star and spatial network reveal a single rule: because reconnection always transfers control from higher to lower degree, the highest-persistence state becomes inaccessible on whichever side of reconnection disagrees with the static persistence ranking, whether reconnection occurs too early (blocking the hub for *D*_*N*_ > *D*_*A*_, Fig. 4e) or too late (blocking patch A for *D*_*N*_ < *D*_∗_, Fig. 5c; Supplementary Information S6).

### Decoupling of pattern formation and tipping evasion

Whether spatial pattern formation prevents tipping has been widely examined in continuous media; finite networks bring a distinct perspective to this question across the dispersal–mortality phase diagram (Fig. 6). Whereas unbounded continuous space admits arbitrarily long wavelengths, nonzero algebraic connectivity *λ*_2_ on a finite graph truncates linear Turing onset at *D*_*T*_, while nonlinear neighborhood transport sets a separate postfold persistence boundary *D*_*P*_. When *D*_*P*_ < *D*_*T*_, intermediate dispersal yields pattern formation without tipping evasion: the homogeneous state differentiates below *θ*_*H*_, yet the resulting patterns collapse before crossing *θ*_*H*_ (purple arrow in Fig. 6a; Supplementary Fig. S7a,b). Conversely, when *D*_*T*_ < *D*_*P*_, stable finite-amplitude postfold patterns still exist at dispersal rates above *D*_*T*_ (dashed curve in Fig. 6b; Supplementary Fig. S7c,d), yet without linear onset below *θ*_*H*_, rising mortality drives the homogeneous branch straight to collapse at *θ*_*H*_ (gray arrow).

**Figure 6.**
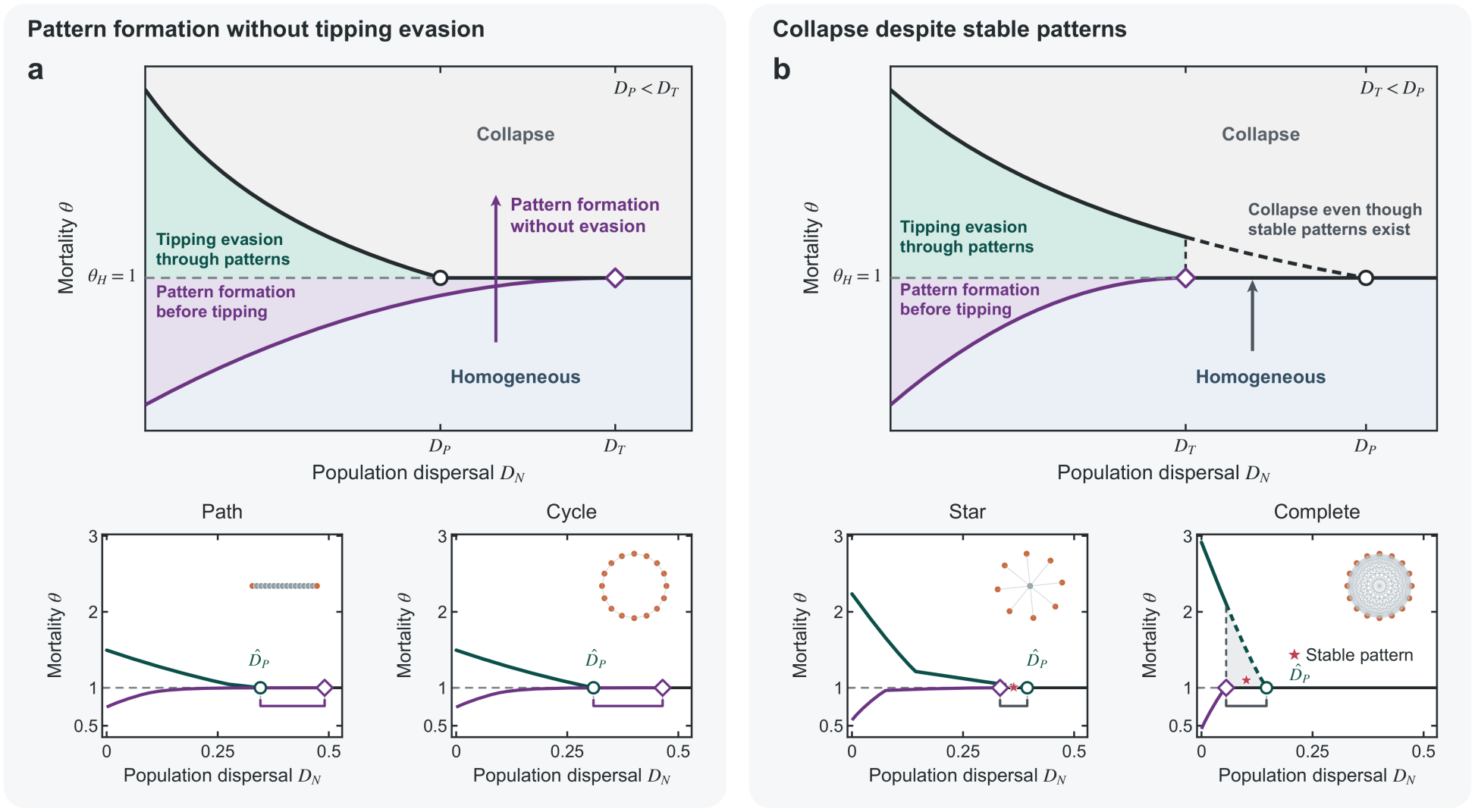
The dispersal–mortality phase diagram reveals a topology-dependent ordering of the thresholds for Turing onset and population persistence beyond the homogeneous tipping point. **a**,**b**, Schematic orderings of the linear Turing cutoff *D*_*T*_ (purple curve below *θ*_*H*_ = 1) and full-system postfold persistence boundary *D*_*P*_ (black curve). For *D*_*P*_ < *D*_*T*_ (**a**), intermediate dispersal yields pattern formation without tipping evasion; for *D*_*T*_ < *D*_*P*_ (**b**), stable finite-amplitude postfold patterns persist over [*D*_*T*_, *D*_*P*_] (dashed curve over light-gray collapse region) yet remain unreachable by gradual mortality increase from the homogeneous branch (vertical arrows). **Bottom**, Calculated examples for the 16-patch path, 16-patch cycle, 9-patch star and 16-patch complete graph (*D*_R_ = 1). Purple solid curves show exact Turing onset envelopes; dark-teal curves show maximum survival capacities 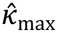 from equation (3) (dashed over [*D*_*T*_, 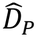] in the star and complete graphs). Dark-teal circles mark the single-source persistence cutoff 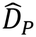 (estimating the full-system boundary *D*_*P*_) and diamonds mark *D*_*T*_ at *θ*_*H*_ = 1, brackets mark their separation, orange nodes indicate patches attaining 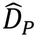 and red stars mark full-Jacobian-stable complete-system equilibria with *θ* > 1 and *D*_*N*_ > *D*_*T*_.

Network geometry determines which boundary closes first (Fig. 6, bottom). Although strong emigration at large *D*_*N*_ makes the single-source survival capacity 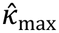 and its cutoff 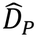approximate (dark-teal curves and circles; Methods), full-system calculations directly exhibit both regimes. On sparse, elongated paths and cycles, gradual deterioration yields pattern formation without tipping evasion: all continued patterned branches terminate below *θ*_*H*_ and multi-start searches find no postfold equilibria above *D*_*N*_ ≃ 0.365, consistent with *D*_*P*_ < *D*_*T*_ (Supplementary Fig. S6a; also at *D*_*N*_ = 0.4 on the geometric graph). By contrast, compact stars and complete graphs maintain full-Jacobian-stable postfold equilibria beyond *D*_*T*_, strictly establishing *D*_*T*_ < *D*_*P*_ (red stars; Supplementary Fig. S6c). Full-system bifurcation diagrams at representative edge dispersal rates for all four networks, together with the subcritical-onset analysis and multi-start exclusion checks, are detailed in Supplementary Fig. S7 and Supplementary Information S7. Neither spectral gap nor degree heterogeneity alone fixes this ordering: matched-*λ*_2_ open lattices and stars (Supplementary Fig. S6b), as well as regular cycles and complete graphs, fall on opposite sides. Still stronger dispersal eventually suppresses postfold survival altogether, echoing diffusion-driven pattern suppression in continuum models^39^ (Supplementary Fig. S6d; Supplementary Information S7).

## Discussion

In continuous media inspired by spatial ecosystems, a key feature of tipping evasion is the spontaneous formation of localized patterns that survive past the homogeneous collapse point. Our study of reaction–diffusion networks with a local tipping point reveals that, whereas pre-collapse Turing patterns still occur, the last surviving patterns and the paths leading to them are very different. On networks, identical patches in different neighborhoods have different survival capacities, and the last surviving patch shifts from hubs toward less-connected nodes as dispersal increases. As we have shown, this upper persistence limit across networks is well captured by a simple single-source approximation. However, the most tolerant surviving patch is not necessarily reached as patterns evolve and jump between branches. As dispersal changes, intermediate branches can reconnect so that rising mortality directs a declining population onto a weaker surviving state, leaving a stronger localized state stable yet inaccessible. At still stronger dispersal, the onset of pattern formation and survival past homogeneous collapse separate altogether.

These differences stem from how network topology interacts with dynamics near a local tipping point. In continuous media, isolated localized states are equivalent unless symmetry is broken by environmental heterogeneity^40^ or surface curvature^41^. On a network, degree heterogeneity breaks this equivalence even when all patches share identical local dynamics. Near the local fold, weak restoring forces leave uniform populations sensitive to diffusive flux imbalances across links, initiating differentiation before collapse. Postfold survival is therefore governed by a nonlinear balance between resource import and population export, distinguishing it from linear extinction-threshold theories such as metapopulation capacity^17^, near-threshold occupancy^42^ and epidemic localization^43^, and from classical network Turing patterns around a persistent active state^28^.

Network topology further organizes these regimes through the competition between resource diffusion and graph geometry. On small-diameter networks such as scale-free graphs, all patches fall within one shared resource pool, concentrating terminal survival onto a single patch. On large-diameter, spatially embedded networks such as regular lattices and random geometric graphs, graph distances exceed the resource screening length, allowing multiple decoupled peaks and local branch competition. Topology similarly orders linear pattern onset ( *D*_*T*_) relative to postfold persistence (*D*_*P*_): low-degree, large-diameter graphs yield *D*_*P*_ < *D*_*T*_, whereas hub-dominated or densely connected graphs maintain *D*_*T*_ < *D*_*P*_ even at matched algebraic connectivity.

These multistable routes also change how early-warning signals should be interpreted in patterned ecosystems. Critical slowing down and spatial pattern statistics are widely used to anticipate approaching collapse^44–46^. Along patterned branches on heterogeneous networks, however, critical slowing down before an intermediate fold signals a local pattern transition rather than total collapse, and the recovery rate increases again once vulnerable patches drop out onto a new surviving branch. In patterned ecosystems such as mussel beds^47^ or grazed landscapes^48^, passive observations therefore benefit from active perturbations. Temporarily suppressing a competing neighbor or modifying key links can test branch accessibility and restore access to bypassed states.

Because these behaviors require only a local fold coupled to a fast-diffusing resource or inhibitor, analogous postfold survival and branch rerouting arise across saturating ecological, autocatalytic chemical, excitable and saturated-treatment epidemic networks. Survival rankings, however, depend on transport rules. Normalizing total emigration per patch removes the hub penalty and hub-to-leaf rerouting, whereas directed flows such as river networks break exchange symmetry. Extending tipping evasion beyond static networks and quasistatic driving opens two important directions. First, time-varying topologies driven by habitat loss, link removal or adaptive rewiring can shift survival capacities and branch connectivity dynamically. Second, rapid environmental change and sustained demographic noise introduce competing timescales that, near narrow 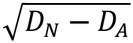 reconnection gaps, may trigger rate-induced transitions or push diverted populations onto bypassed branches.

Quantitative microbial metapopulations offer a direct platform for experimental tests. In sucrose-cooperative yeast coupled by microplate transfers^35,46^ or microfluidics, soluble resource exchange is faster than cell dispersal, so increasing transfer rates across engineered topologies should shift survival away from hubs and reveal bypassed states.

## Methods

### Model formulation and network ensembles

Numerical results in the main figures use the quadratic cooperative realization *P*(*N, R*) = *RN*^2^, *h*(*R*) = 2 − *R* and *D*_R_ = 1 in equation (1), with general cooperative kinetics written as *f*(*N, R*; *θ*) = *P*(*N, R*) − *θN* and *g*(*N, R*) = *h*(*R*) − *P*(*N, R*). Undirected unweighted graphs have symmetric adjacency *A*_*ij*_ ∈ {0,1}, node degrees *k*_*i*_ = ∑_*j*_*A*_*ij*_, and combinatorial Laplacian *L* = diag(*k*_*i*_) − *A*, whose eigenvalues obey 0 = *λ*_1_ < *λ*_2_ ≤ ⋯ ≤ *λ*_*M*_ ≡ *λ*_max_ with orthonormal eigenvectors *ϕ*^(*α*)^. Equal-rate exchange per link yields the transport operator −*DL*^49^, making total emigration proportional to patch degree; fixing total emigration per patch instead gives −*DL* diag(*k*_*i*_) ^−1^, whereas the row-normalized ablation operator in Supplementary Fig. S3b left-multiplies *L* by diag(*k*_*i*_) ^−1^ to preserve homogeneous steady states (*L***1** = 0). Symmetric exchange guarantees a real Laplacian spectrum, in contrast to directed networks where complex eigenvalues can induce oscillatory instabilities^50^.

The 97-network paired ensemble analyzed in Figs. 2 and 3 comprises 96 synthetic 16-patch graphs across six families (Barabási–Albert preferential attachment, fixed-link Erdős–Rényi, Watts–Strogatz small-world, random 4-regular, and periodic and open square lattices) together with one empirical 52-reach river network treated as an undirected unit-conductance tree. Separate mechanistic benchmarks examine symmetric cycles and stars (Fig. 4), a fixed 36-patch, 87-link random geometric graph^42^ (Fig. 5), and paths, cycles, stars and complete graphs (Fig. 6). Network construction parameters, random seeds and per-figure ensemble sizes are documented in Supplementary Information S8.

### Linear stability and pre-collapse Turing onset

Ordering the state vector as *x* = (*N*^T^, *R*^T^)^T^ ∈ *R*^2*M*^, the complete 2*M* × 2*M* Jacobian of equation (1) at any equilibrium is

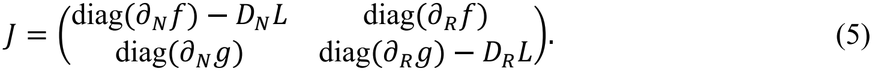

Along a homogeneous equilibrium, local derivatives are identical across patches and expanding perturbations in the Laplacian eigenbasis *ϕ*^(*α*)^ decouples the linearized dynamics into *M* independent two-component modal equations 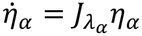 with *J* _*λ*_ = *J*_0_ − *λ* diag(*D*_*N*_, *D*_R_), where *J*_0_ is the isolated-patch Jacobian. Because tr *J* _*λ*_ = tr *J*_0_ − (*D*_*N*_ + *D*_R_)*λ* < 0 throughout the stable upper branch, Hopf bifurcation is excluded and stationary spatial onset occurs at the first positive-to-negative crossing of the modal determinant

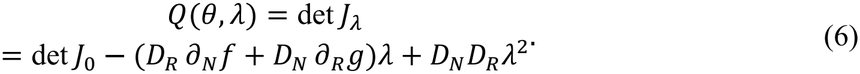

Evaluating equation (6) as the homogeneous state approaches its fold (det *J*_0_ → 0^+^ with *∂*_*N*_*f* > 0 and *∂*_R_*g* < 0) shows that a nonzero mode *λ* destabilizes strictly before collapse whenever *D*_*N*_ < *D*_R_*∂*_*N*_*f/*(*D*_R_*λ* − *∂*_R_*g*). Maximizing over all nonzero eigenvalues selects the algebraic connectivity *λ*_2_ and yields the onset cutoff *D*_*T*_ in equation (2). In the quadratic realization (*D*_R_ = 1), each mode’s exact onset curve is parameterized by the homogeneous upper-branch density 1 ≤ *n* ≤ 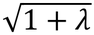 as

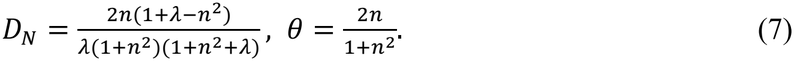

This onset curve decreases monotonically with *n* and closes at the fold ( *n* = 1) when *D*_*N*_ = 1*/*(2 + *λ*), giving *D*_*T*_ = 1*/*(2 + *λ*_2_) (Supplementary Information S1–S3).

### Single-source survival capacity and postfold persistence

Writing local production as *q*_*i*_ = *P*(*N*_*i*_, *R*_*i*_), every steady equilibrium of equation (1) obeys the exact transport balances

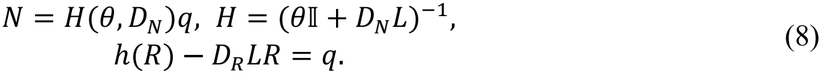

The single-source approximation retains production only at a focal patch *c* ( *q* ≃ *q*_*c*_*e*_*c*_) while preserving transport and turnover on all other patches. For linear replenishment *h*(*R*) = 2 − *R* with *D*_R_ = 1, eliminating background patches by a Schur complement (equivalent to Kron reduction^51^) yields the matrix-forest resource kernel *G* = (*I* + *L*) ^− 1^, so *R*_*c*_ = 2 − *G*_*cc*_*q*_*c*_ and *N*_*c*_ = *H*_*cc*_*q*_*c*_. Substituting into 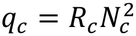 produces the focal balance 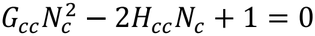, whose saddle-node fold occurs at 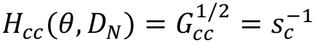 with zero-dispersal survival capacity 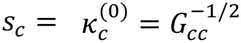. Defining dimensionless resource import *η*_R,*c*_ = 1 − *G*_*cc*_ and population export *η*_*N,c*_ = 1 − *θH*_*cc*_(*θ, D*_*N*_) expresses the implicit fold as 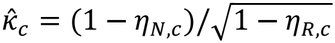.

Applying the matrix determinant lemma to 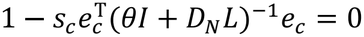 converts this fold condition directly into the eigenvalue and variational problem for a symmetric rank-one perturbation of the Laplacian in equation (3),

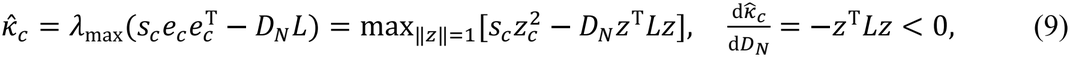

where *z* ∝ *He*_*c*_ > 0 is the normalized principal eigenvector. Evaluating the derivative at *D*_*N*_ = 0 (where *z* = *e*_*c*_) gives the exact initial loss slope −*k*_*c*_ matching the full nonlinear model to first order, while second-order background depletion and general non-quadratic kinetics are derived in Supplementary Information S4. Setting 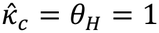 yields the single-source persistence condition *s*_*c*_[(*I* + *D*_*N*_*L*) ^−1^]_*cc*_ = 1; its maximum over *c* defines the estimated cutoff 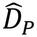, whereas full-system persistence *D*_*P*_ and the quadratic-model upper bound are established in Supplementary Information S7.

### Morse branch reconnection and reduced bifurcation equations

Write the complete steady system as *ℱ*(*x, θ, D*_*N*_) = 0 with Jacobian *J* = *ℱ*_*x*_. An ordinary fold satisfies a simple zero eigenvalue (*Jξ* = 0, *p*^T^*J* = 0, *p*^T^*ξ* = 1) with nonzero mortality projection *p*^T^*ℱ*_*θ*_ ≠ 0 and nonzero quadratic coefficient *p*^T^*ℱ*_*xx*_[*ξ, ξ*] ≠ 0. A codimension-one Morse reconnection organizer (*x*_*A*_, *θ*_*A*_, *D*_*A*_) additionally satisfies *p*^T^*ℱ*_*θ*_ = 0 and nonzero dispersal sensitivity 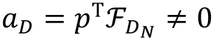. Choosing *w* solving *Jw* = −*ℱ*_*θ*_ in a complement of *ξ* and expanding (*x, θ*) = (*x*_*A*_, *θ*_*A*_) + *u*(*ξ*, 0) + *t*(*w*, 1) projects *ℱ* = 0 onto *p*^T^ to yield the reduced quadratic equilibrium surface

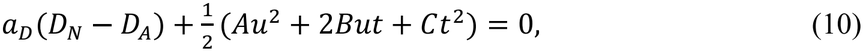

where *A* = *p*^T^*ℱ*_*xx*_[*ξ, ξ*], *B* = *p*^T^(*ℱ*_*xx*_[*ξ, w*] + *ℱ*_*xθ*_*ξ*) and *C* = *p*^T^(*ℱ*_*xx*_[*w, w*] + 2*ℱ*_*xθ*_*w* + *ℱ*_*θθ*_). When *AC* − *B*^2^ < 0 and *A* ≠ 0, the reduced quadratic form is indefinite; completing the square and rescaling (*u, t*) immediately yields the canonical hyperbola in equation (4) with 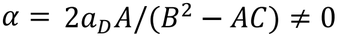 and a fold gap scaling as 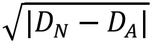. The degree-contrast competition mechanism, general two-field sign-reversal derivation, global necessity argument, cross-model star continuations and three mechanism ablations are detailed in Supplementary Information S5.

### Adiabatic stepping, equilibrium continuation and stability verification

Quasistatic (adiabatic) forward trajectories start on the homogeneous upper branch and increment mortality *θ* in small discrete steps. After each step, bounded zero-sum relative perturbations of amplitude *ϵ* are applied independently to *N* and *R* (preserving total field sums while breaking symmetry and testing basin robustness), and the complete 2*M*-dimensional ordinary differential equations are integrated deterministically using stiff implicit solvers (BDF or LSODA; typical tolerances rtol ≤ 2 × 10^−9^, atol ≤ 10^−11^). A surviving state is accepted only when the steady residual satisfies ‖*ℱ*‖_∞_ < 10^−9^, the temporal tail is stationary, and the complete Jacobian in equation (5) satisfies max Re spec (*J*) < 0, strictly separating equilibrium survival from prolonged ecological transients^52^. Collapse is recorded when all *N*_*i*_ < 10^−8^.

Independent of forward histories, equilibrium branches (both stable and unstable) are traced by Newton–Raphson and pseudo-arclength continuation. Exact steady resource elimination *R* = [*I* + *L* + diag(*N*^2^)] ^−1^2**1** is used solely to accelerate equilibrium root finding, whereas stability and zero-mode detection always evaluate the complete 2*M* × 2*M* Jacobian in equation (5). On symmetric stars and cycles, invariant synchrony subspaces^53^ reduce the branch continuation dimension while full transverse perturbations determine stability. Codimension-one Morse organizers (*x*_*A*_, *θ*_*A*_, *D*_*A*_) are located directly to high precision (< 10^−13^ on stars and < 10^−11^ on the 36-patch geometric graph) by damped Newton iteration on the augmented bordered system combining *ℱ*(*x, θ, D*_*N*_) = 0 with the two bordered singularity conditions imposing a zero eigenvalue and *p*^T^*ℱ*_*θ*_ = 0. Full numerical protocols, per-figure parameters, perturbation sweeps, competitor-removal trials and multi-patch terminal-state statistics are provided in Supplementary Information S6, S8 and S9.

## Data availability

All network realizations, derived trajectories, equilibrium continuation outputs and figure source data supporting this study are available at https://github.com/Haaachi/TippingEvasion. The empirical dendritic river network (52-reach Bear Valley Creek component of MiddleFork04.ssn, network 1) is derived from the US Environmental Protection Agency SSN2 dataset (https://github.com/USEPA/SSN2, commit d454f61dc877cafc570434ee819ebe4285406766).

## Code availability

All simulation, equilibrium continuation, analytical verification and figure-generation code is openly available under the MIT License at https://github.com/Haaachi/TippingEvasion.

## Acknowledgements

This work was supported by the National Natural Science Foundation of China (grant no. 32671654 to J.H. and grant no. 12401631 to W.G.). Z.H. thanks the Seed STEM Fellows Program for providing computational resources and regular discussions.

## Author contributions

Z.H. and J.H. conceived and designed the study. Z.H., W.G. and J.H. developed the theoretical framework and analytical derivations. Z.H. and W.G. performed the numerical simulations and branch continuations. Z.H., W.G., J.H. and W.L. analyzed and interpreted the results. Z.H. and J.H. designed and prepared the figures. J.H. and J.L. supervised the project.

## Declaration of AI use

Z.H. used GPT-6 Astra (OpenAI) to assist with revisions to the research code and used Gemini 4 Neon (Google) to polish the language of the manuscript and refine the plotting code used to produce the figures. Z.H. reviewed the revised code and final manuscript, verified the numerical results and figures, and takes full responsibility for the accuracy, integrity, and originality of the work.

