## Supplementary Information for "Accessible and inaccessible routes to tipping evasion on dispersal networks"

[*]Correspondence to: Jiliang Hu (jilianghu@szbl.ac.cn)

#### Contents

**S1 Local reaction kinetics and the network formulation** **3**
- S1.1 Universality across reaction systems and mechanistic boundary conditions 4

**S2 Spectral onset of spatial reorganization** **7**

**S3 Exact steady-state identities and stability** **8**

**S4 The capacity of a localized surviving patch** **9**
- S4.1 General production and replenishment 9
- S4.2 Focal-patch balance and Schur-complement reduction 10
- S4.3 Return kernels and degree bounds 10
- S4.4 Variational bounds and small-dispersal expansion 11
- S4.5 Exact zero-population-dispersal ceiling 11
- S4.6 Departure from the singleton limit 11
- S4.7 Degree growth and network-size scaling 13

**S5 How pattern transitions select surviving capacity** **13**
- S5.1 Stable states and deterioration paths 13
- S5.2 How unequal external degrees enter the equations 13
- S5.3 The Morse organizer 15
- S5.4 Global necessity, cross-model universality and mechanism ablations 15
- S5.5 Fold-gap orientation reversal and degree scaling on stars 17

**S6 Surviving-patch selection and spatial structure on a geometric network** **21**
- S6.1 Stable localized intervals and perturbation-dependent selection 21
- S6.2 Predicting a selected surviving patch's spatial footprint 22
- S6.3 Localized branch intervals and local Morse reconnection in Figure 5 23

**S7 Onset and postfold persistence thresholds** **25**
- S7.1 An exact spectral bound on postfold persistence 25
- S7.2 Comparing the two thresholds through transport returns 27
- S7.3 Finite amplitude at the final Turing onset 28

**S8 Numerical methods and figure provenance** **30**

The analysis connects three aspects of tipping evasion on networks: the onset of spatial organization, the survival capacity of localized states and the pattern transitions that select among them. Core working equations—the complete Jacobian, linear modal onset, quadratic single-source eigenvalue reduction, Morse quadratic normal form and numerical continuation protocols—are presented in the Methods; this Supplementary Information supplies the general proofs, cross-model universality checks, higher-order asymptotics and complete figure provenance. Sections S1–S2 establish the local feedback, ecological and cross-domain scope (Table S1; Figure S1) and spectral onset (Main Text Figure 2). Sections S3–S4 connect steady transport balances to the single-source approximation, its survival capacity and full-system fold validation (Figure S2; Main Text Figures 2 and 3). Sections S5–S6 resolve how branch reconnections, local competition and causal interventions select surviving patches and determine terminal spatial footprints (Figures S3–S5; Main Text Figures 4 and 5). Section S7 compares linear onset with postfold persistence, maps full-system edge-dispersal bifurcation diagrams for the canonical topologies and derives a size-independent survival bound for the quadratic realization (Figures S6 and S7; Main Text Figure 6). Section S8 specifies the numerical protocols and figure provenance for all main and supplementary displays. Section S9 audits individual-network survival trajectories against the single-source capacity prediction, reports surviving patch fractions across all nine network classes, and resolves the two physical mechanisms producing multi-patch terminal states (Figures S8–S10).

### S1 Local reaction kinetics and the network formulation

Consider a population $N_i \geq 0$ and a resource $R_i \geq 0$ on each of $M \geq 2$ patches. The general reaction–resource formulation is

$$\dot{N}_i = P(N_i, R_i) - \theta N_i - D_N (LN)_i, \tag{S1}$$

$$\dot{R}_i = h(R_i) - P(N_i, R_i) - D_R (LR)_i. \tag{S2}$$

The conversion yield is absorbed into the units. Here $P$ is production, $h$ is replenishment minus resource turnover, and $\theta$ is mortality. We take $\theta > 0$, $D_N \geq 0$ and $D_R > 0$. We assume smooth kinetics, $P(0, R) = P(N, 0) = 0$, $P \geq 0$ in the positive quadrant and $h(0) \geq 0$. These conditions preserve nonnegative states. For a bounded system, a sufficient replenishment condition is $h(R) \leq a - bR$ with $a, b > 0$. Summing the two fields then gives

$$\frac{\mathrm{d}}{\mathrm{d}t} \sum_i (N_i + R_i) \leq Ma - \min(\theta, b) \sum_i (N_i + R_i).$$

Dispersal links local population dynamics to regional persistence [1], with corridor experiments demonstrating rescue of declining local populations [2]. Because it also couples species interactions across patches [3], extending tipping-point theory to connected ecosystems requires both local feedbacks and spatial organization [4]. Equations (S1)–(S2) retain these population and resource balances explicitly, resolving how exchange reshapes a finite-density living state as mortality increases.

Cooperative microbial populations provide experimental examples of density-dependent growth and collapse [5, 6]. Local cooperation is represented by an interval on which $\partial_N [P(N, R)/N] > 0$. The local living branch is assumed to end at a simple saddle-node. These two properties specify the local feedback and the tipping event used in the analysis.

As defined in the Methods, the graph is undirected and unweighted with combinatorial transport operator $-DL$ [7], relating local population interactions to spatial coexistence and instability [8, 9]. Connectedness gives a unique zero mode ($L\mathbf{1} = 0$), preserving isolated-patch homogeneous dynamics. By contrast, fixed-total emigration per patch replaces $-DL$ with $-DL\,\mathrm{diag}(k)^{-1}$ whose stationary distribution is proportional to degree [7], and directed transport introduces complex eigenvalues capable of oscillatory spatial instabilities [10]. The real, orthogonal modal decomposition below relies on symmetric diffusive exchange on the fixed graph.

Use the scalar local rates $f(N, R; \theta) = P(N, R) - \theta N$ and $g(N, R) = h(R) - P(N, R)$ throughout. For vector calculations, write $y = (N, R)^{\mathsf{T}}$ and $\boldsymbol{r}(y; \theta) = (f, g)^{\mathsf{T}}$. At a local fold $(y_H, \theta_H)$, write $J_H = \boldsymbol{r}_y$ and choose nullvectors $J_H \xi = 0$, $p^{\mathsf{T}} J_H = 0$, $p^{\mathsf{T}} \xi = 1$. The ordinary-fold conditions are

$$\operatorname{tr} J_H < 0, \qquad p^{\mathsf{T}} \boldsymbol{r}_\theta \neq 0, \qquad p^{\mathsf{T}} \boldsymbol{r}_{yy}[\xi, \xi] \neq 0. \tag{S3}$$

The high branch is stable before the fold. With $\partial_R P > 0$ and $h' < 0$, the Jacobian entries are

$$\partial_N f = \partial_N P - \theta, \quad \partial_R f = \partial_R P, \quad \partial_N g = -\partial_N P, \quad \partial_R g = h' - \partial_R P.$$

At the fold, $\det J_H = h'(\partial_N P - \theta_H) + \theta_H \partial_R P = 0$. Consequently $(\partial_N f)_H = -\theta_H (\partial_R P)_H / h'_H > 0$. Since $P/N = \theta_H$ at the positive equilibrium, $\partial_N (P/N)_H = (\partial_N f)_H / N_H > 0$: the fold has a locally self-activating population direction coupled to resource depletion.

The same two-field form describes local autocatalytic production in vegetation–water and chemical reaction models [11, 12, 13]. For example, take $P(N, R) = RN^p$ and $h(R) = a - bR$, with $p > 1$ and $a, b > 0$. The positive homogeneous branch is parameterized by

$$R(N) = \frac{a}{b + N^p}, \qquad \theta(N) = \frac{aN^{p-1}}{b + N^p}.$$

Its fold is

$$N_H^p = (p - 1)b, \qquad R_H = \frac{a}{pb}, \qquad \theta_H = \frac{a[(p - 1)b]^{(p-1)/p}}{pb}.$$

The determinant vanishes there, while $\operatorname{tr} J_H = (p - 1)\theta_H - pb$. Thus $(p - 1)\theta_H < pb$ gives the stable local fold required by Eq. (S3). This family includes the quadratic and cubic production laws checked via the single-source fold map in Section S4.

In the Gray–Scott interpretation, the supplied substrate is $R$ and the autocatalyst is $N$. With feed $F$ and additional autocatalyst loss $k_{\text{loss}}$, the local rates have $p = 2$, $a = b = F$ and $\theta = F + k_{\text{loss}}$. Holding feed fixed and varying loss gives

$$N_H = \sqrt{F}, \qquad R_H = \frac{1}{2}, \qquad \theta_H = \frac{\sqrt{F}}{2}, \qquad \operatorname{tr} J_H = \frac{\sqrt{F}}{2} - 2F.$$

The interval $1/16 < F < 1/4$ therefore admits a stable ordinary fold with positive $k_{\text{loss}}$. This identifies a chemical realization of the local assumptions; the network onset and focal-patch fold derivations retain the general functions $P$ and $h$.

Models with additional ecological fields also connect spatial organization to persistence. Vegetation-enhanced infiltration couples biomass to soil and surface water and sustains patterned vegetation beyond the homogeneous survival threshold [14]. Spatial aggregation can sustain plant–pollinator coexistence beyond its homogeneous threshold [15].

Reaction–diffusion systems support other local dynamical structures. Monostable chemical reactors can form localized network patterns [16], and trophic networks can undergo oscillatory dispersal instabilities [17, 18]. The simple local fold in Eq. (S3) selects the class whose patterned continuation is followed here.

For the main realization, we use the local vegetation–water kinetics of Ref. [11] with dimensionless resource input two, and fix the resource dispersal rate on the graph:

$$P(N, R) = RN^2, \qquad h(R) = 2 - R, \qquad D_R = 1. \tag{S4}$$

The positive equilibria obey $Rn = \theta$ and $R(1 + n^2) = 2$, giving

$$n_\pm = \frac{1 \pm \sqrt{1 - \theta^2}}{\theta}, \qquad R_\pm = \frac{\theta}{n_\pm}, \qquad (n_H, R_H, \theta_H) = (1, 1, 1). \tag{S5}$$

At collapse, $(N, R) = (0, 2)$. The upper homogeneous branch has $n \geq 1$ and a negative Jacobian trace.

#### S1.1 Universality across reaction systems and mechanistic boundary conditions

Tipping evasion through network-organized pattern formation requires three linked ingredients: a local fold of the homogeneous active state, a pre-fold network Turing instability, and an accessible stable postfold patterned equilibrium. Table S1 organizes our dynamical scope into two parts. Part I compiles six distinct nonlinear two-field systems spanning ecology (quadratic and two saturating cooperative production–resource laws), autocatalytic chemistry (Gray–Scott), epidemiology (two-field saturated-treatment SIS) and excitable neural dynamics (two-field bistable FitzHugh–Nagumo). In every case, full-system forward integration from the homogeneous equilibrium across its pre-fold Turing onset reaches a full-Jacobian-stable heterogeneous equilibrium beyond the local fold (verified across two step-size and perturbation protocols per system, with full equilibrium residual below $10^{-9}$ and confirmed by finite-difference Jacobian and Radau or stricter-tolerance checks). The quoted postfold test points verify existence and accessibility beyond the fold rather than ultimate persistence limits; non-resource realizations (SIS and FitzHugh–Nagumo) establish the broader dynamical tipping-evasion pathway without implying direct transfer of the resource-capacity formula Eq. (S18). Part II compiles negative controls and mechanistic boundary conditions showing why both local self-activation and a second diffusing inhibitory or resource field are essential.

Table S1: **Verified network tipping-evasion realizations and mechanistic boundary conditions.** Part I summarizes six nonlinear reaction–diffusion systems in which full-system forward integration from the homogeneous branch reaches a stable patterned state beyond the homogeneous fold. Part II summarizes contrasting scalar and two-field feedbacks that fail at least one requirement under identical-patch undirected Laplacian diffusion ($L\mathbf{1} = 0$). Parameters are positive unless stated; symbols are local to each row.

| Reaction system | Equations, local fold and test setup | Verified network outcome and mechanistic scope |
| --- | --- | --- |
| *Part I: Verified network tipping-evasion realizations (full-system forward paths, stable postfold equilibria)* | | |
| Quadratic cooperative production–resource depletion (main model) | $\dot{N}_i = R_i N_i^2 - \theta N_i - D_N(LN)_i$,<br>$\dot{R}_i = 2 - R_i - R_i N_i^2 - D_R(LR)_i$ ($D_R = 1$) [11, 13]. Local fold $(N_H, R_H, \theta_H) = (1, 1, 1)$. General $P = RN^p$ ($p > 1$) fold in Section S1. | Full 97-network ensemble and branch continuation establish pre-fold Turing onset, postfold surviving patches, shifts from hubs toward less-connected patches and Morse reconnections (Main Text Figures 1–6). Cubic production and nonlinear replenishment also obey the single-source fold map (Section S4). |
| Per-capita saturating cooperation–resource depletion | $\dot{N}_i = R_i h_1(N_i) - \theta N_i - D_N(LN)_i$,<br>$\dot{R}_i = 2 - R_i - R_i h_1(N_i) - D_R(LR)_i$, with $h_1(N) = cN^2/(1 + aN)$, $a = 1$ and $c = ((1 + \sqrt{1 + 2a})/2)^2 = ((1 + \sqrt{3})/2)^2$. Fold $\theta_H = 1.000$. Five-patch star, $D_N = 0.03$, $D_R = 1$. | Pre-fold Turing onset at $\theta_T = 0.890$ ($\lambda = 5$); full-system forward paths (steps $0.002, 0.001$; perturbations $10^{-5}, 10^{-6}$) reach verified stable postfold patterns at $\theta = 1.150$ (full Jacobian spectral abscissa $-0.734$). |
| Total-production saturating cooperation–resource depletion | Same two-field balance with $h_2(N) = N^2/(1 + \beta N^2)$, $\beta = 0.5$. Fold $N_H = \theta_H = 0.816$. Five-patch star, $D_N = 0.03$, $D_R = 1$. | Pre-fold Turing onset at $\theta_T = 0.798$ ($\lambda = 5$); full-system forward paths reach verified stable hub- or leaf-centered postfold patterns at $\theta = 0.900$ (spectral abscissae $-0.476$ and $-0.290$). |
| Gray–Scott autocatalytic chemical reactor | $\dot{v}_i = u_i v_i^2 - (F + k)v_i - D_v(Lv)_i$,<br>$\dot{u}_i = F(1 - u_i) - u_i v_i^2 - D_u(Lu)_i$ [12], $F = D_u = 1/9$, $D_v = 0.001$, increasing loss $k$. Fold $k_H = 0.056$. Two-patch link. | Pre-fold Turing onset at $k_T = 0.034$; full-system forward paths reach a verified stable localized state at $k = 0.074$ (spectral abscissa $-0.108$, residual $< 10^{-15}$). Chemical realization sharing quadratic autocatalytic structure. |
| Two-field saturated-treatment SIS epidemic model | $\dot{S}_i = \Lambda - dS_i - \beta S_i I_i + \gamma I_i + \frac{rI_i}{1+aI_i} - D_S(LS)_i$,<br>$\dot{I}_i = \beta S_i I_i - (d + \delta + \gamma)I_i - \frac{rI_i}{1+aI_i} - D_I(LI)_i$ [19], $\Lambda = 2, d = 1, \delta = \gamma = 0.1, \beta = a = 2$, $D_I = 0.01, D_S = 1$, increasing treatment $r$. Endemic fold $r_H = 3.457$. Five-patch star. | Saturated treatment induces infection self-activation ($\partial_I f_I > 0$) coupled to susceptible depletion. Turing onset at $r_T = 1.904$ leads to verified stable localized endemic patterns at $r = 4.000$ (spectral abscissa $-0.117$). Demonstrates dynamical persistence of an active state (delayed disease elimination), not ecological benefit or direct transfer of Eq. (S18). |

**Table S1 continued**

| Reaction system | Equations, local fold and test setup | Verified network outcome and mechanistic scope |
| --- | --- | --- |
| Two-field bistable FitzHugh–Nagumo excitable dynamics | $\dot{v}_i = v_i - v_i^3/3 - w_i + I - D_v(Lv)_i$, $\dot{w}_i = (v_i + a - bw_i)/\tau - D_w(Lw)_i$ [20], $a = 0, b = 2, \tau = 1$, $D_v = 0.001, D_w = 1$, decreasing drive $I$. High-voltage fold $I_H = -0.236$. Two-patch link. | Turing onset at $I_T = -0.217$ leads to a verified stable localized high-voltage equilibrium at $I = -0.300$ (spectral abscissa $-1.353$; all 452 archived states stable with residual $< 6.2 \times 10^{-13}$). Requires two-field diffusion ($D_w > 0$); represents stationary depolarized-state persistence rather than sustained spiking. |
| *Part II: Mechanistic boundary conditions and negative controls* | | |
| Scalar strong Allee effect and scalar cooperative SIS | $\dot{u}_i = ru_i(1 - u_i/K)(u_i/A - 1) - mu_i - D(Lu)_i$ ($0 < A < K$), or $\dot{x}_i = x_i[\beta_1 + (\beta_2 - \beta_1)x_i - \beta_2 x_i^2 - \mu] - D(Lx)_i$ ($\beta_2 > \beta_1 \geq 0$). Fold $m_F$ or $\mu_H = (\beta_1 + \beta_2)^2/(4\beta_2)$. | Excluded: no classical Turing instability ($\sigma_\alpha = f'(x_*) - D\lambda_\alpha < 0$). Beyond the fold, conservative diffusion cannot sustain any positive pattern because $\frac{\mathrm{d}}{\mathrm{d}t}\sum_i x_i \leq -(\mu - \mu_H)\sum_i x_i$ for all undirected graphs and all $D \geq 0$. |
| Pure saturating mutualism and voltage-only FHN ($D_w = 0$) | $\dot{x} = x[-m - bx + \gamma y/(C + y)]$, $\dot{y} = y[-m - by + \gamma x/(C + x)]$ ($\gamma > bC$, fold $m_F = (\sqrt{\gamma} - \sqrt{bC})^2$); or FHN with $D_w = 0$. | Excluded: in pure mutualism $f_x, g_y < 0$; in $D_w = 0$ FHN, $\det(J_0 - \lambda\,\mathrm{diag}(D_v, 0)) = \det J_0 + (b/\tau)D_v\lambda > 0$. A local fold alone cannot trigger classical Turing onset without a second diffusing inhibitory or resource field. |
| Competitive Lotka–Volterra and Rosenzweig–MacArthur predation | $\dot{u} = u(r_1 - a_{11}u - a_{12}v)$, $\dot{v} = v(r_2 - a_{21}u - a_{22}v)$; or $\dot{u} = ru(1 - u/K) - p(u)v$, $\dot{v} = v[ep(u) - m]$ with $p(u) = au/(1 + ahu)$. | Excluded: neither admits a generic ordinary coexistence fold; at stable coexistence $f_u < 0$ and $g_v \leq 0$, preventing classical Turing destabilization under identical-patch diffusion. |

These Part II controls pinpoint the exact structural role of two-field coupling. For a general two-component system $\dot{u} = f(u, v) - D_u Lu$ and $\dot{v} = g(u, v) - D_v Lv$, local stability gives $\operatorname{tr} J_0 < 0$ and $\det J_0 > 0$, and each graph mode satisfies

$$\det(J_0 - \lambda\,\mathrm{diag}(D_u, D_v)) = \det J_0 - \lambda(D_v f_u + D_u g_v) + D_u D_v \lambda^2.$$

Diffusion always lowers the trace, so classical spatial destabilization is excluded whenever both diagonal entries are nonpositive (eliminating pure mutualism, Lotka–Volterra competition and Rosenzweig–MacArthur predation) or when only the self-activating field diffuses ($D_w = 0$ in FitzHugh–Nagumo). Likewise, in the single-variable cooperative SIS model $\dot{x}_i = x_i[g(x_i) - \mu] - D(Lx)_i$ with $g(x) \leq \mu_H$, summing over patches eliminates conservative transport ($\mathbf{1}^{\mathsf{T}} L = 0$) and yields

$$\frac{\mathrm{d}}{\mathrm{d}t}\sum_i x_i = \sum_i x_i[g(x_i) - \mu] \leq -(\mu - \mu_H)\sum_i x_i,$$

proving that total activity decays exponentially beyond $\mu_H$ for any initial state and any $D \geq 0$. Retaining susceptible and infected classes as distinct diffusing fields lifts this constraint in Part I. Finally, certain two-species trophic laws, such as prey Allee effects with predator self-limitation or cooperative hunting, can also display the required activator–inhibitor fold sign structure, though full postfold network branch continuation for those trophic systems remains outside the verified set in Part I.

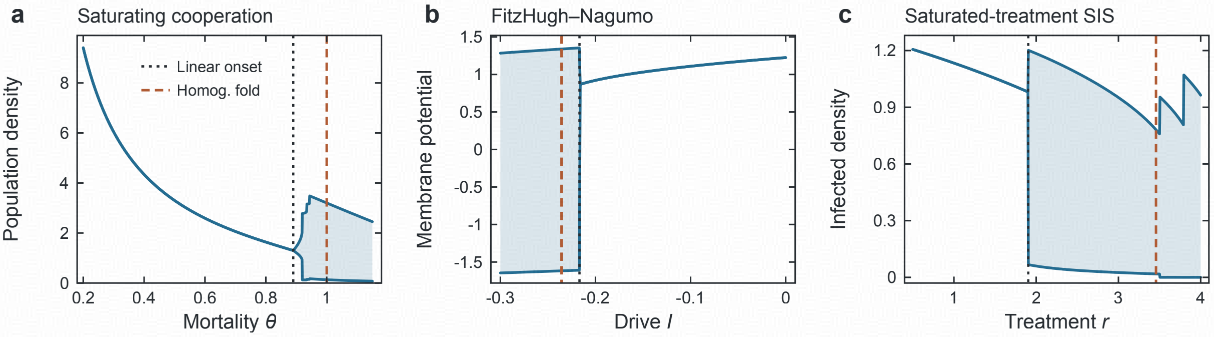

Figure S1: **Localized activity beyond the homogeneous fold across nonlinear reaction systems.** Bands span the minimum to maximum patch state across equilibrated parameter steps along full-system forward trajectories; vertical dotted and dashed lines mark linear Turing onset and the homogeneous fold, respectively. Parameter forcing advances left to right in panels a and c (increasing $\theta$ or $r$) and right to left in panel b (decreasing $I$). **a,** Per-capita saturating cooperation with resource depletion on a five-patch star ($D_N = 0.03$, $D_R = 1$) as mortality $\theta$ increases from homogeneous active equilibrium past $\theta_T \simeq 0.890$ and $\theta_H = 1.000$ to $\theta = 1.150$. **b,** Bistable FitzHugh–Nagumo dynamics on a two-patch link ($D_v = 0.001$, $D_w = 1$) as external drive $I$ decreases past $I_T \simeq -0.217$ and $I_H \simeq -0.236$ to a stationary localized high-voltage state at $I = -0.300$. **c,** Two-field saturated-treatment SIS epidemic model on a five-patch star ($D_I = 0.01$, $D_S = 1$) as treatment rate $r$ increases past $r_T \simeq 1.904$ and endemic fold $r_H \simeq 3.457$ to a stable localized endemic pattern at $r = 4.000$. All endpoints have full-Jacobian spectral abscissa strictly negative and verify survival beyond the homogeneous fold without invoking the single-source closure; quoted final forcing values are verified test points rather than ultimate existence limits.

### S2 Spectral onset of spatial reorganization

At a homogeneous living equilibrium, expanding perturbations in orthonormal Laplacian eigenvectors yields the decoupled modal Jacobians $J_\lambda$ and determinant $Q(\theta, \lambda) = \det J_\lambda$ in Methods Eq. (6) [21, 22]. Evaluating Methods Eq. (6) at the local fold ($\det J_0 = 0$, $(\partial_N f)_H > 0$, $(\partial_R g)_H < 0$) shows that a fold-adjacent unstable graph mode exists whenever

$$0 \leq D_N < \frac{D_R(\partial_N f)_H}{D_R\lambda_2 - (\partial_R g)_H}. \tag{S6}$$

For every rate in this nonempty interval, the $\lambda_2$ determinant is strictly negative at the fold, so by continuity that mode destabilizes on the living branch strictly before collapse. If the homogeneous state is stable at lower mortality, a stationary spatial instability must therefore intervene, with the local feedback and finite-graph spectral gap jointly setting the guaranteed window.

At equality in Eq. (S6), the determinant at the homogeneous fold factors as

$$\det J_\lambda|_{\theta_H} = D_N D_R \lambda(\lambda - \lambda_2).$$

The homogeneous mode and the $\lambda_2$ eigenspace are then marginal, while every mode with $\lambda > \lambda_2$ remains stable. A continuous spectrum would also contain the unstable interval $0 < \lambda < \lambda_2$. The finite spectral gap is therefore essential to this meeting of the two instabilities. In the continuum modulation theory of Ref. [23], the critical wavenumber is assumed to remain nonzero as a Turing bifurcation meets a fold. Its two-component limit instead approaches zero wavenumber and requires a degenerate reduction (Remark 1.3 of that work). Here the graph spectrum is retained explicitly.

For the quadratic realization Eq. (S4), the exact mode onset curve $D_\lambda(n)$ and $\theta(n) = 2n/(1 + n^2)$ ($1 \leq n \leq \sqrt{1 + \lambda}$) are given in Methods Eq. (7). To prove its strict monotonicity with respect to $u = n^2$ in the interior, differentiate logarithmically:

$$\frac{\mathrm{d}}{\mathrm{d}u} \log D_\lambda = \frac{1}{2u} - \frac{1}{1 + \lambda - u} - \frac{1}{1 + u} - \frac{1}{1 + u + \lambda} < 0,$$

since $u \geq 1$ makes $\frac{1}{2u} - \frac{1}{1+u} \leq 0$. Each nonzero mode therefore has a unique pre-fold onset for $D_N < D_\lambda(1) = (2 + \lambda)^{-1}$, closing at the fold at equality and giving the global cutoff $D_T = (2 + \lambda_2)^{-1}$ (Main Text Eq. (2)). The first onset is the minimum over available mode onsets. It selects the first unstable eigenspace. After onset, relative modal growth rates and nonlinear interactions shape the diversity of stable patterns [24, 25]. At $D_N = 0$ this selects $\lambda_{\max}$:

$$\theta_T(0) = \frac{2\sqrt{1 + \lambda_{\max}}}{2 + \lambda_{\max}}. \tag{S7}$$

Every connected unweighted graph with at least two patches has $\lambda_{\max} \geq 2$. For a link $i$–$j$, the Rayleigh quotient of $(e_i - e_j)/\sqrt{2}$ is $(k_i + k_j + 2)/2 \geq 2$. Therefore $\theta_T(0) \leq \sqrt{3}/2$, attained by two patches.

A star with hub degree $k \geq 2$ has nonzero eigenvalues 1 and $k + 1$. The onset switch $D_\times$ in Figure 4e,f equates their onset curves in Methods Eq. (7), giving $n_\times^4 + (k + 2)n_\times^2 - 2(k + 2) = 0$ and $D_\times = D_1(n_\times)$, with $n_\times > 1$. The first unstable eigenspace changes from the hub–leaf mode to leaf-difference modes. For the five-patch star, $D_\times \simeq 0.11351194$ and $\theta_\times \simeq 0.97422480$.

For $D_N > 0$, the interior minimum of $Q$ over continuous $\lambda \geq 0$ occurs at

$$\lambda_* = \frac{\theta - D_N(1 + n^2)}{2D_N}$$

when this is positive. This is an optimization over modes; the actual graph onset is determined by discrete spectral sampling.

Near the cutoff of one mode, write $\delta D = (2 + \lambda)^{-1} - D_N$. Expanding Methods Eq. (7) about $n = 1$ gives

$$D_\lambda'(1) = -\frac{4(1 + \lambda)}{\lambda(2 + \lambda)^2}, \qquad 1 - \theta = \tfrac{1}{2}(n - 1)^2 + O((n - 1)^3).$$

Hence the onset approaches the fold quadratically:

$$1 - \theta_{T,\lambda} = \frac{\lambda^2(2 + \lambda)^4}{32(1 + \lambda)^2}\,\delta D^2 + O(\delta D^3). \tag{S8}$$

For a fixed graph sufficiently near its final cutoff, $\lambda = \lambda_2$. The onset moves linearly in the state coordinate $n - 1$, while mortality turns quadratically at the local fold. These two facts set the narrow onset window at large $D_N$. On the fixed 36-patch geometric graph used in Figure 5, this spectral progression shifts the leading mode from the largest eigenvalue ($\lambda_{\max}$, where degree-10 hub patch 36 carries approximately 77% of the squared modal weight at $D_N = 0$) through intermediate modes down to $\lambda_2 \simeq 0.06645$, whose eigenvector separates peripheral bottlenecks and closes linear onset at $D_T \simeq 0.48392$ (remaining within $5.2 \times 10^{-4}$ of $\theta_H = 1$ near closure).

### S3 Exact steady-state identities and stability

Summing the general steady transport balances in Methods Eq. (8) gives $\sum_i q_i = \theta \sum_i N_i = \sum_i h(R_i)$ for every equilibrium. For the quadratic realization in Eq. (S4), $q = R \odot N^2$, and the resource balance is also a linear resolvent:

$$N = Hq, \qquad R = 2\mathbf{1} - Gq, \qquad H = (\theta\mathbb{I} + D_N L)^{-1}, \quad G = (\mathbb{I} + L)^{-1}. \tag{S9}$$

Both resolvents have nonnegative entries. Summing the balances gives

$$\sum_i q_i = \theta \sum_i N_i, \qquad 2M = \sum_i R_i + \theta \sum_i N_i.$$

An alternative exact elimination useful for equilibrium continuation is

$$R = [\mathbb{I} + L + \operatorname{diag}(N^2)]^{-1} 2\mathbf{1}. \tag{S10}$$

The inverse is strictly positive on a connected graph, so every nonnegative population vector gives a positive resource solution.

Let $B(N) = \mathbb{I} + L + \operatorname{diag}(N^2)$ and write the reduced population balance as $\mathcal{G}_i = R_i(N)N_i^2 - \theta N_i - D_N(LN)_i$. Differentiating at fixed other populations, with resources given by Eq. (S10), gives

$$\frac{\partial \mathcal{G}_i}{\partial N_j} = D_N A_{ij} - 2N_i^2 [B(N)^{-1}]_{ij} R_j N_j, \qquad i \neq j.$$

Immigration from $j$ supports $i$, while resource consumption at $j$ lowers $R_i$ and its production. Their balance depends on the current pattern.

In production coordinates, physical nonzero equilibria satisfy the exact fixed-point condition

$$q = (2\mathbf{1} - Gq) \odot (Hq)^2, \qquad q \geq 0, \quad q \neq 0, \quad Gq < 2\mathbf{1}. \tag{S11}$$

Here the square and inequalities are componentwise. For $D_N > 0$, positivity of $H$ makes every population component positive. Localized patterns then have concentrated production with a populated exterior. At an exterior patch, immigration can balance mortality even when local production cannot. This is the population-balance distinction between a productive source and an immigration-supported sink [26]. For $D_N = 0$, empty population components can persist exactly.

Specializing the complete equilibrium Jacobian in Methods Eq. (5) to Eq. (S4) yields

$$J = \begin{pmatrix} \operatorname{diag}(2RN - \theta) - D_N L & \operatorname{diag}(N^2) \\ -\operatorname{diag}(2RN) & -\mathbb{I} - \operatorname{diag}(N^2) - L \end{pmatrix}. \tag{S12}$$

Stability requires $\max \operatorname{Re} \operatorname{spec}(J) < 0$ across all $2M$ perturbation directions, including transverse modes outside any symmetry subspace used for branch continuation.

### S4 The capacity of a localized surviving patch

#### S4.1 General production and replenishment

Survival capacity connects local nonlinear feedback to network position. In continuous space, localized chemical and vegetation patterns provide related persistence mechanisms. Gray–Scott spike branches have saddle-node and competition instabilities [27]; large-amplitude vegetation equilibria can exist beyond the homogeneous survival threshold [28]. Green-function representations describe resource exchange and competition between localized vegetation patches [29]. On the finite graph, the single-source closure retains production at $c$, setting the production at other patches to zero while retaining their transport and turnover. For general $h$, let $\Psi(q_c)$ be the resource solution of

$$h(R) - D_R L R = q_c e_c. \tag{S13}$$

If $h'(R_i) < 0$, implicit differentiation gives the resource response

$$\frac{\mathrm{d}R_c}{\mathrm{d}q_c} = -\left[ D_R L - \operatorname{diag}(h'(R)) \right]^{-1}_{cc} < 0. \tag{S14}$$

The population transport equation gives $N_c = \chi q_c$, where $\chi = H_{cc}(\theta, D_N)$. Treating this diagonal return as a parameter, the focal-patch equilibrium and its fold follow from

$$\Phi(q_c, \chi) = P(\chi q_c, \Psi_c(q_c)) - q_c = 0, \qquad \Phi_{q_c} = (\partial_N P)\chi + (\partial_R P)\Psi'_c(q_c) - 1 = 0. \tag{S15}$$

The derivatives in this expression are evaluated at the focal-patch state. The Jacobian of the single-source closure equations can be written as

$$J_{\text{focal}} = -\begin{pmatrix} H^{-1} & 0 \\ 0 & D_R L - \operatorname{diag}(h'(R)) \end{pmatrix} + \begin{pmatrix} e_c \\ -e_c \end{pmatrix} \begin{pmatrix} (\partial_N P) e_c^{\mathsf{T}} & (\partial_R P) e_c^{\mathsf{T}} \end{pmatrix}.$$

Both diagonal blocks are invertible for $\theta > 0$ and $h' < 0$. The matrix determinant identity gives

$$\det J_{\text{focal}} = -\det(H^{-1}) \det\left[ D_R L - \operatorname{diag}(h'(R)) \right] \Phi_{q_c}.$$

Thus $\Phi_{q_c} = 0$ is the zero-mode condition for the complete single-source system. The remaining eigenvalues determine whether the fold terminates a stable branch.

Let $(q_F, \chi_F)$ be a positive simple fold, with $\Phi_\chi \neq 0$ and $\Phi_{q_c q_c} \neq 0$. The resource response $\Psi$ is independent of population dispersal. Consequently the same fold values $(q_F, \chi_F)$ apply at every $D_N$; transport changes the mortality at which they are attained.

At $D_N = 0$, $H_{cc} = 1/\theta$, so the corresponding singleton fold is $\kappa_c^{(0)} = 1/\chi_F$. At finite dispersal its continuation in the single-source closure satisfies

$$H_{cc}(\widehat{\kappa}_c, D_N) = \frac{1}{\kappa_c^{(0)}}, \qquad \widehat{\kappa}_c(D_N) = \lambda_{\max}\left( \kappa_c^{(0)} e_c e_c^{\mathsf{T}} - D_N L \right). \tag{S16}$$

For fixed $D_N$, $\partial_\theta H_{cc} = -(H^2)_{cc} < 0$, and $H_{cc}$ decreases from infinity to zero as $\theta$ increases from zero to infinity. The first equation therefore has exactly one positive solution. At the fold, production per focal-patch individual equals $1/\chi_F = \kappa_c^{(0)}$. Substituting this fixed growth rate into the population balance gives the eigenproblem in the second equation. For $D_N > 0$, its positive eigenvector $He_c$ identifies the principal eigenvalue; at $D_N = 0$, that eigenvalue is directly $\kappa_c^{(0)}$. The nonzero derivative preserves the fold's parameter transversality. General $P$ and $h$ determine $\kappa_c^{(0)}$; linear mortality and localized production give the graph transport map.

The fold also has the profiles

$$N_F = q_F(\widehat{\kappa}_c \mathbb{I} + D_N L)^{-1} e_c, \qquad R_F = \Psi(q_F). \tag{S17}$$

The focal-patch state $N_{F,c} = \chi_F q_F$ and the resource profile are fixed along this family of folds; the population footprint spreads with dispersal. Linear replenishment makes $\Psi$ a graph-resolvent response, which yields the explicit capacity below. Consistent with Eqs. (S16)–(S17), archived algebraic checks of the single-source closure for quadratic and cubic production ($P = RN^p$, $p = 2, 3$) with linear or nonlinear replenishment ($h = 2 - R - \gamma R^3$, $\gamma = 0, 0.2$) at the degree-1 leaf patch 34 of the Figure 5 network ($D_N = 0, 0.05, 0.2, 0.35$) confirm that focal-patch population density $N_{F,c}$ remains invariant while persistence limit follows Eq. (S16) (residual $< 4.4 \times 10^{-12}$, critical Jacobian eigenvalue $< 1.2 \times 10^{-14}$).

#### S4.2 Focal-patch balance and Schur-complement reduction

For $h = 2 - R$ and $P = RN^2$, write $g_c = G_{cc}$, $h_c = H_{cc}$, $s_c = g_c^{-1/2}$ and $F_c(\theta) = \theta H_{cc} = [(\mathbb{I} + (D_N/\theta)L)^{-1}]_{cc}$. From the quadratic focal-patch fold derived in the Methods ($h_c^2 = g_c$), the implicit single-source capacity obeys

$$\widehat{\kappa}_c = s_c F_c(\widehat{\kappa}_c), \tag{S18}$$

with $\theta_H = 1$, $\kappa_c^{(0)} = s_c$, $q_F = s_c^2$, $N_{F,c} = s_c$, $R_{F,c} = 1$, and full fold profiles $N_F = s_c^2 He_c$ and $R_F = 2\mathbf{1} - s_c^2 Ge_c$ from Eq. (S17).

Eliminating background patches by a Schur complement is the graph-reduction operation underlying Kron reduction [30]. Here mortality and resource turnover contribute the diagonal sinks. Partitioning the graph into the focal patch and background $B$, with $\boldsymbol{a} = A_{Bc}$, gives

$$g_c^{-1} = 1 + k_c - \boldsymbol{a}^{\mathsf{T}}(\mathbb{I}_B + L_{BB})^{-1}\boldsymbol{a}, \tag{S19}$$

$$h_c^{-1} = \theta + D_N k_c - D_N^2 \boldsymbol{a}^{\mathsf{T}}(\theta \mathbb{I}_B + D_N L_{BB})^{-1}\boldsymbol{a}. \tag{S20}$$

The second expression includes emigrants that return to the focal patch. The first includes depletion and replenishment throughout its reservoir.

#### S4.3 Return kernels and degree bounds

For an orthonormal Laplacian basis $\phi_\alpha$,

$$[(\mathbb{I} + \tau L)^{-1}]_{cc} = \sum_{\alpha=1}^{M} \frac{\phi_\alpha(c)^2}{1 + \tau\lambda_\alpha} = \int_0^\infty e^{-t}[e^{-\tau L t}]_{cc}\, \mathrm{d}t. \tag{S21}$$

The last expression is the probability that a continuous-time random walk, started at $c$ and stopped at an independent unit-rate exponential time, ends at $c$. The matrix-forest theorem gives the equivalent weighted rooted-forest interpretation [31]. The diagonal spectral weights retain positional information in addition to eigenvalues.

The unweighted graph gives useful resource-support bounds. Since $(\mathbb{I}_B + L_{BB})\mathbf{1}_B = \mathbf{1}_B + \boldsymbol{a}$ and $\boldsymbol{a} \in \{0, 1\}^{M-1}$, positivity of the inverse implies $(\mathbb{I}_B + L_{BB})^{-1}\boldsymbol{a} \leq \mathbf{1}_B/2$. Equation (S19) therefore gives

$$1 + \frac{k_c}{2} \leq s_c^2 \leq 1 + k_c. \tag{S22}$$

The graph-dependent return term determines the location within this degree band.

For a $k$-regular graph, the return kernel has a direct walk expansion:

$$\left[(\mathbb{I} + \tau L)^{-1}\right]_{cc} = \sum_{m=0}^{\infty} \frac{\tau^m (A^m)_{cc}}{(1 + \tau k)^{m+1}}. \tag{S23}$$

The series converges because $\tau k/(1+\tau k) < 1$. The resource and population returns use $\tau = 1$ and $\tau = D_N/\theta$. The first three diagonal counts are 1, 0 and $k$; higher orders count closed walks through the surrounding graph. Equal degree therefore fixes the initial terms while allowing different positional return profiles and survival capacities.

This positional variation is present within the ten connected four-regular graphs used in the main network ensemble: although every patch has degree four, $s_c = [(\mathbb{I} + L)^{-1}_{cc}]^{-1/2}$ spans 1.895 to 1.956 across patches and realizations because of higher-order closed-walk returns in Eq. (S23). Conversely, identical zero-dispersal degree and identical resource support $s_c$ still do not uniquely fix full-model fold persistence or stability once individuals disperse: across two seven-patch counterexample graphs sharing degree $k = 2$ and $s_c = 3/2$ at the focal patch, direct 14-variable fold continuation separates at finite dispersal ($\theta_{\mathrm{end}}^{\mathrm{branch}} = 1.13755$ versus 1.14152 at $D_N = 0.20$) and encounters transverse double-zero stability losses at $D_N \simeq 0.2329$ and 0.2709, respectively.

#### S4.4 Variational bounds and small-dispersal expansion

Evaluating the Rayleigh quotient in Methods Eq. (9) on the localized basis vector $e_c$ and uniform vector $M^{-1/2}\mathbf{1}$ immediately brackets the monotonically decreasing single-source capacity:

$$\frac{\mathrm{d}\widehat{\kappa}_c}{\mathrm{d}D_N} = -z^{\mathsf{T}} L z < 0, \qquad \max\{s_c - D_N k_c, s_c/M\} \le \widehat{\kappa}_c \le s_c. \tag{S24}$$

Being the supremum of affine functions of $D_N$, $\widehat{\kappa}_c(D_N)$ is convex and converges to $s_c/M$ as $D_N \to \infty$. Different patch curves can cross; their maximum defines the predicted network capacity.

At zero population dispersal the principal eigenvector is $e_c$. Eigenvalue perturbation about this simple eigenvalue gives, for a general single-source fold $\kappa_c^{(0)}$,

$$\widehat{\kappa}_c(D_N) = \kappa_c^{(0)} - k_c D_N + \frac{k_c}{\kappa_c^{(0)}} D_N^2 + O(D_N^3). \tag{S25}$$

The linear term is the direct emigration loss. The quadratic term sums the returns through the $k_c$ incident links: the off-diagonal entries of $-L$ are one at each neighbor and zero elsewhere. Degree therefore sets the initial erosion of capacity, while resource return sets its zero-dispersal value.

#### S4.5 Exact zero-population-dispersal ceiling

At $D_N = 0$, empty population patches remain empty, so the singleton equilibrium construction is exact:

$$N_c^{\pm} = \frac{1 \pm \sqrt{1 - \theta^2 g_c}}{\theta g_c}, \qquad \theta_{F,c} = s_c, \quad N_{F,c} = s_c, \quad R_{F,c} = 1. \tag{S26}$$

For any nonnegative equilibrium and any occupied patch, Eq. (S9) gives

$$R_c = 2 - \theta \sum_j G_{cj} N_j \le 2 - \theta g_c N_c, \qquad \theta = R_c N_c.$$

Consequently

$$\theta(1 + g_c N_c^2) \le 2N_c, \qquad \theta \le s_c.$$

The global nonzero-equilibrium existence ceiling is therefore $\max_c s_c$, attained by a singleton at its fold. The maximum principle implies $G_{jc} \le G_{cc}$, so the associated resource profile is nonnegative. Full dynamical stability is evaluated using Eq. (S12).

#### S4.6 Departure from the singleton limit

The complete reaction model has the same first-order fold displacement. At zero population dispersal, write $R_j^{(0)} = 2 - s_c^2 G_{jc}$ and define

$$B_c = \sum_{j \sim c} G_{cj} R_j^{(0)} > 0. \tag{S27}$$

Along the continuation of this singleton fold, each background population satisfies $N_j = D_N A_{jc} + O(D_N^2)$, so its production is $q_j = D_N^2 R_j^{(0)} A_{jc} + O(D_N^3)$. Thus emigrants consume resource at second order. Their contribution to population returning to the focal patch requires another transport step and enters at third order. The focal-patch balances become

$$N_c = H_{cc} q_c + O(D_N^3), \qquad R_c = 2 - G_{cc} q_c - B_c D_N^2 + O(D_N^3).$$

The first-order fold conditions give $q_c = s_c^2 + O(D_N^2)$. Since $q_c(2 - G_{cc} q_c)$ is stationary at $q_c = s_c^2$, the second-order focal-patch equilibrium condition gives $H_{cc} = s_c^{-1}(1 + B_c D_N^2/2) + O(D_N^3)$. Using $\partial_\theta H_{cc} = -s_c^{-2}$ at zero dispersal, the complete model's continued fold, denoted $\theta_{\mathrm{end},c}^{\mathrm{branch}}(D_N)$, is

$$\begin{aligned} \theta_{\mathrm{end},c}^{\mathrm{branch}}(D_N) &= \widehat{\kappa}_c(D_N) - \frac{s_c B_c}{2} D_N^2 + O(D_N^3) \\ &= s_c - k_c D_N + \left( \frac{k_c}{s_c} - \frac{s_c B_c}{2} \right) D_N^2 + O(D_N^3). \end{aligned} \tag{S28}$$

The initial loss rate $-k_c$ therefore holds in the complete model. The leading difference from the single-source prediction is the resource consumed by the emigrants.

Figure S2 evaluates the single-source capacity approximation directly against full-system fold continuation across both the weak-dispersal regime and finite-dispersal cohorts. Across 376 certified full-system folds matched by network, focal patch and dispersal across the 97-network ensemble ($D_N \in \{0.01, 0.03, 0.1, 0.2\}$), Eq. (S18) achieves a median absolute relative error of 0.080% (maximum 1.829%), with signed error correlating strongly with the peripheral production share ($r_s = 0.938$; Figure S2a,b). Independently continued folds on the ten-patch path ($D_N = 0.4$, signed error $-1.886\%$) and four-patch star ($D_N = 0.36$, $-0.274\%$) demonstrate that peripheral production can also yield slight negative errors, establishing $\widehat{\kappa}_c$ as an accurate closure estimate rather than a strict global upper bound. At weak dispersal, solutions of the complete equilibrium and fold equations match the second-order departure $(s_c B_c/2) D_N^2$ in Eq. (S28) without fitted parameters (Figure S2c). Individual-network trajectory envelopes and surviving-patch fractions across dispersal are examined further in Section S9 and Figures S8–S10.

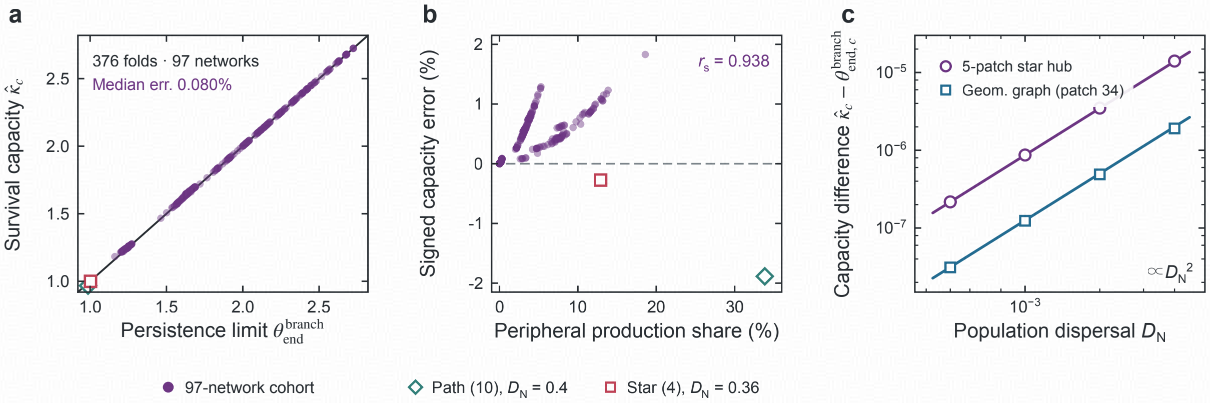

Figure S2: **Full-system validation of the single-source capacity approximation.** **a,** Predicted survival capacity $\widehat{\kappa}_c$ versus full-system persistence limit $\theta_{\mathrm{end},c}^{\mathrm{branch}}$ across 376 certified folds matched by graph, focal patch and dispersal across the 97-network ensemble (purple dots; $D_N = 0.01, 0.03, 0.1, 0.2$; median absolute relative error 0.080%, maximum 1.829%), alongside out-of-cohort checks on the ten-patch path at $D_N = 0.4$ (teal diamond) and four-patch star at $D_N = 0.36$ (crimson square). The diagonal denotes equality. **b,** Signed percentage error $100(\widehat{\kappa}_c - \theta_{\mathrm{end},c}^{\mathrm{branch}})/\theta_{\mathrm{end},c}^{\mathrm{branch}}$ versus peripheral production share $\sum_{j \neq c} q_j / \sum_j q_j$ evaluated at each full-system fold ($r_s = 0.938$ across the 376-fold cohort). Negative errors in the two out-of-cohort examples show that peripheral production can also shift full folds slightly above $\widehat{\kappa}_c$. **c,** Weak-dispersal departure $\widehat{\kappa}_c - \theta_{\mathrm{end},c}^{\mathrm{branch}}$ on the five-patch star hub and degree-1 leaf patch 34 of the 36-patch geometric graph at $D_N = 0.0005, 0.001, 0.002, 0.004$ (maximum augmented residual below $2.0 \times 10^{-14}$); lines plot the parameter-free prediction $(s_c B_c/2) D_N^2$ from Eq. (S28) with theoretical coefficients 0.8660254 and 0.1254407, respectively.

#### S4.7 Degree growth and network-size scaling

The onset and the zero-dispersal existence ceiling can be bounded by the same structural scale. Let $k_{\max}$ be the largest degree. The star formed by the links incident to a highest-degree patch is a subgraph with largest Laplacian eigenvalue $k_{\max} + 1$. Adding links adds positive semidefinite terms to the Laplacian. Conversely, $\sum_{\{i,j\}\in E}(z_i - z_j)^2 \leq 2k_{\max}\|z\|^2$. Consequently,

$$k_{\max} + 1 \leq \lambda_{\max} \leq 2k_{\max}. \tag{S29}$$

Together with Eq. (S22), this gives

$$\theta_T(0) \asymp k_{\max}^{-1/2}, \qquad \max_c s_c \asymp k_{\max}^{1/2} \quad \text{as } k_{\max} \to \infty. \tag{S30}$$

Here $\asymp$ means upper and lower bounds by constant multiples. For a graph sequence with $k_{\max} \asymp M^{\beta}$, the two scales are $M^{-\beta/2}$ and $M^{\beta/2}$. The quarter powers in Figure 2 correspond to $\beta = 1/2$. Bounded-degree lattice sequences keep both scales bounded. These statements concern the exact linear onset and the equilibrium existence ceiling at $D_N = 0$; Figure 2 follows the stable histories that approach those scales under a fixed resource supply per patch ($I = 2$). In a complementary fixed-total-supply comparison holding $MI = 32$ across Barabási–Albert graphs from $M = 16$ to 1,000 (99 independent ODE configurations at $D_N = 0.01, 0.1, 0.3$), dividing total input across more patches lowers the homogeneous fold as $\theta_H = 16/M$ and closes the pre-fold Turing window at large size ($M = 1{,}000$ for $D_N = 0.01$; $M \geq 100$ for $D_N = 0.1$; $M \geq 50$ for $D_N = 0.3$), confirming that the unbounded zero-dispersal gain in Figure 2f relies on per-patch resource supply.

### S5 How pattern transitions select surviving capacity

#### S5.1 Stable states and deterioration paths

Let $x = (N^{\mathsf{T}}, R^{\mathsf{T}})^{\mathsf{T}}$ and let $\mathcal{F}(x, \theta, D_N) = 0$ denote the full steady equations of Eqs. (S1)–(S2), with the same scalar rates $f = P - \theta N$ and $g = h - P$. The stable branches specify where activity can persist; transitions between them determine which part of that capacity is used during deterioration. A history follows a stable segment until the dynamics select another attracting state. The cycle and star illustrate how spatial equivalence or inequivalence changes the survival consequences of these transitions (Figure 4a,b). Localized solutions and their branch connections provide the established network context [32, 33]. In continuum models, pattern stability and competition for water govern how patches rearrange as rainfall declines [34]. Mixed spatial states and confined transitions can make regime shifts gradual [35, 36]. Heterogeneous local conditions change how local shifts combine into a regional response [37]. Curvature can select the position of localized Turing spots and induce positional transitions [38]. On the present network, identical local reactions act in different transport environments. Local transitions can therefore change which persistence limit controls the remaining population.

For a specified initial state and perturbation protocol $\mathcal{P}$, let $\Gamma_{\mathcal{P}}$ be its admissible histories. The available stable persistence limit and the accessible limit are different objects:

$$\Theta_{\text{stable}}(D_N) = \sup\{\theta : \mathcal{F} = 0,\ N \neq 0,\ \max \operatorname{Re}\operatorname{spec}(J) < 0\}, \tag{S31}$$

$$\Theta_{\text{access}}^{\mathcal{P}}(D_N) = \sup_{\gamma \in \Gamma_{\mathcal{P}}} \theta_{\text{end}}^{\gamma} \leq \Theta_{\text{stable}}(D_N). \tag{S32}$$

Their difference measures the survival capacity left inaccessible along admissible paths, connecting the distinct dimensions of ecological stability [39] to an observable persistence gap. Numerical histories sample $\Gamma_{\mathcal{P}}$, while continuation locates the stable branches. Changing the perturbation protocol can change which branches are reached, as expected from the attraction-domain view of persistence [40].

#### S5.2 How unequal external degrees enter the equations

Consider adjacent patches $i, j$, with $m_i, m_j$ additional links to an external population. If those links see the same external mean state $y_b$, their exact equations within this mean-state description are

$$\dot{y}_i = \boldsymbol{r}(y_i) + K[y_j - y_i + m_i(y_b - y_i)], \tag{S33}$$

$$\dot{y}_j = \boldsymbol{r}(y_j) + K[y_i - y_j + m_j(y_b - y_j)], \qquad K = \operatorname{diag}(D_N, D_R). \tag{S34}$$

Define $\delta = y_i - y_j$, $\bar{y} = (y_i + y_j)/2$, $\bar{m} = (m_i + m_j)/2$ and $\Delta k = m_i - m_j = k_i - k_j$. Subtraction gives

$$\dot{\delta} = \boldsymbol{r}(y_i) - \boldsymbol{r}(y_j) - (2 + \bar{m})K\delta + \Delta k\, K(y_b - \bar{y}). \tag{S35}$$

Writing $\bar{y} = (N_{ij}, R_{ij})^{\mathsf{T}}$ with $N_{ij} = (N_i + N_j)/2$ and $R_{ij} = (R_i + R_j)/2$, projecting the degree-contrast forcing onto a competition left eigenvector $p = (p_N, p_R)^{\mathsf{T}}$ (normalized with $p_N, p_R > 0$ toward patch $i$) gives

$$p^{\mathsf{T}}[\Delta k\, K(y_b - \bar{y})] = \Delta k \big[ p_R D_R (R_b - R_{ij}) - p_N D_N (N_{ij} - N_b) \big].$$

More generally, this sign reversal holds for any two-field stationary tipping-evasion system $\dot{u}_i = f(u_i, v_i; \mu) - D_u(Lu)_i$ and $\dot{v}_i = g(u_i, v_i; \mu) - D_v(Lv)_i$ with arbitrary control parameter $\mu$, self-activating $u$ near the local fold ($f_u > 0$), self-damping $v$ ($g_v < 0$) and cross-coupling $f_v g_u < 0$. Linearizing the steady pair difference around $(u_{ij}, v_{ij})$ with $K = \mathrm{diag}(D_u, D_v)$ gives

$$\begin{pmatrix} f_u - (2 + \bar{m})D_u & f_v \\ g_u & g_v - (2 + \bar{m})D_v \end{pmatrix} \begin{pmatrix} \delta u \\ \delta v \end{pmatrix} + \Delta k \begin{pmatrix} -D_u(u_{ij} - u_b) \\ D_v(v_b - v_{ij}) \end{pmatrix} + O(\|\delta\|^2) = 0.$$

Because $\Gamma_v \equiv |g_v| + (2 + \bar{m})D_v > 0$ unconditionally, eliminating $\delta v$ from the second equation yields the explicit symmetry-breaking transport forcing on $\delta u = u_i - u_j$ (fixing $p_u = 1$ and $p_v = f_v/\Gamma_v$):

$$\mu_{\mathrm{imp}}(D_u) = \Delta k \left[ \frac{f_v}{|g_v| + (2 + \bar{m})D_v} D_v(v_b - v_{ij}) - D_u(u_{ij} - u_b) \right].$$

In both physical sign classes with $u_{ij} > u_b$, the first bracketed term is strictly positive: for activator–substrate or resource-depletion kinetics ($f_v > 0, g_u < 0$), high-activity peaks deplete $v$ below the exterior ($v_b - v_{ij} > 0$); for activator–inhibitor kinetics ($f_v < 0, g_u > 0$), high-activity peaks generate inhibitor above the exterior ($v_b - v_{ij} < 0$, so $f_v(v_b - v_{ij}) > 0$ because higher-degree patches shed more inhibitor). Thus, whenever $\Delta k = k_i - k_j > 0$, $\mu_{\mathrm{imp}}(0) > 0$ favors the higher-degree patch $i$ at weak $D_u$, whereas increasing $D_u$ past $D_u^{\mathrm{bal}} = f_v D_v(v_b - v_{ij})/\{\Gamma_v(u_{ij} - u_b)\} > 0$ flips $\mu_{\mathrm{imp}}(D_u) < 0$ toward the lower-degree neighbor $j$, without requiring the special linear-mortality form $f = P - \theta N$ (which is used only to cast the single-source fold condition into the explicit matrix eigenvalue Eq. (S16)). By contrast, in homogeneous continuous media or on degree-regular symmetric graphs (symmetric cycles, periodic lattices and complete graphs) where $\Delta k = 0$, this degree-contrast forcing vanishes identically. When adjacent patches in an asymmetric multi-patch pattern see distinct external mean states ($y_{b,i} \neq y_{b,j}$), an additional pattern-induced neighborhood difference $\bar{m}\, K(y_{b,i} - y_{b,j})$ enters Eq. (S35); consequently, local codimension-one Morse reconnections can still occur between multi-patch branches on regular graphs or discrete lattices (for instance, on unevenly spaced multi-patch states on a symmetric cycle or in discrete lattice localization). On such vertex-transitive graphs, however, equivalent neighborhoods give identical single-patch persistence limits ($\widehat{\kappa}_1 = \cdots = \widehat{\kappa}_M$), so no degree-driven reconnection can divert trajectories past a more tolerant single-patch state.

In the five-patch star, the hub and any selected leaf have external degrees three and zero. The external mean is the mean state of the other three leaves, so Eq. (S35) is an exact decomposition for that pair. For the three-equal-high-leaf branch, write $y_h$ for the hub, $y_H$ for each high leaf and $y_L$ for the remaining leaf. Equality within the high-leaf group defines an invariant synchrony subspace, a special case of a balanced coupled-cell partition [41]. The exact six-dimensional reduction is

$$\dot{y}_h = \boldsymbol{r}(y_h) + K[3y_H + y_L - 4y_h], \tag{S36}$$

$$\dot{y}_H = \boldsymbol{r}(y_H) + K[y_h - y_H], \tag{S37}$$

$$\dot{y}_L = \boldsymbol{r}(y_L) + K[y_h - y_L]. \tag{S38}$$

For $\delta = y_h - y_H$,

$$\dot{\delta} = \boldsymbol{r}(y_h) - \boldsymbol{r}(y_H) - 5K\delta - K(y_H - y_L). \tag{S39}$$

This identifies the population-export and resource-import terms acting on the intermediate branch. For a general star with hub degree $k \geq 3$ and $k$ degree-one leaves, the same synchronized $(k-1)$-high-leaf reduction yields

$$\dot{\delta} = \boldsymbol{r}(y_h) - \boldsymbol{r}(y_H) - (k + 1)K\delta - K(y_H - y_L),$$

showing that the intermediate hub–leaf transport coupling scales linearly with $k + 1$.

#### S5.3 The Morse organizer

At a codimension-one Morse organizer $(x_A, \theta_A, D_A)$ in singularity theory [42], the criticality conditions $p^\mathsf{T}\mathcal{F}_\theta = 0$ and $a_D = p^\mathsf{T}\mathcal{F}_{D_N} \neq 0$ and the reduced quadratic equilibrium surface in $(u, t)$ with coefficients $A, B, C$ are established in Methods Eq. (10). For Eqs. (S1)–(S2), $\mathcal{F}_\theta = (-N_*, 0)^\mathsf{T}$ and $\mathcal{F}_{D_N} = (-LN_*, 0)^\mathsf{T}$; writing $p = (p_N, p_R)$, positivity of $N_*$ at $D_N > 0$ implies $p^\mathsf{T}\mathcal{F}_\theta = -p_N^\mathsf{T} N_* = 0$, forcing $p_N$ to take opposite signs across competing patches while $a_D = -p_N^\mathsf{T} L N_* \neq 0$ keeps $\mathrm{rank}[\mathcal{F}_x\ \mathcal{F}_\theta\ \mathcal{F}_{D_N}] = 2M$. The full equilibrium set is therefore a smooth local two-dimensional surface whose restricted dispersal coordinate $D_N$ has a critical point at the organizer.

The indefiniteness condition $AC - B^2 < 0$ makes this critical point a Morse saddle (an elliptic point with $AC - B^2 > 0$ would only create or collapse a closed isola loop without exchanging connectivity between incoming and outgoing branches). At the observed organizers $A \neq 0$, setting $\zeta = \frac{|A|}{\sqrt{B^2 - AC}}\left(u + \frac{B}{A}t\right)$ and $\tau = t = \theta - \theta_A$ in Methods Eq. (10) gives the canonical fixed-dispersal sections

$$\zeta^2 - \tau^2 + \alpha(D_N - D_A) = 0, \qquad \alpha \neq 0, \tag{S40}$$

where $\alpha = 2a_D A/(B^2 - AC) \neq 0$ (with $\mathrm{sign}(\alpha) = \mathrm{sign}(a_D A)$ since $B^2 - AC > 0$) determines which side of $D_A$ carries the fold gap $\tau = \pm\sqrt{\alpha(D_N - D_A)}$ (at $\zeta = 0$): on the five-patch star ($k = 4$), $a_D < 0$ and $A < 0$ give $\alpha > 0$, so the fold gap opens for $D_N > D_A$; for $k \geq 7$, $A$ reverses sign to give $\alpha < 0$ and the fold gap shifts to $D_N < D_A$ (Section S5.5). On either side of this sign reversal, crossing $D_A$ exchanges the pairing of the two branch segments, whose stable and unstable sides are assigned using the complete Jacobian.

The regular equilibrium surface and the nondegenerate Hessian also give local structural stability of the equilibrium geometry. Under a sufficiently small smooth perturbation of the reaction–transport equations, the surface remains regular, and the implicit-function theorem continues the critical point of the restricted dispersal parameter. Its Hessian remains indefinite. Thus the branch pairing and square-root fold gap persist, with displaced coordinates and coefficients. This continuation result characterizes the local equilibrium surface; finite-rate ramping and noise-assisted escape introduce additional dynamical timescales discussed in the main text.

For the six-variable ordering $(N_h, N_H, N_L, R_h, R_H, R_L)$, normalized by $\|\xi\| = 1$, $p^\mathsf{T}\xi = 1$ and $p^\mathsf{T}w = 0$, independent analytic differentiation of the star equations gives

$$(a_D, A, B, C) \simeq (-1.84753815, -0.20853181, 4.80119095, -6.88770034), \qquad AC - B^2 \simeq -21.61513.$$

The organizer lies at $\theta_A \simeq 1.0001477479$. Its two nearby folds therefore obey

$$\theta_\pm = \theta_A \pm 0.18880736\sqrt{D_N - D_A} + O(D_N - D_A). \tag{S41}$$

The other nine eigenvalues of the complete star Jacobian have real parts at most $-0.0737489$. In particular, the critical direction is simple and the transverse leaf differences are stable.

The five-patch star has $D_A \simeq 0.130808835$, whereas the isolated hub and leaf exchange persistence limits at $D_C \simeq 0.148677$. The route change occurs on the intermediate pattern, whereas $D_C$ concerns the last surviving patches. Equation (S35) explains how the same two transport fields can balance differently in those two states; the dependence of both thresholds and of the local fold-gap orientation on hub degree $k$ is analysed in Section S5.5.

#### S5.4 Global necessity, cross-model universality and mechanism ablations

Whereas Eq. (S40) describes the local geometry around a given organizer $(D_A, \theta_A)$, global topological considerations explain why such a branch-exchange point must occur on $\mathcal{M} = \{x, \theta, D_N : \mathcal{F} = 0\}$ under fixed-$D_N$ level curves $D_N|_{\mathcal{M}}$, while full-system continuation determines its dynamical realization (transverse stability $\max \mathrm{Re}\, \lambda_{\text{other}} < 0$ and placement within the pattern-forming window $D_A < D_T$). Three coupled ingredients force the pairing of fixed-$D_N$ branches to switch across dispersal:

1. *Local cooperative bistability*: the homogeneous fold barrier creates disconnected high-mortality surviving branches dominated by competing neighboring patches ($H$ versus $L$, e.g. hub versus leaf in Figure 4 or patch B [$k_B = 8$] versus patch A [$k_A = 6$] in Figure 5), separated by an intervening competition saddle.

2. *Transport asymmetry reversal*: along an intermediate multi-peak pattern, adjacent patches of unequal degree ($\Delta k \neq 0$) satisfy Eq. (S35); weak $D_N$ favors the higher-degree patch through net resource

import, whereas stronger $D_N$ penalizes its excess emigration loss and reverses local advantage toward the lower-degree competitor. In homogeneous continuous media or on symmetric cycles ($\Delta k = 0$), this degree-contrast forcing vanishes identically and all single-patch surviving states share the same capacity, so degree-asymmetry-driven branch rerouting does not occur.

3. *Coupled intermediate competition*: because the onset trajectory enters on an intermediate multi-patch branch connected smoothly to the higher-degree survivor at small $D_N$ but to the lower-degree survivor at larger $D_N$, topologically disconnected high-mortality endpoints require the incoming branch to exchange partners across a nondegenerate index-1 saddle of $D_N|_{\mathcal{M}}$—namely the codimension-one Morse organizer $D_A$. Concretely, for any smooth two-field steady map $\mathcal{F}(x, \mu, D_u) = 0$ on a connected equilibrium sheet $\mathcal{M}_0$, if $\mathrm{rank}[\mathcal{F}_x\ \mathcal{F}_\mu] = 2M$ held along the entire incoming branch for every $D_u \in [D_1, D_2]$, the implicit-function theorem would deform the fixed-$D_u$ curve diffeomorphically and vary its post-competition endpoint continuously with $D_u$, contradicting disconnection between the $H$- and $L$-dominated branches. Thus $[\mathcal{F}_x\ \mathcal{F}_\mu]$ must drop rank at some $(x_*, \mu_A, D_A)$ with $D_A \in (D_1, D_2)$, yielding Methods Eq. (10) and Eq. (S40) under generic codimension-one nondegeneracy ($AC - B^2 < 0$).

The reconnection parameter $\mu_A$ (or $\theta_A$) marks where competing peaks lose coexistence along the patterned branch ($\mu_T(D_A) < \mu_A < \mu_{\mathrm{end}}^{\mathrm{max}}(D_A)$) rather than being pinned to the homogeneous fold $\mu_H$: it lies very near $\theta_H = 1$ on the quadratic five-patch star ($\theta_A \simeq 1.00015$), strictly below the homogeneous fold in the two-field SIS star ($r_A \simeq 3.371 < r_H \simeq 3.457$), and well into the postfold regime on the 36-patch geometric network ($\theta_* \simeq 1.200 > \theta_H = 1$). On arbitrary heterogeneous graphs, observing this rerouting along forward deterioration requires three dynamical conditions: (i) transport-bias reversal precedes linear Turing closure ($D_u^{\mathrm{bal}} < D_{u,T}$), (ii) pairwise degree contrast $\Delta k\, K(y_b - \bar{y})$ dominates external neighborhood differences $\bar{m}\, K(y_{b,i} - y_{b,j})$ without prior trajectory interception by bridge or third-party patches, and (iii) all remaining $2M - 1$ Jacobian modes are transversely stable ($\max \mathrm{Re}\, \lambda_{\mathrm{other}} < 0$).

Direct numerical continuation and full 10-variable forward ensembles on the five-patch star verify this prediction across all four distinct ecological and cross-domain kinetic realizations in Table S1 (Figure S3a):

| Model (5-patch star) | $D_A$ | $\theta_A$ or $r_A$ | $AC - B^2$ | $\max \mathrm{Re}\, \lambda_{\mathrm{other}}$ | $D_C$ | $D_T$ |
| --- | ---: | ---: | ---: | ---: | ---: | ---: |
| Quadratic ($P = RN^2$) | 0.130809 | 1.000148 | −21.615 | −0.0737 | 0.148677 | 0.333333 |
| Per-capita saturating ($a = 1$) | 0.071711 | 1.003214 | −12.081 | −0.0314 | 0.082437 | 0.224021 |
| Total-prod. saturating ($\beta = 0.5$) | 0.042352 | 0.828958 | −58.933 | −0.0085 | 0.046913 | 0.163334 |
| Two-field SIS ($r_H = 3.457$) | 0.107684 | 3.371410 | −0.385 | −0.0384 | 0.117999 | 0.306557 |

In every case the organizer satisfies $\max \mathrm{Re}\, \lambda_{\mathrm{other}} < 0$, $AC - B^2 < 0$ and $D_A < D_C < D_T$, and full-system forward ensembles (20 paired seeds per ratio) collapse onto a sharp $P_{\mathrm{hub}} : 1 \to 0$ drop across $D_N/D_A \in [0.992, 1.008]$ (dropping from 1.00 to 0.00, 0.00, 0.05 and 0.00, respectively, at $D_N/D_A = 1.008$).

Three controlled mechanism ablations on the quadratic five-patch star directly test the three theoretical ingredients (Figure S3b–d):

- *Ablation 1 (emigration asymmetry, $\gamma : 0 \to 1$)*: interpolating the population operator $L_N(\gamma) = [(1 - \gamma)\mathbb{I} + \gamma\, \mathrm{diag}(k_i)^{-1}]L$ continuously reduces the hub's excess emigration penalty while preserving homogeneous steady states ($L_N(\gamma)\mathbf{1} = 0$, $\theta_H = 1$). As $\gamma$ rises, $D_A(\gamma)$ shifts upward in agreement with paired forward brackets (0.1308 at $\gamma = 0$, 0.1583 at 0.25, 0.1993 at 0.50, 0.2652 at 0.75). Above $\gamma \simeq 0.91$, transverse eigenvalues turn positive ($\max \mathrm{Re}\, \lambda_{\mathrm{other}} > 0$), pushing the organizer beyond $D_T = 1/3$ to $D_A(1) = 0.3816$ while $D_C$ disappears completely (hub folds remain above leaf folds across $D_N \leq 0.15$), eliminating the stable hub-to-leaf reconnection route.

- *Ablation 2 (degree heterogeneity, $w : 0 \to 1$)*: adding weight $w$ to all six leaf–leaf links continuously contracts degree contrast $\Delta k = 3(1 - w)$ from the star ($w = 0$) to the complete graph $K_5$ ($w = 1$). As $\Delta k \to 0$, $D_A$ and $D_C$ descend monotonically ($0.1308 \to 0.0704$ and $0.1487 \to 0.0764$ by $w = 0.98$) while the transverse stability margin $-\max \mathrm{Re}\, \lambda_{\mathrm{other}}$ decays linearly from 0.0737 to exact permutation degeneracy (0.0000) at $K_5$, removing asymmetric degree-driven rerouting.

- *Ablation 3 (local cooperative fold barrier, $\alpha : 0 \to 1$)*: adding linear production $P(N, R) = R(\alpha N + N^2)$ (where $\alpha \geq 0$ here denotes the linear growth coefficient, distinct from the Morse orientation parameter in Eq. (S40)) shrinks the homogeneous fold excess $N_H = 1 - \alpha$ toward supercriticality at $\alpha = 1$. Both $D_T(\alpha)$ and $D_A(\alpha)$ decrease; the organizer loses transverse stability near $\alpha \simeq 0.76$ and exits the Turing onset window ($D_A > D_T$) near $\alpha \simeq 0.921$ ($D_A \simeq 0.070$) before the local fold barrier vanishes.

Direct coupling tests on minimal two-hub bridges (Hub 1 with $k = 5$ and Hub 2 with $k = 3$ fixed across bridge path distances $d = 1, 2, 3$) further show that direct coupling ($d = 1$) enables clean takeover from Hub 1 (20/20 at $D_N = 0.05$) to Hub 2 (20/20 at $D_N = 0.14$–$0.16$), whereas inserting bridge patches ($d = 2$) shields the intermediate pathway so bridge/leaf states intercept all trajectories (20/20) at $D_N = 0.14$–$0.16$. Consistently, deleting the direct link between patches A and B ($w_{AB} : 1 \to 0$) at $D_N = 0.10$ on the 36-patch geometric network drops patch B selection from 5/20 to 0/20, while competing neighbor patch 3 rises from 3/20 to 8/20 and continues redirecting trajectories away from patch A (18/20 redirected), agreeing with the active multi-competitor hierarchy in Figure S5c,d.

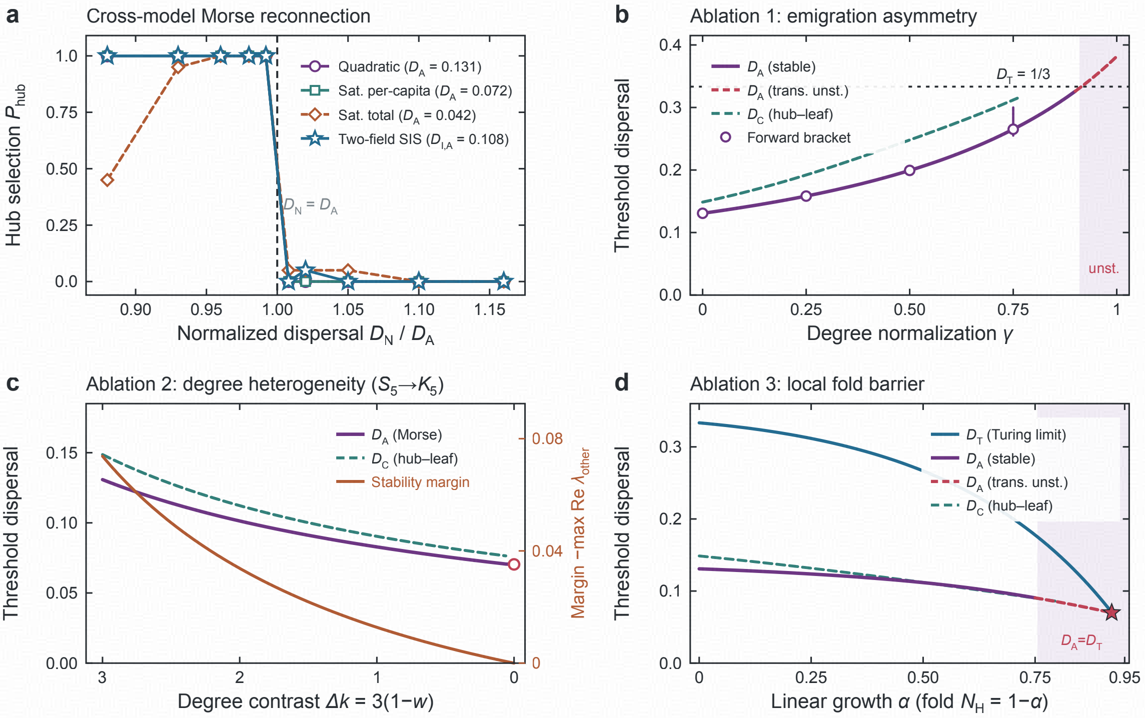

Figure S3: **Global necessity, cross-model universality and controlled mechanism ablations of Morse branch reconnection.** **a,** Hub selection probability $P_{\text{hub}}$ versus normalized dispersal $D_N/D_A$ across four distinct five-patch star systems: quadratic cooperation ($D_A = 0.130809$), per-capita saturating cooperation ($a = 1$, $D_A = 0.071711$), total-production saturating cooperation ($\beta = 0.5$, $D_A = 0.042352$) and two-field saturated-treatment SIS ($D_{I,A} = 0.107684$); 20 paired forward seeds per ratio collapse across $D_N/D_A = 1$ (dashed vertical line). **b,** Ablation 1: normalizing population emigration by patch degree, $L_N(\gamma) = [(1 - \gamma)\mathbb{I} + \gamma \operatorname{diag}(k_i)^{-1}]L$, shifts $D_A(\gamma)$ (purple curve matching open-circle forward brackets at $\gamma = 0, 0.25, 0.50, 0.75$) and $D_C(\gamma)$ (teal dashed) above $D_T = 1/3$ while destabilizing the organizer transversely ($\max \operatorname{Re} \lambda_{\text{other}} > 0$, dashed crimson curve in shaded region $\gamma \gtrsim 0.91$). **c,** Ablation 2: adding leaf–leaf link weight $w$ compresses degree contrast $\Delta k = 3(1 - w)$ toward the complete graph $K_5$, driving both $D_A$ and $D_C$ down while the transverse stability margin $-\max \operatorname{Re} \lambda_{\text{other}}$ (orange, right axis) vanishes linearly at exact symmetry ($\Delta k = 0$, crimson circle). **d,** Ablation 3: adding linear growth $P = R(\alpha N + N^2)$ shrinks the fold barrier $N_H = 1 - \alpha \to 0$, driving transverse instability ($\alpha \gtrsim 0.76$, shaded) and pushing $D_A(\alpha)$ outside the linear Turing onset curve $D_T(\alpha)$ (blue) at $\alpha \simeq 0.921$ (crimson star).

#### S5.5 Fold-gap orientation reversal and degree scaling on stars

Main Text Figure 4f compares stars with hub degree $k$ and $k$ degree-one leaves. Extending the bordered Morse continuation and complete-system persistence calculations across hub degrees yields the following summary:

| $k$ | $D_\times$ | $D_A$ | $A = p^{\mathsf{T}}\mathcal{F}_{xx}[\xi,\xi]$ | $\alpha$ | $D_C$ (full system) | $D_C^{\mathrm{lin}}$ |
| ---: | ---: | ---: | ---: | ---: | ---: | ---: |
| 3 | 0.129826 | 0.149274 | −0.2467 | +0.0245 | 0.154401 | 0.145072 |
| 4 | 0.113512 | 0.130809 | −0.2085 | +0.0356 | 0.148677 | 0.140914 |
| 5 | 0.100935 | 0.116388 | −0.1360 | +0.0349 | 0.143394 | 0.136988 |
| 6 | 0.090923 | 0.104802 | −0.0604 | +0.0213 | 0.138578 | 0.133333 |
| 7 | 0.082752 | 0.095286 | +0.0107 | −0.0049 | 0.134197 | 0.129947 |
| 8 | 0.075951 | 0.087328 | +0.0752 | −0.0430 | 0.130204 | 0.126810 |
| 10 | 0.065265 | 0.074770 | +0.1857 | −0.1518 | 0.123165 | 0.121195 |
| 12 | 0.057241 | 0.065311 | +0.2757 | −0.2982 | 0.116811 | 0.116317 |
| 15 | 0.048351 | 0.054820 | +0.3829 | −0.5749 | 0.108567 | 0.110079 |

Every continued organizer retains a simple zero eigenvalue and strictly negative remaining full-system eigenvalues ($\max \mathrm{Re}\,\lambda_{\mathrm{other}}$ strengthens from $-0.0537$ at $k = 3$ to $-0.1571$ at $k = 15$ and $-0.1655$ at $k = 20$). Here $D_C$ denotes the complete-system dispersal rate at which the stable single-hub equilibrium loses its persistence advantage over the single-leaf equilibrium (identical to the hub–leaf fold crossing for $k \leq 8$, and slightly below the fold crossing $0.123204, 0.117262, 0.109836$ at $k = 10, 12, 15$ because a Hopf destabilization precedes the hub fold; the rank-one single-source approximation gives 0.1625 at $k = 4$ and 0.1211 at $k = 15$). An independent 10,200-history forward ensemble on the 16-patch star ($k = 15$; 200 paired seeds across 51 dispersal rates $0 \leq D_N \leq 0.50$, all verified with full-system spectral abscissa $< -4.2 \times 10^{-5}$) directly confirms the separation: hub selection drops from 1 to 0 between $D_N = 0.05$ and 0.06, bracketing the continued organizer $D_A(15) \simeq 0.05482$ well below $D_C(15) \simeq 0.1086$.

**Mechanism of the fold-gap orientation reversal.** In the quadratic reduction (S40), the fixed-$D_N$ folds lie at $(\theta_\pm - \theta_A)^2 = \alpha(D_N - D_A)$ with $\alpha = 2a_D A/(B^2 - AC)$. Along the continued star organizer family, both the dispersal projection $a_D = p^{\mathsf{T}}\mathcal{F}_{D_N} < 0$ (from $-1.56$ at $k = 3$ to $-3.94$ at $k = 15$) and the saddle nondegeneracy $B^2 - AC > 0$ remain sign-definite. The sign reversal of $\alpha$ between $k = 6$ and $k = 7$ therefore arises solely because the quadratic state curvature $A(k) = p^{\mathsf{T}}\mathcal{F}_{xx}[\xi,\xi]$ crosses zero smoothly at $k_{\mathrm{rev}} \simeq 6.844$ (Figure S4a).

For the quadratic reaction term $R_c N_c^2$, the second directional derivative along the critical null mode $\xi$ decomposes across the three patch classes $c \in \{h, H, L\}$ (hub, $k - 1$ synchronized high leaves and one low leaf) as

$$A(k) = \sum_{c \in \{h,H,L\}} A_c, \qquad A_c = (p_{N,c} - p_{R,c})\Big( \underbrace{2R_c \xi_{N,c}^2}_{\text{Allee facilitation }(>0)} + \underbrace{4N_c \xi_{N,c}\xi_{R,c}}_{\text{resource depletion }(<0)} \Big). \tag{S42}$$

The leaf sum $A_H + A_L$ remains small and negative throughout ($-0.022$ to $-0.005$), so the reversal is governed by the hub term $A_h$, whose critical amplitude $\xi_{N,h}$ rises from 0.802 ($k = 3$) to 0.986 ($k = 15$) with strictly positive adjoint weight $p_{N,h} - p_{R,h} \in [0.64, 0.82]$. On the hub, positive cooperative facilitation $A_{\mathrm{hub}}^{\mathrm{Allee}} = (p_{N,h} - p_{R,h})\,2R_h \xi_{N,h}^2$ competes against negative local resource depletion $A_{\mathrm{hub}}^{\mathrm{res}} = (p_{N,h} - p_{R,h})\,4N_h \xi_{N,h}\xi_{R,h}$. Linearizing the hub resource steady state along $\xi$ gives

$$(1 + N_h^2 + k)\,\xi_{R,h} - (k - 1)\,\xi_{R,H} - \xi_{R,L} = -2R_h N_h\,\xi_{N,h}, \tag{S43}$$

showing that diffusive import from the $k$ connected leaves stiffly buffers the hub's local resource pool as $k$ increases. Consequently, the hub resource drawdown per unit population perturbation, $-\xi_{R,h}/\xi_{N,h}$, declines monotonically from 0.388 at $k = 3$ through the local balance threshold $R_h/(2N_h) \simeq 0.231$ at $k \simeq 6.60$ to 0.117 at $k = 15$ (Figure S4a). At small hub degree ($k \leq 6$), weak resource buffering allows local depletion to outweigh cooperative facilitation ($A < 0$, $\alpha > 0$); at larger degree ($k \geq 7$), $k$-leaf resource buffering weakens depletion until facilitation dominates ($A > 0$, $\alpha < 0$).

Geometrically, $A(k_{\mathrm{rev}}) = 0$ corresponds to a codimension-two degeneracy in which the steep asymptote of the Morse cross rotates through vertical ($\mathrm{d}\theta/\mathrm{d}u = 0$) and a nearby hysteresis cusp $(D_{\mathrm{cusp}}, \theta_{\mathrm{cusp}})$ on the fold locus passes through $(D_A, \theta_A)$: $D_{\mathrm{cusp}}$ lies above $D_A$ for $k \leq 6$ ($0.13279 > 0.13081$ at $k = 4$; $0.10482 > 0.10480$ at $k = 6$) and below $D_A$ for $k \geq 7$ ($0.08730 < 0.08733$ at $k = 8$; $0.05325 < 0.05482$ at $k = 15$). For $k \geq 7$, the local fold gap therefore opens on the hub-selected side $D_{\mathrm{cusp}} < D_N < D_A$: as mortality rises, the incoming branch encounters a right fold at $\theta_-$ and jumps upward onto the stable hub branch (Figure S4b, shown on the 16-patch star at $D_N = 0.0541 < D_A$). For $D_N > D_A$, the fold gap closes and the incoming branch descends smoothly onto the leaf branch while the stable hub branch remains detached above it (Figure S4c, $D_N = 0.0555 > D_A$). Crossing $D_A$ from below to above thus switches final-state selection from hub to leaf on both sides of $k_{\mathrm{rev}}$; only which side of $D_A$ exhibits the brief hysteresis jump reverses.

**Degree scaling across stars.** At $D_R = 1$, the onset-mode switch $D_\times(k)$ equates the quadratic-model Turing onset of the hub–leaf mode ($\lambda_{\max} = k + 1$) and the leaf-difference mode ($\lambda = 1$). Applying Vieta's relations to the onset polynomial $D_N \lambda^2 + [D_N(1 + u) - \theta]\lambda + \theta(u - 1) = 0$ along the upper homogeneous branch ($u = N^2 > 1$, $\theta = 2\sqrt{u}/(1 + u)$) yields the exact closed form

$$u_k = \frac{\sqrt{(k + 2)(k + 10)} - (k + 2)}{2}, \qquad D_\times(k) = \frac{2\sqrt{u_k}\,(u_k - 1)}{(1 + u_k)(k + 1)} \sim \frac{2\sqrt{2}}{3(k + 1)} \qquad (k \to \infty), \tag{S44}$$

which decays as $O(k^{-1})$. Extending the Morse continuation across two decades ($k = 3$ to $100$) confirms that $D_A(k)$ tracks $D_\times(k)$ tightly throughout, with $D_A/D_\times$ varying smoothly from 1.150 at $k = 3$ to 1.134 at $k = 15$ and 1.048 at $k = 100$ (Figure S4d). By contrast, the exact star resource-return entries $G_{hh} = 2/(k+2)$ and $G_{\ell\ell} = (k + 3)/[2(k + 2)]$ give $s_h = \sqrt{1 + k/2}$ and $s_\ell = \sqrt{2(k + 2)/(k + 3)}$, so the small-$D_N$ linearization yields

$$D_C^{\text{lin}}(k) = \frac{\sqrt{1 + k/2} - \sqrt{2(k + 2)/(k + 3)}}{k - 1} \sim \frac{1}{\sqrt{2k}} \qquad (k \to \infty). \tag{S45}$$

This linearized curve stays within 6% of the complete-system crossing $D_C(k)$ across $k = 3$–$20$ (and within 1.4% at $k = 15$; Figure S4d). Over moderate hub degrees ($k = 3$–$15$), because $\sqrt{1 + k/2}$ is still comparable to the $O(1)$ leaf baseline $\sqrt{2}$, $D_C(k)$ declines more shallowly than its large-$k$ $(2k)^{-1/2}$ asymptote, whereas $D_A(k)$ already follows the steeper $O(k^{-1})$ decay. The resulting inaccessible-hub wedge $D_A(k) < D_N < D_C(k)$ therefore widens steadily with hub degree, from $D_C - D_A = 0.0051$ at $k = 3$ to $0.0537$ at $k = 15$ ($D_C/D_A \simeq 2.0$).

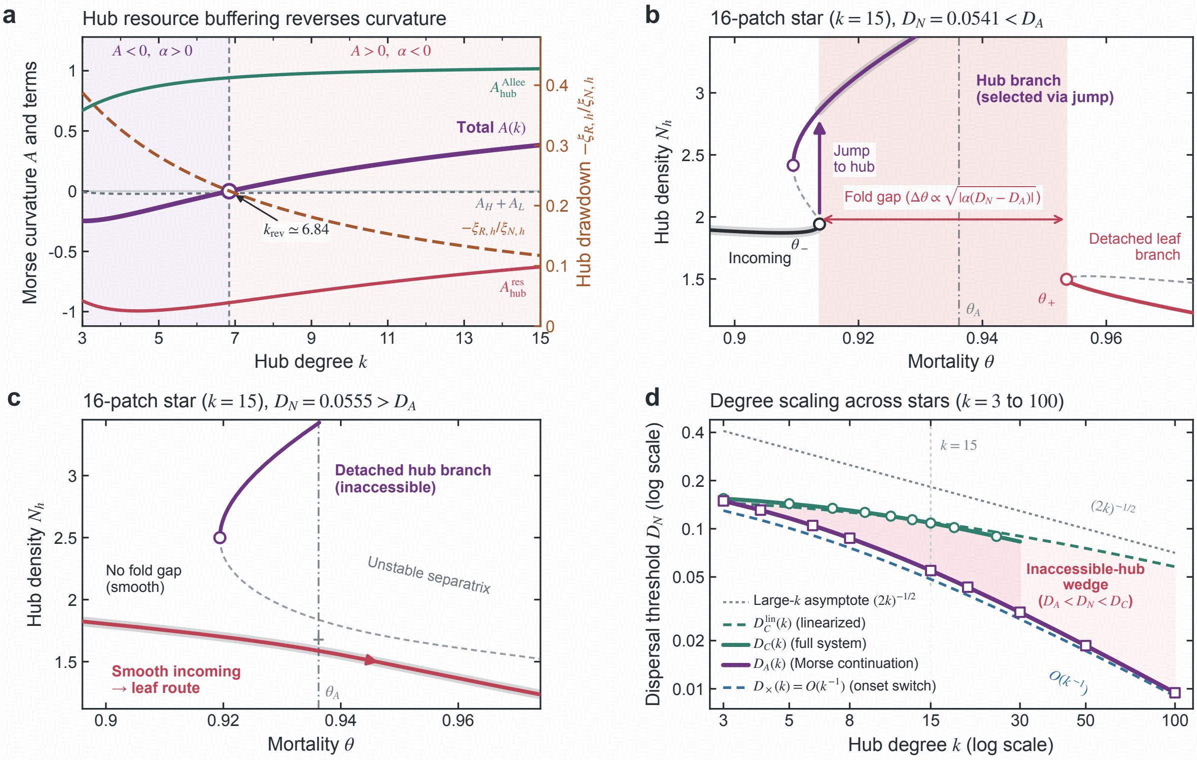

Figure S4: **Mechanism of the star fold-gap orientation reversal and degree scaling of selection thresholds.** **a,** Continuous continuation of the star Morse organizer across hub degree $k \in [3, 15]$ decomposes the quadratic state curvature $A(k) = p^{\mathsf{T}} \mathcal{F}_{xx}[\xi, \xi]$ (bold purple) into positive hub cooperative facilitation $A_{\text{hub}}^{\text{Allee}}$ (teal), negative hub local resource depletion $A_{\text{hub}}^{\text{res}}$ (crimson) and the small leaf remainder $A_H + A_L$ (grey dashed; Eq. (S42)). Diffusive resource import from $k$ connected leaves buffers hub resource fluctuations, reducing the hub drawdown ratio $-\xi_{R,h}/\xi_{N,h}$ (brown dashed, right axis) from 0.388 ($k = 3$) to 0.117 ($k = 15$) so facilitation overtakes depletion and $A(k)$ crosses zero at $k_{\text{rev}} \simeq 6.844$ (open circle), reversing the sign of $\alpha = 2a_D A/(B^2 - AC)$. **b,c,** Exact full-system fixed-$D_N$ equilibrium sections on the 16-patch star ($k = 15$, $D_A \simeq 0.05482$, $\theta_A \simeq 0.9362$, $\alpha \simeq -0.575$), illustrating the reversed orientation ($A > 0$, $\alpha < 0$): solid segments are full-system linearly stable, dashed curves are unstable, open circles mark folds and the grey halo marks the forward route. At $D_N = 0.0541 < D_A$ (**b**), the local fold gap ($\Delta\theta \propto \sqrt{|\alpha(D_N - D_A)|}$, shaded pink between $\theta_-$ and $\theta_+$) opens below $D_A$; the incoming branch folds at $\theta_-$ and jumps upward onto the stable hub branch (purple arrow), while the leaf branch sits detached to the right. At $D_N = 0.0555 > D_A$ (**c**), the fold gap closes and the incoming route descends smoothly onto the leaf branch (crimson arrow) beneath the detached, inaccessible hub branch. **d,** Log–log degree scaling across stars ($k = 3$ to $100$). Continued Morse organizers $D_A(k)$ (purple curve and open squares) track the exact $O(k^{-1})$ onset-mode switch $D_\times(k)$ (steel-blue dashed) across two decades ($D_A/D_\times \in [1.05, 1.15]$). Complete-system persistence crossovers $D_C(k)$ (teal solid and open circles, $k = 3$–$30$) closely follow the small-$D_N$ linearization $D_C^{\text{lin}}(k)$ (teal dashed), descending more shallowly than the large-$k$ asymptote $(2k)^{-1/2}$ (grey dotted) at moderate $k$ and steadily widening the inaccessible-hub wedge $D_A < D_N < D_C$ (pink shading).

### S6 Surviving-patch selection and spatial structure on a geometric network

The geometric network tests how unequal surviving capacities and local pattern transitions coexist without star symmetry. Terminal histories identify the last surviving patches selected, continuation identifies local changes in branch pairing, and the single-source theory predicts the selected surviving patch's spatial footprint.

The geometric graph used in Figure 5 is fixed throughout: 36 patches, 87 undirected unit-weight links and one common patch order. Positions are independent uniform samples in $[0, 1]^2$, generated by NumPy's PCG64 generator with seed 20261014. The connection radius is approximately 0.2111, defined exactly as 1.05 times the longest edge of the Euclidean minimum spanning tree. All pairs within that radius are connected. Distances determine link presence; each link then carries unit conductance. The degree range is one to ten. Patches are indexed 1–36 in one fixed order; to match the main text (Figure 5 and Methods), we designate index 33 ($k_A = 6$) as patch A and its directly linked hub neighbor, index 5 ($k_B = 8$), as patch B, while retaining numeric indices for auxiliary patches (including the degree-1 leaf patch 34 tested in Section S4 and Figure S2c and the degree-10 hub patch 36 dominating the $\lambda_{\max}$ mode in Section S2). Population dispersal takes eleven values $0, 0.05, \ldots, 0.5$; perturbation amplitudes are $10^{-5}, 10^{-4}, 10^{-3}, 10^{-2}, 10^{-1}$; each condition has ten histories. All histories begin on the exact upper homogeneous equilibrium at $\theta = 0.1$. Random seeds are paired across amplitudes for each dispersal rate.

At every new mortality value, either field $y$ is perturbed using independent $\xi_i$ uniform on $[-1, 1]$:

$$w_i = \xi_i - \frac{\sum_j y_j \xi_j}{\sum_j y_j}, \qquad v_i = \frac{w_i}{\max(1, \max_j |w_j|)}, \qquad y_i^+ = y_i(1 + \epsilon v_i). \tag{S46}$$

Then $\sum_i y_i^+ = \sum_i y_i$ and $|y_i^+ - y_i| \leq \epsilon y_i$. Population and resource are perturbed separately. The dynamics subsequently relax without further forcing at that mortality.

The first accepted stable patterned sample defines $(\theta_{\text{on}}, N^{\text{on}})$; the last accepted stable living sample defines $(\theta_{\text{end}}, N^{\text{end}})$. Of the 550 complete histories, 401 contain stable patterned samples. The measured relative length and similarity are

$$p = \frac{\theta_{\text{end}} - \theta_{\text{on}}}{\theta_{\text{end}}}, \qquad C_{\text{on,end}} = \frac{(N^{\text{on}} - \langle N \rangle^{\text{on}} \mathbf{1})^{\mathsf{T}} (N^{\text{end}} - \langle N \rangle^{\text{end}} \mathbf{1})}{\| N^{\text{on}} - \langle N \rangle^{\text{on}} \mathbf{1} \| \, \| N^{\text{end}} - \langle N \rangle^{\text{end}} \mathbf{1} \|}. \tag{S47}$$

The centering removes the homogeneous background population. Both vectors retain the same patch order.

Population contrast relative to neighbors supplies a complementary geometric description: $(LN)_i > 0$ means that patch $i$ lies above its neighbor mean. At a steady state with $D_N > 0$, its net production $R_i N_i^2 - \theta N_i = D_N (LN)_i$ is then positive. This relationship connects high-side patches with net population sources.

#### S6.1 Stable localized intervals and perturbation-dependent selection

The availability of a stable single-patch state, its robustness to perturbation amplitude and its causal selection by competitor removal are compared in Figure S5. The patch-A (index 33) interval extends furthest among the five continued branches, yet no sampled history selects it at $D_N = 0.1$ across four orders of magnitude in perturbation amplitude ($\epsilon = 10^{-5}$ to $10^{-1}$; Figure S5a,b), whereas at $D_N = 0.15$ selection occurs across all amplitudes. Similarly, an independent 3,600-trajectory fixed-onset experiment (100 paired perturbation directions across nine amplitudes from $10^{-5}$ to $10^{-1}$ at $D_N \in \{0.01, 0.1, 0.2, 0.3\}$) shows that larger initial kicks populate up to 19 distinct onset-stage attractors at $D_N = 0.3$ without removing the dynamical bypass along complete deterioration paths.

To test directly whether multi-patch competition causes the bypass of patch A at $D_N = 0.1$, we evaluate the local growth relief per unit population removed from each active competitor $j$ before patch A is lost, with resources re-equilibrating continuously via $H_R = (\mathbb{I} + L + \text{diag}(N^2))^{-1}$:

$$S_{A,j} = 2 N_A^2 (H_R)_{Aj} R_j N_j - D_N A_{Aj}.$$

In two representative histories that initially activate patch A but divert to patch B (Route A, last patch-A peak at $\theta = 1.19325$) or patch 3 (Route B, last patch-A peak at $\theta = 1.18325$), removing the highest-scoring competitor (patch 24 in Route A; patch 3 in Route B) unlocks patch A above tested thresholds ($\Delta N \in$

$[0.440, 0.881]$ and $[0.241, 0.482]$, respectively) and raises the persistence limit to $\theta_{\mathrm{end}} = 1.68575$ (Figure S5c,d). Matched equal-dose removals from the lowest-scoring active competitor (patch 26 and patch 17) leave the bypassed endpoints at 1.65075 and 1.67075 unchanged across all 26 paired trials.

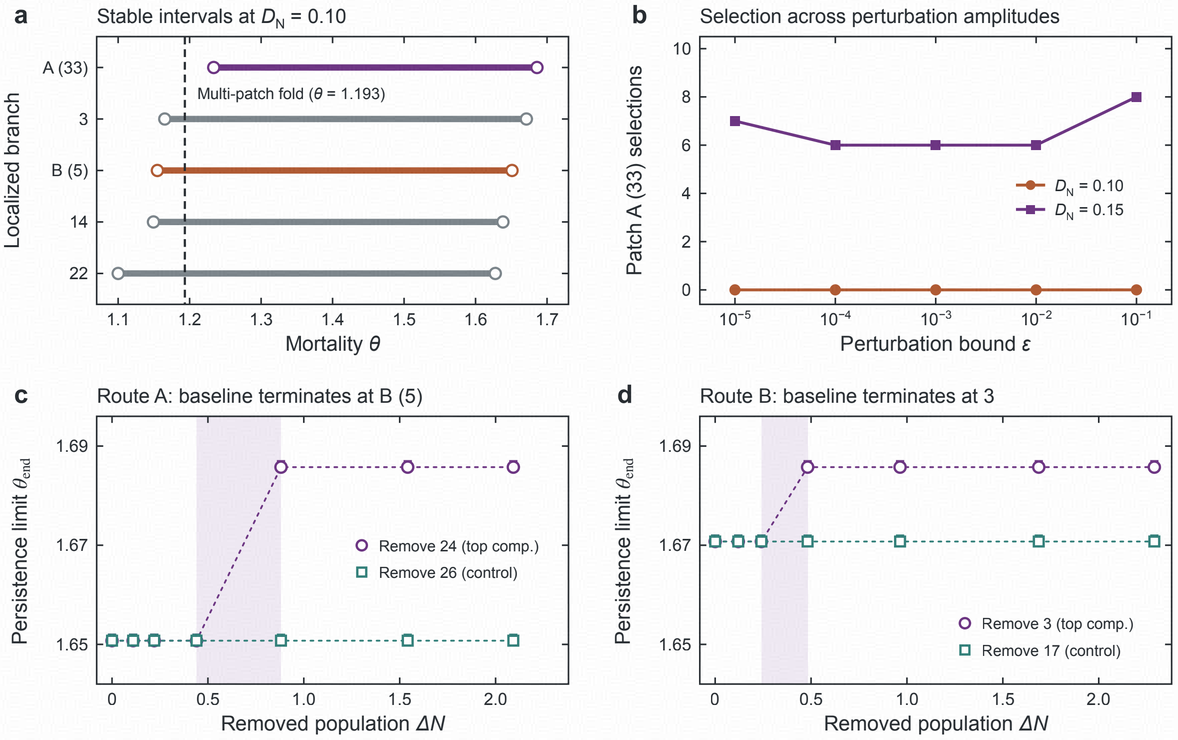

Figure S5: **Branch inaccessibility, perturbation robustness and causal competitor removal on the 36-patch geometric network.** **a,** Connected stable single-patch branch intervals at $D_N = 0.10$ for five continued source patches (patches A [33], 3, B [5], 14 and 22); open circles mark folds determined using the full 72-variable Jacobian. The dashed vertical line marks the multi-patch fold at $\theta \simeq 1.1933$, below the lower fold of the stable patch-A interval. **b,** Number of histories out of ten terminating at patch A (index 33) across five perturbation bounds $\epsilon \in [10^{-5}, 10^{-1}]$ at $D_N = 0.10$ and $0.15$, with seeds paired across amplitudes. **c,d,** Paired competitor-removal experiments before patch-A loss on Route A (c; unperturbed endpoint patch B at $\theta_{\mathrm{end}} = 1.65075$) and Route B (d; unperturbed endpoint patch 3 at $\theta_{\mathrm{end}} = 1.67075$). Removing the top-ranked competitor (patch 24 in c, patch 3 in d; purple circles) redirects both trajectories to patch A ($\theta_{\mathrm{end}} = 1.68575$) above the shaded tested threshold brackets, whereas equal-dose removal of the lowest-ranked control competitor (patch 26 in c, patch 17 in d; teal squares) leaves endpoints unchanged. Vertical bars span the collapse bracket to the next mortality step.

#### S6.2 Predicting a selected surviving patch's spatial footprint

The single-source theory predicts the terminal shape through the same resolvent that fixes its capacity. Conditional on the selected source patch $c$, define

$$\widehat{N}^{(c)} = (\widehat{\kappa}_c \mathbb{I} + D_N L)^{-1} e_c, \qquad P_0 = \mathbb{I} - \mathbf{1}\mathbf{1}^{\mathsf{T}}/M. \tag{S48}$$

An overall production amplitude cancels from the correlation. Therefore

$$\widehat{C}_{\mathrm{on,c}} = \frac{(P_0 N^{\mathrm{on}})^{\mathsf{T}} P_0 \widehat{N}^{(c)}}{\|P_0 N^{\mathrm{on}}\| \, \|P_0 \widehat{N}^{(c)}\|}. \tag{S49}$$

Both $\widehat{\kappa}_c$ and the profile follow from the graph and model parameters. Source-patch identity supplies the positional input selected by the history. At $D_N = 0$, $\widehat{N}^{(c)}$ is proportional to $e_c$, so the prediction reduces to

$$\widehat{C}_{\mathrm{on,c}} = \frac{N_c^{\mathrm{on}} - \langle N \rangle^{\mathrm{on}}}{\|P_0 N^{\mathrm{on}}\| \sqrt{1 - 1/M}}. \tag{S50}$$

Finite dispersal replaces this single-patch projection by a graph-wide return profile.

The profile also has a first-passage interpretation. At $D_N > 0$, set $u_j = \widehat{N}_j^{(c)}/\widehat{N}_c^{(c)}$ and $r = \widehat{\kappa}_c/D_N$. Away from the source patch, population balance gives

$$(k_j + r)u_j = \sum_{\ell \sim j} u_\ell, \qquad u_c = 1. \tag{S51}$$

Let $T_c$ be the first hitting time of $c$ for the continuous-time walk with generator $-L$. Conditioning on its first waiting time and jump gives the same equation for $\mathbb{E}_j[e^{-rT_c}]$; uniqueness of the Dirichlet problem therefore yields

$$\frac{\widehat{N}_j^{(c)}}{\widehat{N}_c^{(c)}} = \mathbb{E}_j[e^{-rT_c}]. \tag{S52}$$

This is the probability of reaching the source patch before an independent exponential death, after measuring time in population-transport units. For the normalized principal eigenvector $z$, the variational capacity and its derivative give

$$\frac{\mathrm{d}r}{\mathrm{d}D_N} = \frac{D_N\widehat{\kappa}_c' - \widehat{\kappa}_c}{D_N^2} = -\frac{\kappa_c^{(0)} z_c^2}{D_N^2} < 0.$$

Thus every background-to-source population ratio increases with dispersal along the single-source fold family. The graph spreads the surviving patch's footprint as its mortality limit falls. The total fold population follows from the same balance. Since $q_F$ is fixed along this family and $\mathbf{1}^\mathsf{T} H = \mathbf{1}^\mathsf{T}/\widehat{\kappa}_c$,

$$\sum_i N_{F,i} = \frac{q_F}{\widehat{\kappa}_c}, \qquad \frac{\mathrm{d}}{\mathrm{d}D_N} \sum_i N_{F,i} = -\frac{q_F\widehat{\kappa}_c'}{\widehat{\kappa}_c^2} > 0.$$

The family therefore carries more population at its fold while tolerating a lower mortality. Its regional mean is $\langle N_F \rangle = q_F/(M\widehat{\kappa}_c)$. When network size changes, both $q_F$ and $\widehat{\kappa}_c$ may change; localization alone does not imply a universal $M^{-1}$ law. For the quadratic model at $D_N = 0$, $\langle N_F \rangle = s_c/M$, giving $M^{-3/4}$ when $s_c \asymp M^{1/4}$. Thus the capacity to delay collapse and the capacity to maintain regional biomass are different properties of a surviving patch.

The spectral representation makes the role of position explicit. Write $a_\alpha = \phi_\alpha^\mathsf{T} P_0 N^{\mathrm{on}}$ and $b_\alpha(c) = \phi_\alpha(c)/(\widehat{\kappa}_c + D_N\lambda_\alpha)$ for $\alpha \geq 2$. Then

$$\widehat{C}_{\mathrm{on,c}} = \frac{\sum_{\alpha \geq 2} a_\alpha b_\alpha(c)}{\left(\sum_{\alpha \geq 2} a_\alpha^2\right)^{1/2}\left(\sum_{\alpha \geq 2} b_\alpha(c)^2\right)^{1/2}}. \tag{S53}$$

The onset amplitudes and the eigenvectors evaluated at the selected source patch determine the overlap. The return operator weights their spatial scales. If the onset consists of one signed mode $\phi_\beta$, its overlap reduces to the signed value $b_\beta(c)/\|b(c)\|$. Thus a mortality interval alone does not determine spatial resemblance.

There are 383 terminal histories with exactly one net population exporter (high-side patch), identified by $(LN)_c > 10^{-8}$. Across these cases, the centered single-source resolvent profile from Eq. (S49) closely matches the measured terminal spatial profile (mean correlation 0.9990) without fitted parameters, observed endpoint mortality or terminal amplitude. Conditional on the selected source patch, the centered onset–terminal overlap at positive dispersal (333 histories with $D_N > 0$) has mean absolute error 0.00568 ($r = 0.9976$, with maximum error 0.0167 near $D_N = 0.20$ where peripheral densities grow; including the 50 exact $D_N = 0$ delta-profile histories yields $r = 0.9994$ and mean absolute error 0.00494). Seventeen histories at $D_N = 0.3$ and one at $D_N = 0.4$ retain multiple net exporters and lie outside the single-source description.

At weak population dispersal, patch 36 carries approximately 77% of the squared weight of the largest-eigenvalue Laplacian mode. Near the final onset, the $\lambda_2$ mode instead concentrates on peripheral bottlenecks. This illustrates the spectral progression in Figure 2 on the same graph used for the localized reconnection.

At $D_N = 0.4$, one finite-perturbation history enters a stable pattern whose continuation ends in a simple fold at $\theta \simeq 0.999856$, or about $1.4 \times 10^{-4}$ below the homogeneous fold. The initial patterned population occupies a peripheral cluster of patches 11, 15, 17 and 26. The next observed transition is to collapse. At $D_N = 0.35$, all fifty histories select patch 34 at their end, with last living mortality near 1.04125. These histories illustrate distinct realized persistence outcomes within the same graph.

#### S6.3 Localized branch intervals and local Morse reconnection in Figure 5

In Figure 5b, the ten forward histories with perturbation amplitude $\epsilon = 10^{-5}$ at each displayed dispersal rate ($D_N = 0.05, 0.1, 0.2, 0.3$) are evaluated at shared mortality levels. Once a history reaches recorded collapse, it contributes zero to subsequent ensemble averages, keeping the denominator fixed at ten. The upper panel reports the ensemble mean of the within-history patch mean $\langle N\rangle = M^{-1}\sum_{i=1}^{M} N_i$, and the lower panel reports the ensemble mean of the within-history spatial standard deviation $\sigma_N = \left[M^{-1}\sum_{i=1}^{M}(N_i - \langle N\rangle)^2\right]^{1/2}$.

In Figure 5c, terminal states at each $D_N \in \{0, 0.05, 0.1, 0.15, 0.2, 0.25, 0.3, 0.35\}$ pool all five perturbation amplitudes (50 histories per $D_N$). The following counts resolve selection of patch A (index 33) by perturbation amplitude; each entry has ten histories and seeds are paired across amplitudes.

| Perturbation bound $\epsilon$ | $10^{-5}$ | $10^{-4}$ | $10^{-3}$ | $10^{-2}$ | $10^{-1}$ |
| --- | --- | --- | --- | --- | --- |
| Patch A (index 33) selected, $D_N = 0.10$ | 0 | 0 | 0 | 0 | 0 |
| Patch A (index 33) selected, $D_N = 0.15$ | 7 | 6 | 6 | 6 | 8 |

At $D_N = 0.10$ and $\epsilon = 0.1$, six histories select patch B (index 5), three select patch 22 and one selects patch 14. Patch A is therefore inaccessible across all five tested perturbation amplitudes (spanning four orders of magnitude), rather than only in the smallest-perturbation limit, under the paired quasistatic perturbation-and-relaxation protocol.

At $D_N = 0.1$, patch A (index 33, $k_A = 6$) has the highest single-source capacity prediction among all 36 patches ($\widehat{\kappa}_A = \widehat{\kappa}_{33} \simeq 1.6929$, followed by $\widehat{\kappa}_3 \simeq 1.6892$, $\widehat{\kappa}_{12} \simeq 1.6774$, $\widehat{\kappa}_B = \widehat{\kappa}_5 \simeq 1.6665$, $\widehat{\kappa}_{14} \simeq 1.6546$ and $\widehat{\kappa}_{22} \simeq 1.6366$). Pseudo-arclength continuation at $D_N = 0.1$ solves the population equilibrium equations after exact steady resource elimination, $R(N) = (\mathbb{I} + L + \mathrm{diag}(N^2))^{-1}(2\mathbf{1})$. The full $72 \times 72$ Jacobian determines stability, giving the connected single-patch stability intervals for five candidate source patches:

| Patch $c$ | Lower fold $\theta_{\mathrm{low}}$ | Upper fold $\theta_{\mathrm{high}}$ |
| --- | --- | --- |
| A (33) | 1.23372009 | 1.68592171 |
| 3 | 1.16520674 | 1.67109598 |
| B (5) | 1.15490589 | 1.65104868 |
| 14 | 1.14942009 | 1.63832292 |
| 22 | 1.10004106 | 1.62763513 |

Every point inside these intervals has a negative full-system spectral abscissa and a unique net exporter $(LN)_c > 0$. Along the representative forward history at $D_N = 0.1$ and $\epsilon = 10^{-5}$, the multi-patch branch containing a peak at patch A encounters a fold at $\theta \simeq 1.19331330$ (where the full Jacobian has a simple zero eigenvalue and all remaining 71 eigenvalues have real parts at most $-0.39365$) before the single-patch stability interval of patch A opens, then converges to the patch-B single-patch branch.

In Figure 5d,e, continuing the multi-patch fold family in the same population coordinates locates a saddle-type Morse organizer of the complete system at

$$D_* \simeq 0.1113065613, \qquad \theta_* \simeq 1.1996261132,$$

with $N_{A,*} = N_{33,*} \simeq 2.12005768$ and $N_{B,*} = N_{5,*} \simeq 2.40417679$ (equilibrium–nullvector–degeneracy residual $8.83 \times 10^{-12}$). The quoted organizer precision is retained because the displayed sections differ by only $10^{-8}$ in dispersal; rounded main-text coordinates should not be used to reconstruct them. At $(D_*, \theta_*)$, the complete Jacobian has a simple zero eigenvalue ($|\mu_{\mathrm{crit}}| \leq 1.53 \times 10^{-12}$) while all remaining 71 eigenvalues have real parts at most $-0.13741312$. For the geometric graph, we apply the reduction of Section S5 to the exact population equilibrium equation

$$\mathcal{G}(N, \theta, D_N) = R(N) \odot N^2 - \theta N - D_N L N = 0,$$

with $R(N)$ given by Eq. (S10). The right and left nullvectors $v, p$ of $\mathcal{G}_N$ have unit Euclidean norms. We choose the sign of $p$ so that $a_D = p^{\mathsf{T}}\mathcal{G}_{D_N} < 0$. The coordinate $u = v^{\mathsf{T}}(N - N_*)$ fixes the mortality tangent by $\mathcal{G}_N w = -\mathcal{G}_\theta$ and $v^{\mathsf{T}} w = 0$. The resulting dispersal projection and reduced Hessian in $(u, t)$, with $t = \theta - \theta_*$, are

$$a_D \simeq -5.16495230, \qquad H_{\mathrm{red}} \simeq \begin{pmatrix} -0.01382379 & 2.87553117 \\ 2.87553117 & -7.41039302 \end{pmatrix},$$

with determinant $\det H_{\mathrm{red}} \simeq -8.16623982 < 0$ and eigenvalues $-8.39676299$ and $0.97254619$. The unit critical population eigenvector $v$ has components $v_A = v_{33} \simeq -0.72882392$ and $v_B = v_5 \simeq 0.64712090$, so the directly linked pair $(A, B)$ (indices 33, 5) carries $v_A^2 + v_B^2 \simeq 0.949950$ (95.0%) of its squared norm with opposite signs.

Fixed-dispersal slices at $D_N = D_* \mp 10^{-8}$ are traced by fixing the critical coordinate $u$ and solving the exact population equilibrium equations for $N$ and $\theta$ (2,342 verified equilibria across the two sections). Resources are reconstructed, and the full Jacobian determines stability. At $D_N = D_* - 10^{-8}$ (Figure 5d), the stable branch carrying state 1 ($\delta N_A < 0, \delta N_B > 0$) continues smoothly across $\theta_*$; quasistatic forward integration to $\theta = 1.20$ maintains a multi-patch state in which the patch-B peak survives ($N_B \simeq 3.06034$, $N_A \simeq 0.82942$). At $D_N = D_* + 10^{-8}$ (Figure 5e), the reconnected branches form two folds at $\theta \simeq 1.1996122210$ ($N_A \simeq 2.121957$) and $\theta \simeq 1.1996385389$ ($N_A \simeq 2.117735$). Releasing the full 72-dimensional BDF solver past the lower fold by $\Delta\theta \in \{10^{-8}, 10^{-7}, 10^{-6}\}$ (relative tolerance $10^{-10}$, absolute tolerance $10^{-12}$, followed by Newton polishing) converges in all three cases to the same stable multi-patch state in which the patch-A peak survives ($N_A \simeq 3.100945$, $N_B \simeq 0.296454$, spectral abscissa $-0.199684$).

The shared mechanism is a degree-asymmetry-driven change in branch pairing that alters which population peak survives a transition. In both the star and the geometric graph, increasing dispersal across the organizer switches the intermediate branch from the higher-degree competitor to the lower-degree one (hub [$k = 4$] to leaf [$k = 1$] on the star; patch B [$k_B = 8$] to patch A [$k_A = 6$] on the geometric graph), diverting trajectories away from the more persistent hub on the star while retaining the patch-A peak above $D_*$ on the geometric network. Thus the highest-capacity surviving patch becomes inaccessible on whichever side of reconnection disagrees with the single-source capacity ranking. The geometric-network destinations are still multi-patch patterns, so further transitions determine their last surviving patch. Threshold ordering also depends on the connected states: Main Text Eq. (3) (Methods Eq. (9)) predicts equality of the patch-A and patch-B capacities at $D_N \simeq 0.08448$, below $D_*$, rather than the star ordering $D_A < D_C$. This crossing is a single-source estimate; the full-model calculations establish the stability ranking at $D_N = 0.1$ and the change in local peak selection near $D_*$.

### S7 Onset and postfold persistence thresholds

Let $\mathcal{S}$ be the set of parameter pairs admitting a fully stable nonuniform living equilibrium. The postfold persistence cutoff is

$$D_P = \sup\{D_N :\ \exists \theta > 1 \text{ with } (D_N, \theta) \in \mathcal{S}\}.$$

Figure 6 draws the simplest connected persistence regions for the two orderings of this threshold and $D_T$. If $D_P < D_T$, linear instability continues after the postfold persistence region ends. If $D_T < D_P$, postfold stable patterns remain after the homogeneous Turing onset ends. The diagram separates these boundaries from the paths that select particular attractors.

Early-warning signals can indicate approach to a critical transition [43]. A survival prediction also requires the attracting states available after that transition. In vegetation models, resolving spatial variation in grazing can turn gradual biomass decline into abrupt degradation at rainfall levels that otherwise support productive patterns [44]. The present thresholds resolve how population dispersal changes the onset of differentiation and the availability of living states beyond the homogeneous fold.

For the five-patch star, the Laplacian eigenvalues are $0, 1, 1, 1, 5$, so $D_T = 1/3$. At $D_N = 0.34$ and $\theta = 1.001$, an equilibrium has

$$N \simeq (0.35717645,\ 1.56673430,\ 0.10534092,\ 0.10534092,\ 0.10534092), \tag{S54}$$

$$R \simeq (1.59244506,\ 0.80644718,\ 1.78631144,\ 1.78631144,\ 1.78631144). \tag{S55}$$

The hub is the first entry. The full-precision state has maximum residual $8.33 \times 10^{-16}$ and full-system spectral abscissa approximately $-0.45369$, establishing $D_P \geq 0.34 > D_T$.

Figure S6 combines direct full-system demonstrations of both threshold orderings ($D_P < D_T$ and $D_T < D_P$) with the topology- and size-independent postfold ceiling derived below. On the ten-patch path ($D_T \simeq 0.477$), gradual deterioration at $D_N = 0.1$ crosses $\theta_H = 1$ onto a stable patterned fold at $\theta_{\text{end}}^{\text{branch}} \simeq 1.29916$, whereas at $D_N = 0.4$ (within the pre-fold Turing window) spatial modes grow transiently above $\theta_T \simeq 0.99997$ and immediately collapse below $\theta_H = 1$ (Figure S6a). Conversely, on the four-patch star ($D_T = 1/3$), continuing the complete leaf-dominated branch keeps its fold above $\theta_H = 1$ up to $D_N \simeq 0.36399$, exceeding both $D_T$ and the single-source approximation ($\widehat{D}_P \simeq 0.35941$, verified by 12 full-Jacobian-stable equilibria beyond $\theta_H = 1$; Figure S6c).

#### S7.1 An exact spectral bound on postfold persistence

In generalized vegetation–water models, sufficiently large diffusion can exclude nonconstant states [45]. For the quadratic graph system $P = RN^2$, $h = 2 - R$ and $D_R = 1$, transport imposes a bound on every nonzero

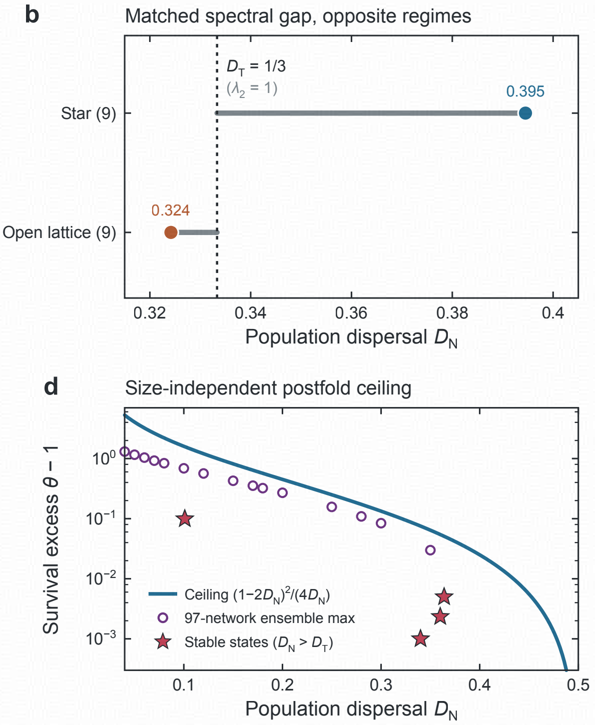

Figure S6: **Distinct pattern-formation and postfold-persistence boundaries and the quadratic-model survival ceiling.** **a,** Forward mean-population trajectories on the ten-patch path at $D_N = 0.1$ (blue: Turing onset at $\theta_T \simeq 0.938$ leads to survival up to the certified fold $\theta_{\text{end}}^{\text{branch}} \simeq 1.299$) and $D_N = 0.4$ (purple: transient spatial growth at $\theta \simeq 0.99997$ collapses prior to $\theta_H = 1$). **b,** Matched spectral gap ($\lambda_2 = 1$, $D_T = 1/3$, dotted line) placing predicted cutoffs on opposite sides of onset: $3 \times 3$ open lattice ($\widehat{D}_P \simeq 0.324 < D_T$) versus nine-patch star ($\widehat{D}_P \simeq 0.395 > D_T$). **c,** Four-patch star continuation showing the full leaf-dominated branch fold (blue solid curve; teal open circles mark 7 of the 12 full-Jacobian-stable postfold equilibria verified across $D_N \leq 0.36$) crossing $\theta_H = 1$ at $D_N \simeq 0.364$, exceeding both $D_T = 1/3$ and the single-source estimate $\widehat{D}_P \simeq 0.359$ (orange dashed). **d,** Topology- and size-independent quadratic-model survival bound $\theta - 1 < (1 - 2D_N)^2/(4D_N)$ from Eq. (S59) (blue curve), strictly bounding all observed maxima from the 97-network ensemble (purple open circles) as well as verified stable postfold equilibria beyond $D_T$ (crimson stars: 16-patch complete graph, four-patch, five-patch and nine-patch stars).

equilibrium, including unstable and multi-patch states. The complete steady balances show why adding habitats cannot produce unlimited survival gains at fixed positive population dispersal. From $N = Hq$, $R = 2\mathbf{1} - Gq$ and $q_i = R_i N_i^2$,

$$q^{\mathsf{T}} G q = \sum_i q_i (2 - R_i) = \sum_i N_i^2 (2R_i - R_i^2), \qquad q^{\mathsf{T}} H^2 q = \sum_i N_i^2.$$

Subtracting yields the exact identity

$$q^{\mathsf{T}} (H^2 - G) q = \sum_i N_i^2 (R_i - 1)^2 \geq 0. \tag{S56}$$

Both return operators are functions of $L$. In its orthonormal eigenbasis, the left side is

$$\sum_\alpha q_\alpha^2 \left[ \frac{1}{(\theta + D_N \lambda_\alpha)^2} - \frac{1}{1 + \lambda_\alpha} \right].$$

For $\theta > 1$, the homogeneous-mode coefficient is strictly negative, and $q_1 = M^{-1/2} \sum_i q_i > 0$. At least one nonuniform coefficient must therefore be positive. Every postfold equilibrium obeys

$$1 < \theta < \max_{\alpha \geq 2} \left[ \sqrt{1 + \lambda_\alpha} - D_N \lambda_\alpha \right]. \tag{S57}$$

Since $(\sqrt{1 + \lambda} - 1)/\lambda = (1 + \sqrt{1 + \lambda})^{-1}$ decreases with $\lambda$, the stable persistence cutoff satisfies

$$D_P \leq D_B \equiv \frac{1}{1 + \sqrt{1 + \lambda_2}} < \frac{1}{2}, \qquad D_T < D_B. \tag{S58}$$

At $D_N \geq D_B$, no nonzero equilibrium exists above the homogeneous fold. For $D_N \geq D_B$, Eq. (S56) at $\theta = 1$ also forces $R = \mathbf{1}$ and $N = \mathbf{1}$, so a nonuniform equilibrium cannot remain at that level. These conclusions use the complete steady equations.

Maximizing the bracket in Eq. (S57) over continuous $\lambda \geq 0$ gives the network-independent envelope $D_N + (4D_N)^{-1}$ for $0 < D_N < 1/2$. Thus

$$0 < \theta - 1 < \frac{(1 - 2D_N)^2}{4D_N}. \tag{S59}$$

The permitted postfold interval closes quadratically as $D_N \to 1/2$. At any fixed positive population dispersal, this mortality ceiling is independent of network size. The divergent zero-dispersal scale in Eq. (S30) is therefore a singular transport limit. For example, its width is less than 0.005556 at $D_N = 0.45$. The finite-graph upper bound is $D_B \simeq 0.491959$ on the geometric network and $D_B = \sqrt{2} - 1 \simeq 0.414214$ on the five-patch star.

The same identity quantifies the production contrast required for postfold persistence. Define $\bar{q} = M^{-1} \sum_i q_i$, $\mathrm{CV}(q)^2 = \|q - \bar{q}\mathbf{1}\|^2 / (M\bar{q}^2)$ and

$$w_{\max} = \max_{\alpha \geq 2} \left[ (\theta + D_N \lambda_\alpha)^{-2} - (1 + \lambda_\alpha)^{-1} \right] > 0.$$

Bounding the nonuniform spectral contribution by $w_{\max} \|q - \bar{q}\mathbf{1}\|^2$ gives

$$\frac{1 - \theta^{-2}}{w_{\max}} \leq \mathrm{CV}(q)^2 \leq M - 1. \tag{S60}$$

The upper bound uses $q_i \geq 0$. At fixed dispersal, the numerator of the lower bound increases with mortality while $w_{\max}$ decreases. Every postfold equilibrium therefore requires a minimum production contrast that rises with mortality, with finite network size limiting the contrast available. At zero population dispersal, the star's hub-only fold saturates both bounds.

#### S7.2 Comparing the two thresholds through transport returns

For comparison, the maximum single-source estimate has a uniquely defined crossing $\widehat{D}_P$ whenever its value at zero exceeds one. Its derivative at a simple crossing is nonzero by Eq. (S24). The capacity estimate consequently crosses the local-fold level to first order, while the spectral onset closes quadratically according to Eq. (S8). The two boundaries are determined by different graph quantities.

The ordering within this closure can be tested without continuation. Since $H_{cc}$ decreases strictly with mortality,

$$\widehat{\kappa}_c(D_N) > 1 \quad \Longleftrightarrow \quad s_c[(\mathbb{I} + D_N L)^{-1}]_{cc} > 1. \tag{S61}$$

Evaluating the right side at $D_T$ compares the single-source persistence cutoff with the final onset. In spectral form,

$$\widehat{D}_P > D_T \quad \Longleftrightarrow \quad \max_c \left[ s_c \sum_\alpha \frac{\phi_\alpha(c)^2}{1 + \lambda_\alpha/(2 + \lambda_2)} \right] > 1. \tag{S62}$$

The maximum is 0.952045 for the 36-patch geometric graph and 1.022896 for the five-patch star. Their predicted cutoffs are respectively $\widehat{D}_P = 0.399805$ and 0.372856. Thus the single-source calculation gives the two opposite orderings; the stable star state above establishes the second ordering in the complete reaction system.

The same criterion organizes the calculated examples in Figure 6 and the matched $\lambda_2 = 1$ comparison between the $3 \times 3$ open lattice and the nine-patch star:

| Network | $M$ | $\lambda_2$ | $D_T$ | $\widehat{D}_P$ | $D_B$ | $\max_c s_c[(\mathbb{I} + D_T L)^{-1}]_{cc}$ |
|---|---:|---:|---:|---:|---:|---:|
| Path | 16 | 0.038429 | 0.490574 | 0.346014 | 0.495286 | 0.934920 |
| Cycle | 16 | 0.152241 | 0.464632 | 0.309017 | 0.482294 | 0.884446 |
| Open lattice ($3 \times 3$) | 9 | 1.000000 | 0.333333 | 0.324181 | 0.414214 | 0.991609 |
| Star ($k = 8$) | 9 | 1.000000 | 0.333333 | 0.394519 | 0.414214 | 1.039391 |
| Complete | 16 | 16.000000 | 0.055556 | 0.146392 | 0.195194 | 1.629237 |

Although the $3 \times 3$ open lattice and nine-patch star share identical algebraic connectivity ($\lambda_2 = 1$, $D_T = 1/3$), their positional return weights place $\widehat{D}_P$ on opposite sides of $D_T$. On the two right-hand examples in Figure 6, Newton continuation with exact resource elimination further verifies complete-system stable equilibria beyond $D_T$ (red stars in Figure 6): on the nine-patch star at $(D_N, \theta) \simeq (0.363926, 1.004998)$ (residual $1.39 \times 10^{-15}$, full $18 \times 18$ Jacobian spectral abscissa $-0.42321$) and on the 16-patch complete graph at $(D_N, \theta) \simeq (0.100974, 1.099319)$ (residual $1.11 \times 10^{-14}$, full $32 \times 32$ Jacobian spectral abscissa $-0.02770$).

To make both the attractor geometry and the resulting forward dynamics concrete for all four networks in Main Text Figure 6, Figure S7 pairs each network's full-system bifurcation diagram at a representative edge dispersal rate (left subpanel, in the representation of Main Text Figure 4c,d) with the corresponding $M$-patch forward time evolution $N_i(t)$ immediately past destabilization (right subpanel, on the shared vertical density scale). On the 16-patch path and 16-patch cycle at $D_N = 0.37$ (Figure S7a,b), the linear Turing instability still occurs just before the uniform fold ($\theta_T \simeq 0.99980$ and 0.99990), yet because $\lambda_2 < 2$ renders the near-fold Turing bifurcation subcritical (Eq. (S65)) and the pattern folds cross $\theta_H = 1$ linearly while $1 - \theta_T$ closes quadratically, every stable front-snaking and two-peak branch has already folded strictly below $\theta_T$ across almost the entire $D_P < D_N < D_T$ window (terminal folds at $\theta \simeq 0.99580$ and 0.99792 at $D_N = 0.37$, leaving a shaded fold–onset gap in which extinction $N = 0$ is the sole remaining stable attractor at $\theta_T$; by continuity, a stable patterned branch still spans $\theta_T < \theta < \theta_{\text{fold}} < 1$ only inside a narrow band immediately above $D_P$, namely $D_N \in (0.3626, 0.3636)$ on the path and $D_N \in (0.3631, 0.3636)$ on the cycle). Stepping just past $\theta_T$ while still strictly below $\theta_H = 1$ ($\theta = 0.99985$ on the path; $\theta = 0.99993$ on the cycle) directly resolves the resulting transient pattern-formation mechanism: the 16 patch densities spontaneously break symmetry into a full-contrast spatial pattern ($\operatorname{ptp} N \simeq 1.34$ and 1.32, with high-density peaks reaching $N_i \simeq 1.35$ and 1.32 against depleted troughs near zero), and then collapse to $N = 0$ because no stable patterned branch persists at $\theta_T$. Conversely, on the nine-patch star at $D_N = 0.35$ and the 16-patch complete graph at $D_N = 0.10$ (Figure S7c,d), $D_N > D_T$ eliminates every linear Turing mode so stepping past $\theta_H = 1$ ($\theta = 1.001$) produces strictly uniform collapse ($\operatorname{ptp} N < 0.01$ throughout, zero pattern formation); nonetheless, detached finite-amplitude localized attractors remain full-Jacobian-stable well past $\theta_H = 1$, comprising three leaf-dominated branches on the star (1-leaf fold at $\theta \simeq 1.03675$, 2-leaf at 1.01739, 3-leaf at 1.00598) and a closed detached 1-peak isola on the complete graph spanning $\theta \in [0.8304, 1.4361]$ (stable between a Hopf boundary at $\theta \simeq 1.087$ and its saddle-node fold at $\theta \simeq 1.4361$, passing through the Figure 6 witness state).

#### S7.3 Finite amplitude at the final Turing onset

The local geometry of the final onset follows directly from the steady balances. Set $N = \mathbf{1} + \eta$, $R = \mathbf{1} + \rho$ and $\mu = \theta - 1$. Summing twice the population equation plus the resource equation eliminates all transport

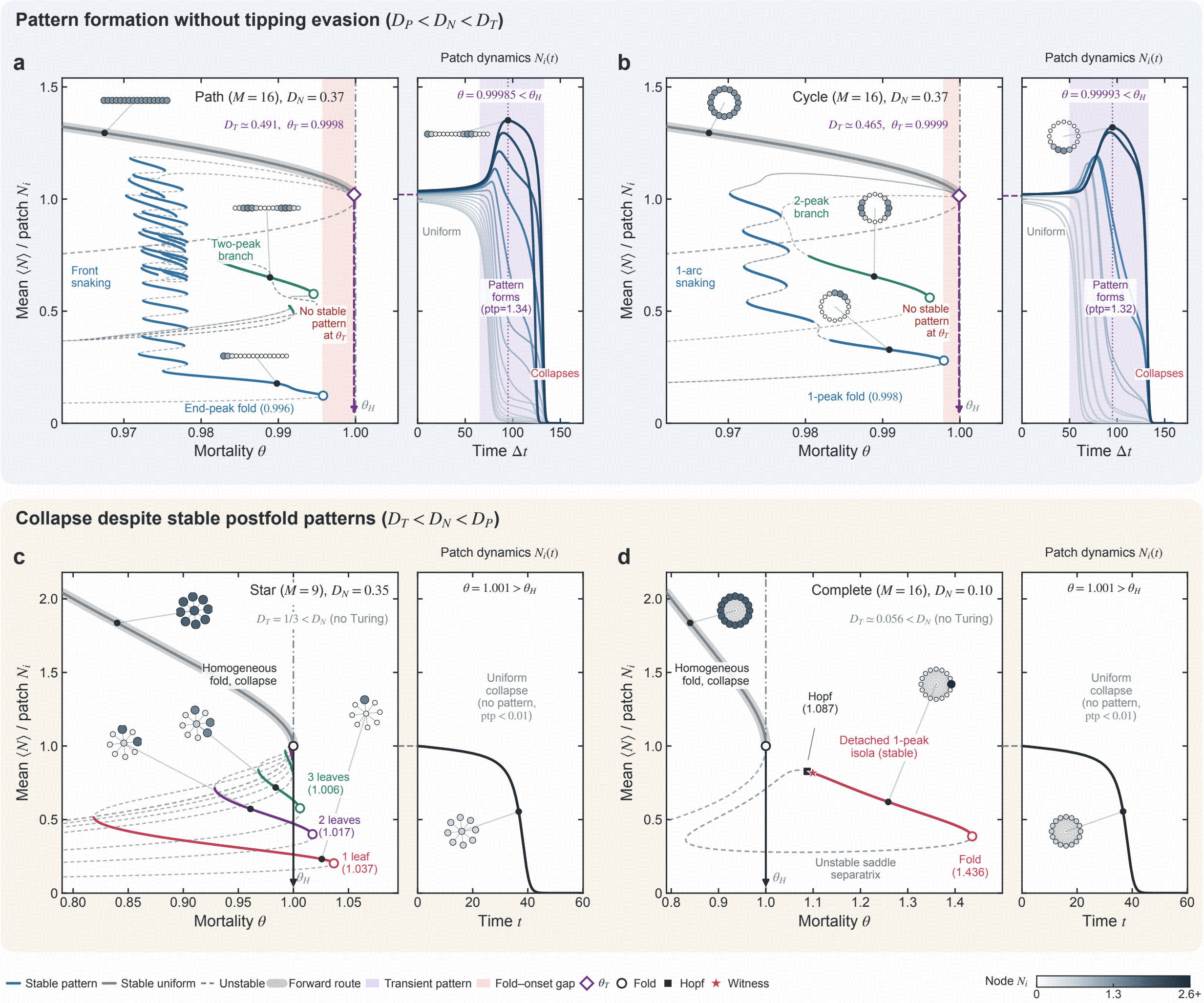

Figure S7: **Full-system bifurcation diagrams and paired forward patch dynamics at edge dispersal rates for the four canonical networks of Main Text Figure 6.** Each panel pairs the full-system bifurcation diagram ($\theta$ versus mean population $\langle N \rangle$, left) with the $M$-patch forward time course $N_i(t)$ immediately past destabilization (right, shared vertical scale). Solid coloured curves show full-Jacobian-stable patterned equilibria, solid grey curves show the stable uniform branch, dashed grey curves show unstable saddle or connecting branches, thick translucent grey bands and black arrows mark adiabatic deterioration from the uniform branch, vertical dash-dot lines mark $\theta_H = 1$, and node glyphs display equilibrium or instantaneous patch densities $N_i$ on the shared colorbar. **a,b,** Pattern formation without tipping evasion ($D_P < D_N < D_T$) on the 16-patch path (**a**, $D_N = 0.37$, $D_T \simeq 0.491$, $\theta_T \simeq 0.9998$) and 16-patch cycle (**b**, $D_N = 0.37$, $D_T \simeq 0.465$, $\theta_T \simeq 0.9999$). All continued snaking ladders (blue) and two-peak branches (teal) terminate at folds strictly left of $\theta_T$ (open coloured circles at $\theta \simeq 0.996$ and $0.998$), opening a shaded fold–onset gap (pink) in which extinction ($N = 0$) is the sole remaining stable attractor at $\theta_T$ (dashed purple collapse arrow). Because the near-fold Turing bifurcation is subcritical ($\lambda_2 < 2$), the resulting pattern formation across the bulk of $(D_P, D_T)$ is transient: right subpanels trace $N_i(t)$ at $\theta = 0.99985 < \theta_H$ (**a**) and $\theta = 0.99993 < \theta_H$ (**b**) from a $10^{-3}$ zero-sum perturbation of the uniform branch (dashed purple bridge), showing spontaneous differentiation into a full-contrast spatial pattern (lavender shading; peak-to-trough spread ptp $= 1.34$ and $1.32$; transient pattern glyphs at peak contrast) followed by collapse to $N = 0$ prior to $\theta_H$. **c,d,** Collapse despite stable postfold patterns ($D_T < D_N < D_P$) on the nine-patch star (**c**, $D_N = 0.35$, $D_T = 1/3$) and 16-patch complete graph (**d**, $D_N = 0.10$, $D_T \simeq 0.056$). Without linear Turing onset, stepping past $\theta_H = 1$ ($\theta = 1.001$, right subpanels) yields strictly uniform collapse (ptp $< 0.01$, all patch trajectories overlaid; uniform mid-collapse glyphs), even though stable finite-amplitude patterns survive past $\theta_H = 1$ behind unstable saddle separatrices: 1-, 2- and 3-leaf branches on the star (folds at $\theta \simeq 1.037$, $1.017$ and $1.006$) and a closed detached 1-peak isola on the complete graph stable from a Hopf bifurcation ($\theta \simeq 1.087$, black square) through the Figure 6 witness (crimson star) to its fold ($\theta \simeq 1.436$, open crimson circle). All equilibria have Newton residual $< 10^{-11}$ and full $2M \times 2M$ Jacobian stability certification.

terms and gives

$$2\mu \sum_i N_i = \sum_i \left(\eta_i^2 + 2\eta_i\rho_i + \eta_i^2\rho_i\right). \tag{S63}$$

Linearizing the exact resource solution in Eq. (S10) gives $\rho = -2(2\mathbb{I}+L)^{-1}\eta + O(\|\eta\|^2)$. Thus, for any nearby equilibrium,

$$2M(\theta - 1) = \eta^{\mathsf{T}}\left[\mathbb{I} - 4(2\mathbb{I}+L)^{-1}\right]\eta + O(\|\eta\|^3) = \sum_{\alpha=1}^{M} \frac{\lambda_\alpha - 2}{\lambda_\alpha + 2}\eta_\alpha^2 + O(\|\eta\|^3), \tag{S64}$$

where $\eta_\alpha = \phi_\alpha^{\mathsf{T}}\eta$ in an orthonormal Laplacian basis. This expansion connects the mortality displacement to the spatial scale of population contrast.

At $(D_N, \theta) = (D_T, 1)$, the linearized population equations after resource elimination have modal eigenvalues

$$\lambda_\alpha\left[(2 + \lambda_\alpha)^{-1} - D_T\right].$$

Only the homogeneous mode and the complete $\lambda_2$ eigenspace are critical. The complementary modes have invertible linear equations and are quadratic in the critical amplitudes. Let $a$ be the homogeneous-mode amplitude and $b$ the vector of amplitudes in that eigenspace. Equation (S64) reduces to

$$2M(\theta - 1) = -a^2 + \frac{\lambda_2 - 2}{\lambda_2 + 2}\|b\|^2 + O\left((|a| + \|b\|)^3\right). \tag{S65}$$

If $\lambda_2 < 2$, the quadratic form is negative definite. Consequently, every sufficiently small nontrivial equilibrium near the final Turing–fold point lies at $\theta < 1$. Postfold persistence at these dispersal rates is carried by finite-amplitude surviving states. The geometric network has $\lambda_2 \simeq 0.0664519$, and the five-patch star has $\lambda_2 = 1$, so both satisfy this condition. Finite-amplitude branches therefore supply the postfold surviving states in Figure 6b, whereas when patterned branches terminate below $\theta_H$—as along the peripheral-cluster trajectory on the geometric network at $D_N = 0.4$—differentiation occurs without postfold survival (Figure 6a).

Finally, we note the logical asymmetry in establishing the two threshold orderings. Demonstrating $D_T < D_P$ is an existential statement for which a single full-Jacobian-stable equilibrium at $D_N > D_T$ and $\theta > 1$ suffices; the Newton-certified witness states on the four-, five- and nine-patch stars and the 16-patch complete graph (maximum residuals $< 10^{-14}$) therefore strictly prove $D_T < D_P$. Establishing $D_P < D_T$ strictly is a universal exclusion statement requiring that no stable postfold equilibrium—including any detached multi-patch isola—exists at some $D_N < D_T$. While Eq. (S58) rigorously excludes all postfold equilibria for $D_N \geq D_B$, it always satisfies $D_T < D_B$. Inside $(0, D_T)$ on the 16-patch path ($D_T \simeq 0.4906$) and 16-patch cycle ($D_T \simeq 0.4646$), the ordering $D_P < D_T$ is supported by four concordant lines of evidence: (i) Eq. (S65) analytically proves subcriticality ($\lambda_2 < 2$), ruling out small-amplitude postfold equilibria near $(D_T, 1)$; (ii) the single-source criterion gives $\widehat{D}_P \simeq 0.346$ and $0.309$, well below $D_T$; (iii) full-system continuation of localized, two-peak and front-snaking branches places all tracked folds below $\theta_H = 1$ above $D_N \simeq 0.3636$, matching transient pattern formation and collapse in forward trajectories (Figure S7a,b); and (iv) multi-start Newton searches at $\theta = 1.0005$ using 500 structured and random initializations per dispersal rate (covering single-patch peaks, contiguous two- to eight-patch clusters, periodic multi-peak waves, perturbed uniform states and broad draws in $[0, 2.5]^{16}$; `FIG6_PATH_CYCLE_EXCLUSION_AUDIT.json`) recover 78/500 nontrivial (49/500 full-Jacobian-stable) postfold equilibria on the 16-patch path and 102/500 (63/500 stable) on the 16-patch cycle at $D_N = 0.355$, but 0/500 nontrivial equilibria (stable or unstable) on either graph across $D_N \in \{0.365, 0.370, 0.400, 0.450\}$. Together, these results directly establish pattern formation without tipping evasion under gradual deterioration and strongly support $D_P < D_T$, while noting that global exclusion of arbitrary uncontinued detached attractors below $D_B$ remains numerical rather than an exhaustive proof in $\mathbb{R}_+^{32}$.

### S8 Numerical methods and figure provenance

#### S8.1 Illustrative mortality steps in Figure 1

The time course uses 16 patches and 32 links, generated by preferential attachment from a five-patch complete seed with two new links per added patch and random seed 11. The transport rates are $D_N = 0.01$, $D_R = 1$. Mortality takes the values $0.45, 0.8, 1.2, 3.0$ on the intervals separated by $t = 0, 120, 420, 620, 740$. Initially, 16 evenly spaced population values in $[1, 6]$ are assigned by a permutation with seed 210921. Resources start at the conditional equilibrium in Eq. (S10). At $t = 140$, a zero-sum population pulse with seed 210922 has largest absolute component equal to 2.5% of the instantaneous population mean. Resources are unchanged by the pulse. Subsequent dynamics are deterministic. The well-mixed reference has the same initial means and input per patch.

The displayed time coordinate in each segment is

$$x = x_0 + (x_1 - x_0)\frac{\log[1 + (t - t_0)/\tau]}{\log[1 + (t_1 - t_0)/\tau]}.$$

The segment tuples $(t_0, t_1, x_0, x_1, \tau)$ are $(0, 120, 0, 135, 1.5)$, $(120, 140, 135, 180, 1.5)$, $(140, 260, 180, 310, 12)$, $(260, 420, 310, 435, 90)$, $(420, 620, 435, 545, 0.8)$ and $(620, 740, 545, 640, 0.02)$. This monotone transformation expands transient changes and compresses stationary intervals. The linear onset is $\theta_T = 0.62655513$. Separate continuation from the third-plateau state locates its terminal fold at $\theta_{\mathrm{end}}^{\mathrm{branch}} = 2.39907374$.

#### S8.2 Geometric-network ensemble

The geometric-network campaign uses mortality increments of 0.00125, with common additional near-onset points at large dispersal. Integration has relative tolerance $2 \times 10^{-9}$ and absolute tolerance $2 \times 10^{-11}$. A living state is accepted after its residual is below $10^{-9}$, its temporal tail is stationary and its full-system Jacobian is stable. The contrast threshold for a patterned state is $10^{-5}$. Collapse requires population components below $10^{-8}$ and resource within $10^{-7}$ of the empty equilibrium. The complete campaign has 550 resolved collapse endpoints. All raw state, perturbation and trajectory segments are retained. Stationarity and Jacobian stability separate an accepted equilibrium from long transient activity, a distinct source of persistence in ecological dynamics [46].

#### S8.3 Paired network measurements in Figures 2 and 3

The ensemble contains 96 distinct 16-patch synthetic graphs and one empirical 52-patch river graph (97 networks total). Preferential attachment supplies 40 graphs: ten realizations for each of $m = 2, 3, 4, 5$ links per new patch, starting from a five-patch complete graph. The Watts–Strogatz construction starts from a degree-four cycle and uses rewiring probabilities $0.01, 0.1, 0.5, 1$, with ten draws per probability. Merging repeated identical adjacencies gives 34 distinct graphs, including four at probability 0.01. The fixed-link Erdős–Rényi ensemble has ten graphs with 32 links, and the random-regular ensemble has ten degree-four graphs. Connected realizations are used throughout. Periodic and open $4 \times 4$ nearest-neighbor lattices complete the 16-patch set. The supplied graph records specify every realization's generation seed and adjacency.

The river graph is the 52-reach Bear Valley Creek component of the SSN2 dataset `MiddleFork04.ssn` (network 1). Its 51 connections join a reach to its immediate downstream reach. We represent them by symmetric unit links between equal-volume patches. The data come from the US Environmental Protection Agency's `SSN2` repository at commit `d454f61dc877cafc570434ee819ebe4285406766`.

Figures 2 and 3 draw on the paired ensemble of 97 networks. It contains 5,529 graph–dispersal settings, of which 4,075 across 57 dispersal rates have a resolved patterned endpoint and a paired observed onset (3,535 settings with one history and 540 with 2–60 histories, totaling 24,042 histories). The remaining settings contain 1,452 settings without an accepted pattern and two unresolved or censored settings. Main Text Figures 2c,d display the 2,004 paired settings spanning 25 representative dispersal rates, whereas Main Text Figure 3d and all ensemble averages include all 4,075 settings. Within each setting, onset is averaged over its paired histories and the endpoint is the largest last stable living mortality among those same histories. Mortality increments are 0.005 or 0.00125, with the increment and repetition count specified for each setting in the data. The displayed family summaries give equal weight to included graphs. The curves in Figure 2c average their analytical onsets, while those in Figure 2d average their observed endpoints. The observed-onset points in Figure 2c use the paired history averages defined above.

All 4,075 included settings have matching capacity calculations. Their maximum-capacity–endpoint Pearson correlation is 0.9946973, and the mean absolute difference is 0.030821. There are 4,029 included settings with an endpoint above the homogeneous fold and 46 at or below it. The latter occur among the larger population dispersal values in the ensemble.

Figure 3b includes every patch of these 97 graphs. It plots $1 - G_{cc}$ and $1 - F_c(\widehat{\kappa}_c)$, with the latter evaluated at $D_N = 0.01, 0.1, 0.3$. Figure 3c uses the preferential-attachment example also shown in Figure 2a,b: 16 patches, 65 links and degree range 5–12. The graph grows from a five-patch complete graph, adding five links per new patch, with generation seed 2653745730. The displayed capacity envelope is the maximum over all 16 focal-patch positions; circles mark changes in the winning patch's degree.

The size series in Figure 2e,f samples 42 graph–dispersal settings with ten histories each. Preferential attachment adds two links per new patch to a five-patch complete seed, with degree-proportional attachment. One growth realization (seed 20276866) gives nested graphs at $M = 16, 32, 64, 128, 256, 512, 1024$. Open square lattices have side lengths $4, 6, 8, 12, 16, 24, 32$. Each graph is sampled at $D_N = 0, 0.01, 0.1$ with $D_R = 1$. Histories start at $\min(0.2, 0.75\theta_T)$ on the upper homogeneous branch. Mortality steps are 0.025, with terminal brackets refined to width at most 0.00125. Relative perturbations have amplitude $10^{-5}$. BDF uses relative and absolute tolerances $2 \times 10^{-8}$ and $2 \times 10^{-10}$, with maximum dwell time $2 \times 10^5$. All 420 histories have a collapse bracket and a stable last living state. Symbols and lines show mean onset-bracket midpoints or mean endpoints; bars span the minimum and maximum across ten histories. Network size is $M$.

#### S8.4 Branch diagrams, forward histories and phase thresholds in Figures 4 and 6

Figure 4a,b compares the stable-pattern atlas of the 16-patch cycle with the five-patch star at $D_N = 0.07$ (where 4/4 cycle histories reach a two-peak branch fold and 8/16 star histories select the hub surviving patch). Star branches use symmetry-reduced continuation, full-Jacobian stability, and the reconnection conditions in Section S5. The paired forward trajectories in Figure 4c,d at $D_N = 0.130$ and $0.131$ use seed 51001, mortality steps 0.0005, BDF integration with relative and absolute tolerances $2 \times 10^{-9}$ and $2 \times 10^{-11}$, and maximum dwell time $2 \times 10^6$, yielding shared observed onset brackets $[0.9775, 0.978]$ and terminal brackets $[1.2385, 1.239]$ (hub route) and $[1.187, 1.1875]$ (leaf route); independent equilibrium continuation supplies the paired branches.

The hub-selection probability $P_{\text{hub}}$ in Figure 4e is evaluated from a uniform equal-sample campaign of 600 complete forward histories: 30 independent random seeds at each of the 20 dispersal rates $D_N \in \{0.04, 0.07, 0.10, 0.115, 0.120, 0.124, 0.126, 0.128, 0.130, 0.131, 0.132, 0.134, 0.136, 0.140, 0.148, 0.150, 0.160, 0.180, 0.200, 0.240\}$, with seeds paired across $D_N$. Every history starts at $\theta = 0.202$, uses uniform mortality steps 0.0005, applies bounded relative perturbations of amplitude $10^{-5}$ in each field via the weighted zero-mean construction of Section S6, and uses identical convergence criteria (relative tolerance $2 \times 10^{-9}$, absolute tolerance $2 \times 10^{-11}$). A converged living state is classified as patterned when $(\max_i N_i - \min_i N_i)/\langle N \rangle > 10^{-3}$, and the last surviving patch is the patch with largest production $R_i N_i^2$ at the last converged living state. At $D_N = 0.04, 0.07, 0.10$ (below $D_\times$), the hub counts are 13/30, 15/30 and 11/30, consistent with the 0.5 weak-dispersal benchmark. Across all six slices in $0.115 \leq D_N \leq 0.130$ ($D_\times < D_N < D_A$), 30/30 histories select the hub. Across all eleven slices in $0.131 \leq D_N \leq 0.240$ ($D_N > D_A$), 0/30 histories select the hub. Error bars in Figure 4e report pointwise 95% Wilson confidence intervals; the route threshold $D_A$ and hub–leaf persistence crossing $D_C$ in Figure 4e,f are located independently by equilibrium continuation. Main Text Figure 6 evaluates the exact onset envelope, maximum single-source capacity and postfold persistence thresholds reported in Section S7, with full-system red-star equilibria verified by Newton continuation and full-Jacobian stability.

#### S8.5 Supplementary evidence displays

Figure S1 plots full-system forward trajectories beyond the homogeneous fold for per-capita saturating cooperation, two-field FitzHugh–Nagumo and two-field saturated-treatment SIS kinetics (Table S1). Figure S2 combines the 376 certified full-system fold audits across the 97-network ensemble, the ten-patch path and four-patch star out-of-cohort checks, and the weak-dispersal second-order departure of Eq. (S28). Figure S3 plots the cross-model five-patch star collapse across quadratic, saturating ecological and two-field SIS kinetics alongside the three continuous mechanism ablations archived in `MORSE_UNIVERSALITY_ABLATIONS.json`. Figure S4 plots the continuous star Morse organizer sweep ($k \in [3, 15]$ and integer continuation to $k = 100$), the patch-class curvature decomposition of $A(k)$, the exact fixed-$D_N$ equilibrium sections of the 16-patch star ($k = 15$) at $D_N = 0.0541$ and $0.0555$, and the complete-system versus linearized degree-scaling curves archived in `STAR_ORIENTATION_REVERSAL.json` (maximum organizer residual $< 10^{-11}$, full $2(k+1) \times 2(k+1)$ Jacobian stability certification via reduced plus transverse leaf-difference blocks). Figure S5 integrates the five continued single-patch intervals, the 550-history geometric-network endpoint ledger and the 26 matched-dose competitor-removal trajectories on Routes A and B. Section S6 evaluates the 383 single-patch terminal profiles identified within the 401 patterned histories, with identical patch order for observed and predicted vectors. Figure S6 combines the ten-patch path contrast, the matched $\lambda_2 = 1$ regime comparison, full-system four-patch star continuation with 12 verified stable states, and the quadratic-model postfold ceiling overlaid with ensemble maxima and verified equilibria beyond $D_T$. Figure S7 pairs the complete edge-$D_N$ bifurcation diagrams of the four Main Text Figure 6 topologies (16-patch path and cycle at $D_N = 0.37$; nine-patch star at $D_N = 0.35$; 16-patch complete graph at $D_N = 0.10$) with $M$-patch forward BDF trajectories immediately past destabilization ($\theta = 0.99985$, $0.99993$ and $1.001$, zero-sum relative perturbation $10^{-3}$), computed by pseudo-arclength Newton continuation with exact resource elimination (maximum residual $9.36 \times 10^{-12}$) and full $2M \times 2M$ Jacobian stability classification (`FIG6_EDGE_BIFURCATIONS.json`), complemented by the 500-seed multi-start Newton exclusion audit on the 16-patch path and cycle (`FIG6_PATH_CYCLE_EXCLUSION_AUDIT.json`). Figure S8 plots all archived postfold and localized prefold endpoints across individual representatives of all nine network classes using data from the 97-network sweep, the dense trajectory cohort ($D_N = 0.01, 0.03, 0.1, 0.2$), the 36-patch geometric-network ensemble and the five-patch star cohort (`HISTORY_INPUTS.json`), together with each graph's *a priori* capacity curve $\widehat{\kappa}_{\max}(D_N)$. Figure S9 aggregates the source-patch fraction $n_s/M$ and effective production fraction $M_{\mathrm{eff}}/M$ across all resolved patterned endpoints of each family, separating localized prefold patterns ($M_{\mathrm{eff}}/M < 0.6$) from weak-modulation collapses near $D_T$. Figure S10 plots the 420-history size-scaling archive ($M = 16$–$1{,}024$), a Newton-polished $24 \times 24$ open-grid equilibrium at $D_N = 0.01$ and $\theta = 1.936$ (residual $1.33 \times 10^{-15}$), and archived single-source versus $K_4$-clique endpoints at $D_N = 0.30$ on the 36-patch geometric network. All geometric-network history panels retain the perturbation-and-relaxation protocol defined in Section S6, with the same graph, patch order and seed assignments.

### S9 Single-patch dominance and multi-patch terminal states

#### S9.1 Individual-network trajectory envelopes versus single-source theory

The single-source fold eigenproblem Eq. (S16) and quadratic variational form (Methods Eq. (9)) define an *a priori* structural survival capacity $\widehat{\kappa}_c(D_N)$ determined solely by local kinetics and graph topology. Comparing each network's exact theoretical envelope $\widehat{\kappa}_{\max}(D_N) = \max_c \widehat{\kappa}_c(D_N)$ against every resolved trajectory on representative realizations from all nine network classes confirms this benchmark without parameter fitting (Figure S8). Across all 4,075 included graph–dispersal settings of the 97-network ensemble, the observed terminal mortality strictly obeys $\theta_{\mathrm{end}} \leq \widehat{\kappa}_{\max}(D_N)$ everywhere below $D_N = 0.25$ (zero exceedances above numerical step tolerance). Trajectories that terminate below $\widehat{\kappa}_{\max}(D_N)$ mark diverted paths ending on lower-capacity patches (unused capacity), illustrated directly by two coexisting branches on the five-patch star below and across its Morse reconnection at $D_A \simeq 0.131$ (Figure S8i) and by lower-branch endpoints on the heterogeneous random networks and the open $4 \times 4$ grid (Figure S8a–c,f).

#### S9.2 Surviving patch fractions across network families and dispersal

Tracking both the fraction of net-exporting patches $n_s/M$ (where $(LN)_i > 10^{-8}$) and the effective production fraction $M_{\mathrm{eff}}/M = (\sum_i q_i)^2/(M \sum_i q_i^2)$ across all resolved patterned trajectories resolves when trajectories converge to a single refuge before collapse (Figure S9). Across all 5,540 resolved postfold histories in the 97-network ensemble, 87.9% (4,870/5,540) end with exactly one net exporter ($n_s = 1$), rising above 96% for weak and moderate dispersal ($D_N < 0.15$) and reaching 99.6% on BA networks (1,449/1,455), 96.3% on ER (439/456), 95.8% on the 36-patch spatial RGG (383/400) and 100.0% on the five-patch star (179/179). Even at the weak-dispersal multi-patch outlier regimes, postfold multi-source terminals appear primarily in regular or symmetric lattices and close-to-ring WS topologies where symmetry pairs nodes with identical fold thresholds, before rising across families for strong dispersal ($D_N \geq 0.25$). Excluding weakly modulated near-homogeneous collapses immediately below $\theta_H$ near $D_N \approx D_T$ ($M_{\mathrm{eff}}/M \geq 0.75$), all remaining genuinely localized prefold collapses (29/29 in the 97-network sweep plus 1/1 at $D_N = 0.40$ on the RGG) remain multi-source.

#### S9.3 Two physical mechanisms sustaining multi-patch terminal states

Where multi-patch terminal states persist, they arise through two distinct physical mechanisms that preserve the accuracy of the single-source survival scale (Figure S10). First, on growing open square grids ($M = 16$ to $1{,}024$), the resource screening length of Eq. (S10) remains finite ($\ell_R = \sqrt{D_R/1} = 1$), so separated peaks spaced beyond $\ell_R$ become exponentially decoupled. While growing BA networks remain 100% single-patch across all 210 histories up to $M = 1{,}024$, the mean number of active peaks before collapse on open

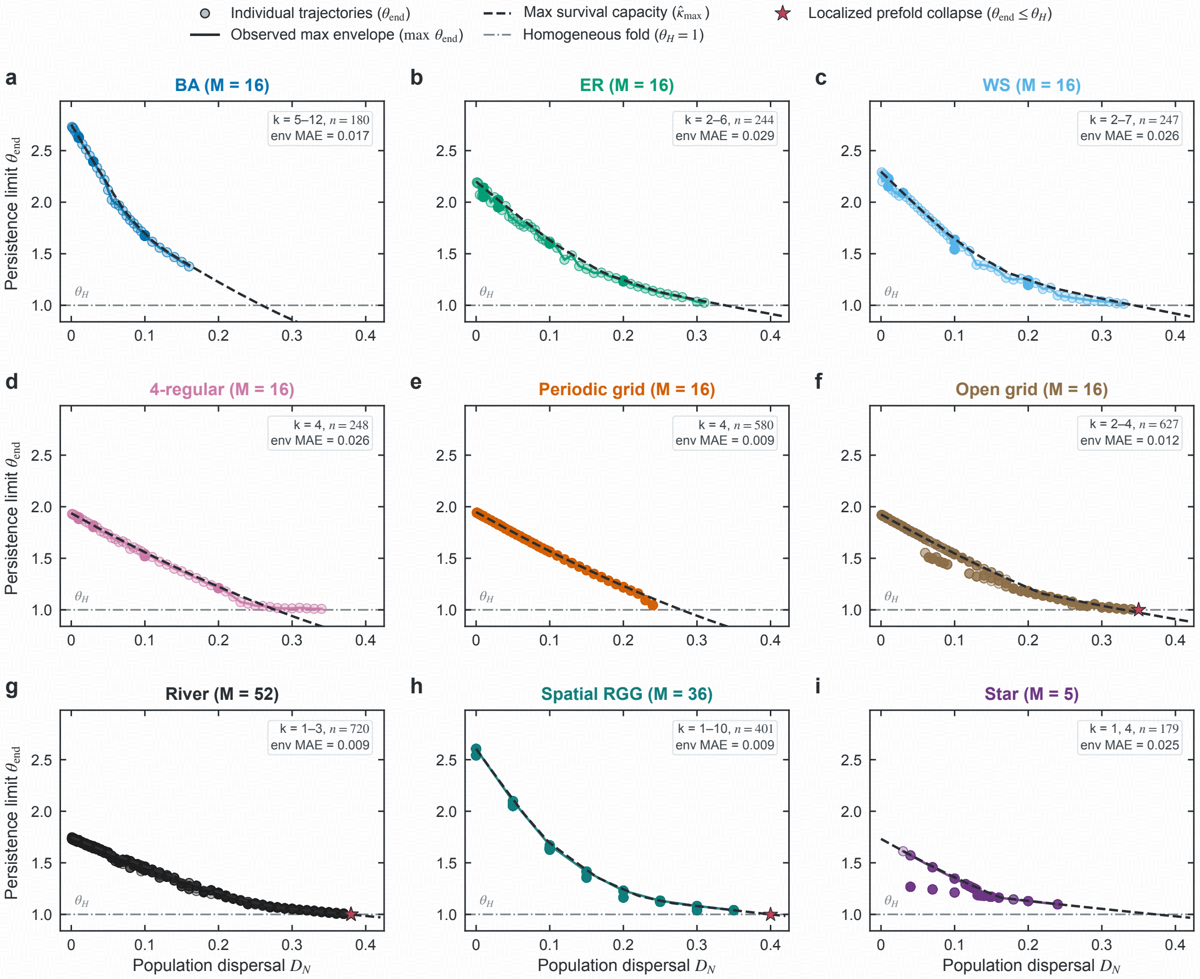

Figure S8: **Individual-network persistence-limit trajectories versus the *a priori* survival capacity prediction across nine network classes.** Each panel shows a single concrete network realization: all archived postfold endpoints $\theta_{\text{end}}$ (colored circles), the observed per-dispersal maximum envelope (colored solid line) and that network's *a priori* single-source maximum capacity curve $\widehat{\kappa}_{\max}(D_N)$ (black dashed line) versus linear population dispersal $D_N$. Crimson stars mark genuinely localized prefold collapses ($\theta_{\text{end}} \leq \theta_H = 1$, $M_{\text{eff}}/M < 0.6$); grey dash-dot lines mark $\theta_H = 1$. **a,** Barabási–Albert (BA) network ($M = 16$, $k = 5$–$12$, $n = 180$, envelope MAE = 0.017). **b,** Erdős–Rényi (ER) network ($M = 16$, $k = 2$–$6$, $n = 244$, MAE = 0.029). **c,** Watts–Strogatz (WS) network ($M = 16$, $k = 2$–$7$, $n = 247$, MAE = 0.026). **d,** Random 4-regular network ($M = 16$, $k = 4$, $n = 248$, MAE = 0.026). **e,** Periodic $4 \times 4$ grid ($M = 16$, $k = 4$, $n = 580$, MAE = 0.009). **f,** Open $4 \times 4$ grid ($M = 16$, $k = 2$–$4$, $n = 627$, MAE = 0.012). **g,** Bear Valley dendritic river network ($M = 52$, $k = 1$–$3$, $n = 720$, MAE = 0.009). **h,** Spatial random geometric graph from Main Text Fig. 5 ($M = 36$, $k = 1$–$10$, $n = 401$, MAE = 0.009). **i,** Five-patch star from Main Text Fig. 4 ($M = 5$, $k = 1, 4$, $n = 179$, MAE = 0.025), displaying both hub- and leaf-localized branches and the abrupt Morse drop across $D_A \simeq 0.131$.

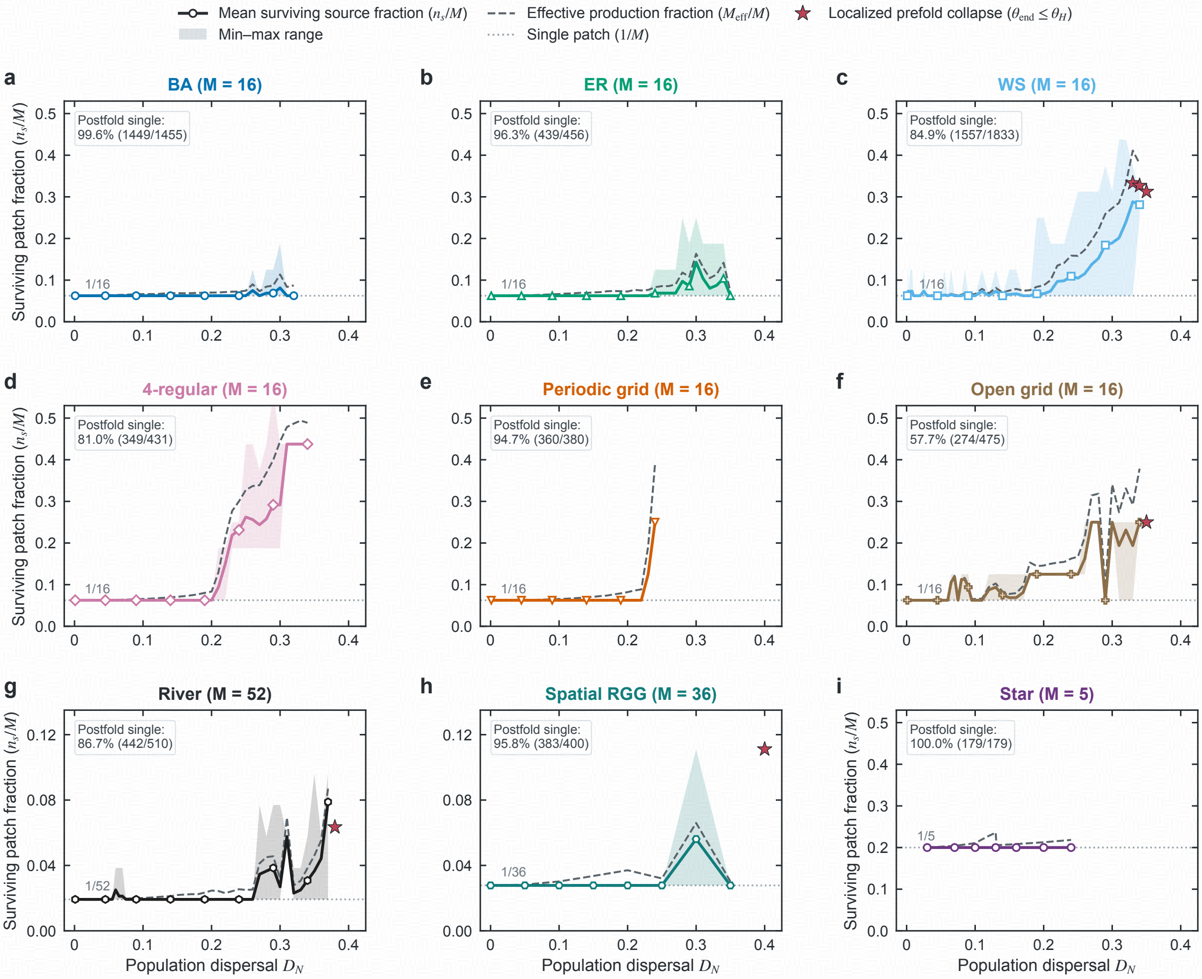

Figure S9: **Surviving patch fraction prior to collapse across nine network classes.** Colored solid curves and open symbols track the ensemble mean net-exporter fraction $n_s/M$ across postfold patterned histories ($\theta_{\mathrm{end}} > \theta_H$), shaded bands span the minimum-to-maximum range, dark grey dashed curves track the mean effective production fraction $M_{\mathrm{eff}}/M$, dotted grey lines mark the single-patch baseline $1/M$, and crimson stars mark localized prefold collapses ($\theta_{\mathrm{end}} \leq \theta_H$, $M_{\mathrm{eff}}/M < 0.6$). **a,** BA ($M = 16$; 99.6% single-patch). **b,** ER ($M = 16$; 96.3%). **c,** WS ($M = 16$; 84.9%). **d,** Random 4-regular ($M = 16$; 81.0%). **e,** Periodic $4 \times 4$ grid ($M = 16$; 94.7%). **f,** Open $4 \times 4$ grid ($M = 16$; 57.7%), stepping cleanly across $1/16 \to 2/16 \to 4/16$ plateaus as dispersal rises. **g,** River ($M = 52$; 86.7%). **h,** Spatial RGG ($M = 36$; 95.8%, peaking at $D_N = 0.30$ due to 17 $K_4$-clique trajectories). **i,** Five-patch star ($M = 5$; 100.0%, 179/179 single-patch).

grids grows with grid area to 6.1 at $D_N = 0$, 4.9 at $D_N = 0.01$ and 3.1 at $D_N = 0.10$ (Figure S10a). Nevertheless, their collapse mortality stays locked to $\theta_{\text{end}}/\widehat{\kappa}_{\max} \approx 1.00$ (Figure S10a, inset), as confirmed directly by a Newton-polished $24 \times 24$ equilibrium with 12 isolated peaks surrounded by non-overlapping resource-depletion halos at $\theta = 1.936 \approx \widehat{\kappa}_{\max}$ (Figure S10b; residual $1.33 \times 10^{-15}$). Second, at strong dispersal ($D_N \gtrsim 0.25$), adjacent high-density patches forming tightly connected clusters share internal links along which net population emigration nearly cancels, allowing a cluster to outlast isolated single-patch folds compressed near $\theta_H$. On the 36-patch geometric network at $D_N = 0.30$, 17/50 histories terminate on the complete four-patch clique $\{1, 13, 16, 18\}$ (six internal links, $\theta_{\text{end}} = 1.040$) alongside 33/50 single-patch endpoints at patch 23 ($\theta_{\text{end}} = 1.062$; Figure S10c), and on strong-dispersal 4-regular networks ($D_N = 0.34$), a seven-patch cluster persists to $\theta_{\text{end}} \simeq 1.010$ even after $\widehat{\kappa}_{\max}$ has crossed below $\theta_H$ (Figure S8d).

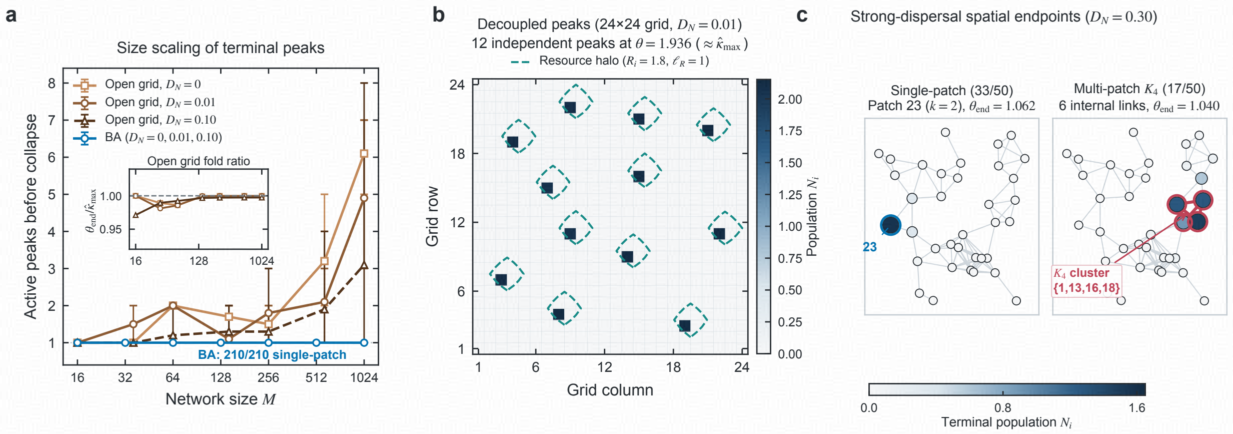

Figure S10: **Physical mechanisms behind multi-patch terminal states.** **a,** Active peaks before collapse versus network size $M = 16$–1,024 across 420 histories (10 replicates per setting): scale-free BA networks remain single-patch in 210/210 runs across $D_N = 0, 0.01, 0.10$, whereas open grids expand to multiple peaks whose persistence limit remains fixed at $\theta_{\text{end}}/\widehat{\kappa}_{\max} \approx 1.00$ (inset). **b,** Mechanism 1 (spatial decoupling beyond resource screening length $\ell_R = 1$): full-system Newton-polished equilibrium on a $24 \times 24$ open grid at $D_N = 0.01$ and $\theta = 1.936$ (maximum residual $1.33 \times 10^{-15}$), displaying 12 independent high-density peaks enclosed by non-overlapping resource-depletion halos ($R_i = 1.8$, dashed teal contours). **c,** Mechanism 2 (strong-dispersal cluster shielding): archived endpoints at $D_N = 0.30$ on the 36-patch geometric graph comparing the single-patch terminal state at patch 23 (33/50 runs, $\theta_{\text{end}} = 1.062$) with the four-patch complete clique $K_4 = \{1, 13, 16, 18\}$ (17/50 runs, six highlighted internal links curbing net emigration, $\theta_{\text{end}} = 1.040$).
